# Evolution of activity-dependent regulatory grammar in human cortical neurons

**DOI:** 10.64898/2026.12.27.776887

**Authors:** Jenelle L. Wallace, Sean Whalen, Kaia Foster, Sara Nolbrant, Jessie W. Brunner, Megan S. Ostrowski, Arnar Breevoort, Amanda Everitt, Dani M. Swope, Nathan K. Schaefer, Lauretta El Hayek, Bryan J. Pavlovic, Katherine S. Pollard, Alex A. Pollen

**Author notes:** These authors contributed equally as first authors: Jenelle L. Wallace and Sean Whalen. These authors contributed equally as second authors: Kaia Foster and Sara Nolbrant. Corresponding authors: Jenelle L. Wallace, Katherine S. Pollard and Alex A. Pollen.

## Abstract

Neuronal activity shapes brain development and synaptic plasticity through activity-dependent gene regulation(Gallegos et al., 2018; Yap & Greenberg, 2018). Human cortical development involves a prolonged period of plasticity(Vanderhaeghen & Polleux, 2023; Wallace & Pollen, 2024), but the extent and regulatory basis of human-specific responses to neuronal activity remain unclear. Here we generate a single-nucleus atlas of activity-dependent chromatin accessibility and gene expression across co-cultured primary human and rhesus macaque cortical cell types and fine-tune a sequence-to-function model that recapitulates measured species differences in activity responses. Within a largely conserved regulatory grammar, cyclic AMP response element (CRE) motifs make greater predicted contributions to responses that are stronger in human. Phylogenetic analysis of predicted responses identifies 890 candidate human-divergent activity-regulated elements (hDAREs) with inducibility gained or lost on the human lineage, including many linked to neurodevelopmental genes. Analysis of human-derived variants in hDAREs implicates changes in activity-responsive motifs and nearby motifs that facilitate or block their effects. While AP-1 motif changes account for the largest share of predicted variant effects, human-gained hDAREs show earlier chromatin opening and are enriched for CRE motif gains associated with this temporal shift. Reporter assays support human-specific inducibility at selected elements, including hDARE_77 linked to FYN, a gene involved in synaptic development and plasticity(Grant et al., 1992). Together, these findings identify principles by which sequence evolution can reshape the magnitude and timing of neuronal activity responses, revealing a previously hidden layer of regulatory evolution relevant to human neuronal plasticity.

## Introduction

Neuronal activity plays a crucial role in brain development, regulating chromatin accessibility, gene expression, neuronal projection development, synaptic connectivity, and plasticity(Gallegos et al., 2018; Yap & Greenberg, 2018). Human brain development is delayed and prolonged compared to other primates(X. Liu et al., 2012; Zhu et al., 2018), resulting in an extended period during which experience and neuronal activity can shape developing circuits (Vanderhaeghen & Polleux, 2023; Wallace & Pollen, 2024). However, the extent and mechanisms by which human neurons respond differently to neuronal activity during development are unknown.

To enable organisms to adapt to their environments, neurons must be capable of dynamic changes in response to experience, translated into patterns of neuronal activity in the brain. Increased neuronal activity activates calcium-sensitive transcription factors (TFs) such as CREB and MEF2, followed by transcription of early response genes (ERGs), many of which encode TFs such as activator protein 1 (AP-1) family member FOS(Greenberg et al., 1986). These factors in turn regulate dynamic changes in chromatin accessibility at tens of thousands of noncoding distal enhancers(Kim et al., 2010; Malik et al., 2014; Su et al., 2017; Tyssowski et al., 2018), adjusting the expression of late response genes (LRGs) involved in cell type-specific neuronal responses(Hrvatin et al., 2018). The magnitude and temporal dynamics of these regulatory responses can influence which gene expression programs are engaged by different patterns of neuronal activity (Tyssowski et al., 2018).

Bulk RNA sequencing studies have revealed hundreds of genes that are differentially expressed in human and mouse neurons in response to neuronal activity(Ataman et al., 2016; Pruunsild et al., 2017; Qiu et al., 2016), and stem cell-based approaches have compared activity responses across cell types in human neurons(Boulting et al., 2021; Carter et al., 2026; Ibarra et al., 2022; Sanchez-Priego et al., 2022). However, the field currently lacks a comprehensive survey of transcriptomic and epigenomic responses to neuronal activity in matched molecularly defined human and nonhuman primate cortical cell types. Characterizing these responses in the trans-regulatory environment of the developing cortex could reveal human-divergent regulatory elements not captured by comparative single cell atlases of baseline gene expression in postmortem primate tissue(Bakken et al., 2021; Caglayan et al., 2023; Ma et al., 2022; Zhang et al., 2026). Changes in cis-regulatory elements are prominent substrates for adaptive evolutionary variation between closely related species(Carroll, 2008; Jones et al., 2012; Reilly et al., 2015) so we hypothesized that stimulus-responsive enhancers(Housman et al., 2025; Matoba et al., 2024) could represent a modular target for the evolution of context-dependent neuronal phenotypes.

Understanding the mechanisms underlying divergent activity responses requires linking evolutionary sequence changes to their regulatory effects in homologous cell types.

Genome-wide catalogs of human-diverged sequences (Capra et al., 2013; Keough et al., 2023; Kronenberg et al., 2018; Mangan et al., 2022; Mclean et al., 2011; Pollard et al., 2006) generally lack information about the cell types and activity states in which these sequences act. Conversely, determining the extent and identity of divergent activity responses experimentally is limited by the feasibility of obtaining developmentally matched primary cortical cells from multiple species and comparing their responses under shared conditions. Sequence-to-function (S2F) models offer a strategy for inferring the evolutionary origins of divergent responses and dissecting their sequence basis(Mangan et al., 2026; Yamada et al., 2026); however, it remains unclear how well existing models capture highly cell type- and context-specific regulatory responses (Nagai et al., 2026). We reasoned that training models on cell type-resolved profiles of stimulated primary cells, together with benchmarking against held-out stimulation experiments, could support prediction of evolved species differences in activity responses.

Here, we assemble a cross-species single nucleus multiome atlas of co-cultured primary human and rhesus macaque cortical cells as they respond to depolarization- and synaptic activity-based stimuli at stages corresponding to mid- to late fetal and early postnatal development. To elucidate activity-dependent regulatory grammar, investigate the mechanisms of species divergence, and isolate evolutionary differences occurring on the human lineage, we trained and interrogated an S2F model that accurately recapitulates experimentally observed species differences in activity response. We identify hundreds of candidate human-divergent activity-regulated elements (hDAREs) linked to genes involved in neuronal development and uncover multiple sequence-level mechanisms by which human-derived substitutions reshaped activity responsiveness, including human-specific gains and losses of activity responsive AP-1 and cyclic AMP response element (CRE) motifs themselves, as well as changes in motifs that facilitate or block their effects.

### Activity responses in developing primary primate cortical neurons

To isolate cell-intrinsic species responses to neuronal stimulation while reducing batch effects and other cell-extrinsic differences not attributable to genome sequence, we dissociated age-matched developing human and rhesus macaque cortical samples and co-cultured them in interspecies pools (Fig. 1a, Extended Data Fig. 1a, Supplementary Table 1). We established conditions optimized to promote rapid progenitor cell cycle exit, minimizing species differences in proliferation rates, and to support extended maturation (Methods). After dissociation, human and rhesus samples were composed of >90% FOXG1+ cortical cells, including MKI67+/SOX9+ radial glial progenitors, NEUROD2+ excitatory neurons (ENs), and DLX2+ inhibitory neurons (INs) (Fig. 1b, Extended Data Fig. 1b-c). During maturation, neurons developed extensive dendritic arbors and spines and astrocytes established elaborated tiled morphology (Fig. 1c, Extended Data Fig. 1d-e). Multielectrode array (MEA) recordings showed an increase in spontaneous activity and the development of network bursting events in human and rhesus cells grown separately and in the interspecies pool, which plateaued after 5.5 weeks of maturation (Extended Data Fig. 1i-l). The frequency of network bursts increased with application of the GABA_A_ receptor antagonist picrotoxinin (PTX) and decreased with AP5/CNQX-mediated blockade of AMPA and NMDA receptors, indicating development of inhibitory and excitatory neurotransmission (Fig. 1e,f).

**Figure 1:**
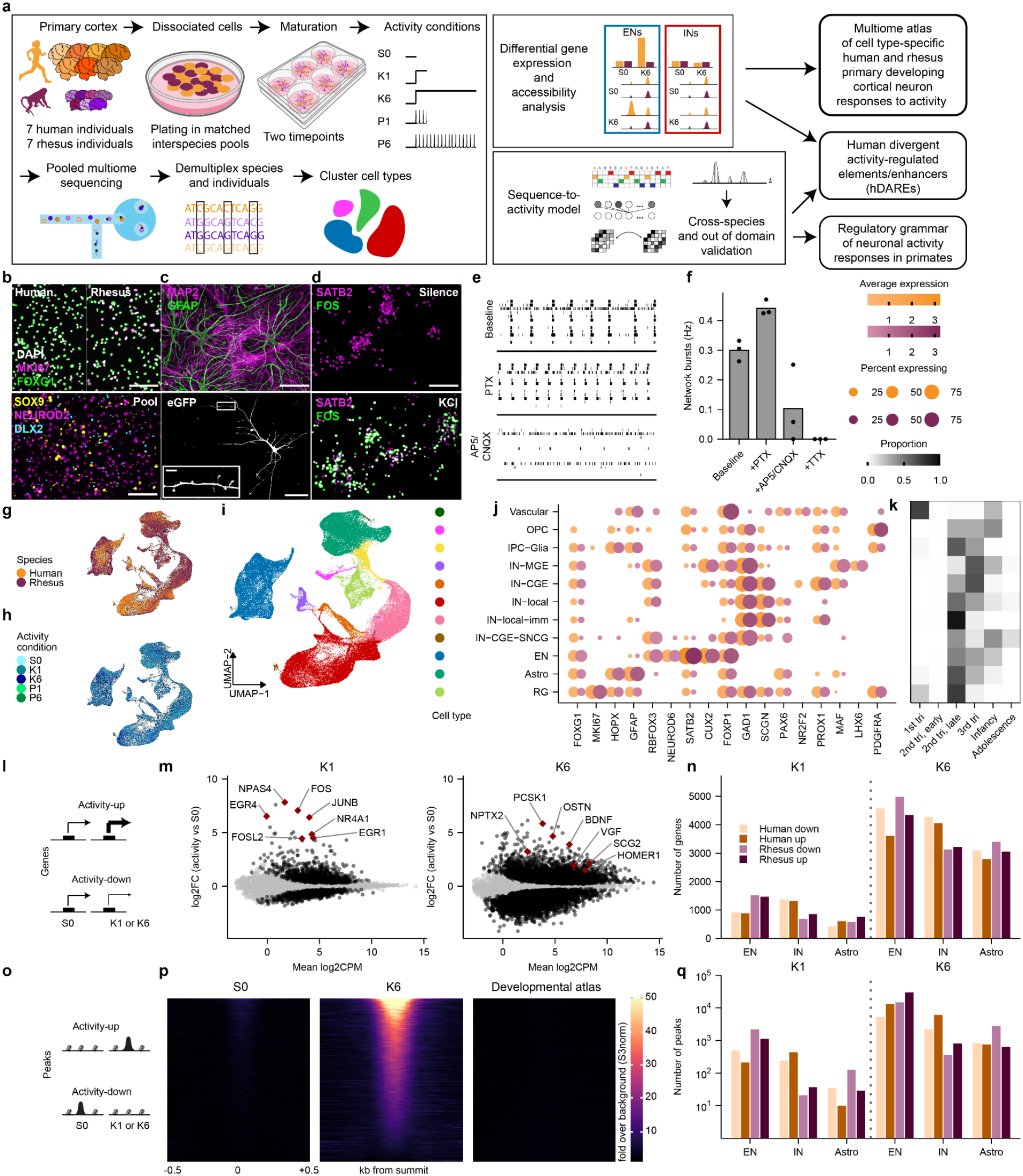
Molecularly defined primary primate cortical cell types in interspecies pools respond to activity stimulation. a) Schematic showing the design of the experiment, analysis strategies and sequence-to-activity model. b) Top, immunohistochemistry of human and rhesus primary cells showing expression of telencephalic marker FOXG1 and cycling cell marker MKI67 with nuclei marked by DAPI. Bottom, pooled culture showing expression of cell type markers SOX9 (radial glia), NEUROD2 (excitatory neurons), and DLX2 (inhibitory neurons) three days after plating. Scale bar, 100 μm c) Top, immunohistochemistry for GFAP (astrocytes) and MAP2 (neurons) in the pooled culture at the first maturation timepoint. Bottom, sparse lipofectamine eGFP labeling of a human neuron at 6 weeks of maturation reveals complex neuronal morphology including dendritic spines (inset). Scale bars, 100 μm (main) and 10 μm (inset). d) Immunohistochemistry of SATB2 (excitatory neurons) and FOS in the pooled culture in the Silence (top) and KCl (bottom) activity conditions. Scale bar, 100 μm e) Raster plot (30 seconds of recording) showing the effects of sequential drug application on firing patterns in human-rhesus pooled culture at the second maturation timepoint. The raster plot for TTX is not shown because no spikes were detected. f) Network burst rate at baseline and across the three drug conditions (n = 3 wells). g-i) UMAPs showing nuclei colored by species of origin, activity condition, and cell type, respectively. j) Dotplot showing expression levels (color) and percent cells expressing (dot size, not shown below 10%) for key marker genes across all cell types for both species. k) Heatmap showing the proportion of human cells of each cell type that map to the age category in the reference atlas(Wang et al., 2025). l) Schematic showing classification of genes as activity-up or activity-down. m) Scatterplots showing mean (average of S0 and KCl log2cpm) pseudobulk normalized expression for all genes (gray) including activity differentially expressed genes (DEGs) (black) versus log2FC for K1 versus S0 (left) or K6 versus S0 (right) conditions in human ENs, highlighting known ERGs and LRGs. n) Barplot showing the number of activity-up and activity-down DEGs (FDR < 0.01, dreamlet linear mixed model) across species, conditions, and cell types. o) Schematic showing classification of peaks as activity-up (open) or activity-down (close). p) Coverage heatmap of chromatin accessibility for activity-up human EN peaks (K6 vs S0 FDR < 0.05, dreamlet linear mixed model) in the bottom quartile of S0 accessibility (n = 8,331 peaks) across activity conditions in our dataset and the developmental reference atlas (late second trimester samples)(Wang et al., 2025). q) Barplot showing the number of activity-up and activity-down peaks (FDR < 0.01, dreamlet linear mixed model) across species, conditions, and cell types.

At early (5.5 weeks) and late (9-13 weeks) maturation timepoints, we stimulated human and rhesus cells in the shared culture environment with either 55 mM KCl or PTX. KCl-induced depolarization drives calcium influx through voltage-gated calcium channels, an established paradigm that induces robust activity-dependent gene transcription that recapitulates key components of *in vivo* stimulus responses(Ataman et al., 2016; Kim et al., 2010; Malik et al., 2014; Tyssowski et al., 2018); PTX increases endogenous excitatory network activity through disinhibition(Horvath et al., 2021; Pruunsild et al., 2017; Tyssowski et al., 2018). We compared two different timepoints (1 hour and 6 hours to capture early and late responses, respectively) of activity stimulation for each condition (K1 = KCl 1 hour, K6 = KCl 6 hours, P1 = PTX 1 hour, P6 = PTX 6 hours) and a silenced condition (S0) where spontaneous activity was blocked. We observed a robust increase in expression of the canonical early response gene FOS via immunostaining after stimulation (Fig. 1d, Extended Data Fig. 1f-h).

To analyze cell type-resolved responses to activity, we performed multiome single nucleus (sn)RNA and ATAC sequencing of pooled human and rhesus cells for each experimental replicate and demultiplexed reads across individuals of both species(N. K. Schaefer et al., 2026)(Y. Huang et al., 2019)(Supplementary Table 1). We integrated snRNA-seq data (197,204 nuclei across both species and all activity conditions after quality control), allowing us to identify homologous cell clusters across species and activity conditions (Fig. 1g-i). We assigned cell types based on conserved marker gene expression across species (Fig. 1j, Extended Data Fig. 2a-h). Reference mapping showed that our primary cultures recapitulated *in vivo* cortical cell types(Wang et al., 2025) more closely than alternative models such as cortical organoids or NGN2-induced neurons (Extended Data Fig. 3). This fidelity held for both the overall transcriptome and the trans-regulatory environment, including expression of important cortical lineage TFs, which is critical for interpreting physiologically relevant regulatory grammar.

The three most abundant cell types were inhibitory neurons, which mapped to a population born from cortical progenitors that co-express markers of lateral ganglionic eminence and caudal ganglionic eminence (IN-local, hereafter called IN)(Ding et al., 2026; Keefe et al., 2025), postmitotic astrocytes (Astro), and excitatory neurons (EN), which mapped to intratelencephalic subtypes (Extended Data Fig. 3). All 14 individuals from both species contributed nuclei to the three main cell types (Extended Data Fig. 2i). Smaller numbers of radial glia (RG), MGE-/CGE-derived inhibitory neurons (IN-MGE, IN-CGE, and IN-CGE-SNCG), and other nonneuronal cell types were also recovered (Fig. 1j).

To identify activity-dependent gene expression and chromatin accessibility, we performed differential expression and accessibility analysis using linear mixed models(Hoffman et al., 2026) to compare activity conditions to the silenced condition within and across cell types (Methods), while controlling for individual, sex, and experimental batch (Extended Data Fig. 4a, Extended Data Fig. 5b)(Supplementary Table 2 and Supplementary Table 3). To account for differences in maturation rates between human and rhesus, we calculated pseudotime trajectories(Trapnell et al., 2014) jointly for both species across maturation timepoints for the EN, IN-local, and RG/Astro lineages (Extended Data Fig. 2j) and included pseudotime as a continuous cell-level covariate in our models. Cells from both species exhibited molecular hallmarks of maturation along pseudotime trajectories, including upregulation of synaptic genes in ENs and INs and genes involved in glutamate transport in astrocytes (Extended Data Fig. 2l-t). Human ENs mapped to timepoints corresponding to late second trimester through infancy in the reference atlas (Fig. 1k), corresponding to an important stage when both spontaneous and later sensory-evoked neuronal activity have important developmental roles(Molnár et al., 2020).

Importantly, the mixed species culture system ensures that cells from both species are embedded in the same circuit environment and exposed to the same activity perturbations. ERG TFs, including FOS, JUNB, EGR4, and NPAS4, were induced robustly and similarly across species in the K1 condition (Fig. 1l,m, Extended Data Fig. 2u, Extended Data Fig. 4b,c), supporting cell type and stage-matching across species and consistent with previous reports highlighting conservation of early response programs(Ataman et al., 2016). Increased numbers of genes were differentially expressed in the K6 condition, with the largest number in ENs. Previously reported LRGs such as BDNF, OSTN, NPTX2, VGF, HOMER1, SCG2, and PCSK1 were upregulated in ENs of both species (Fig. 1m,n, Extended Data Fig. 4c). Upregulated LRGs were enriched for genes involved in synapses, axo-dendritic transport, and regulation of mRNA processing (Extended Data Fig. 4d), consistent with previous literature in both mouse and human neurons(Ataman et al., 2016; Hrvatin et al., 2018; Tyssowski et al., 2018). Downregulated LRGs were involved in cilia-related processes (Extended Data Fig. 4d), consistent with the recently reported role of primary neuronal cilia in homeostatic plasticity in developing human neurons(Dyke et al., 2025; Lai et al., 2025).

Neuronal gene expression responses to PTX stimulation were correlated with responses to KCl depolarization (Pearson = 0.55-0.60 in ENs and 0.52-0.57 in INs), with similar induction of canonical ERGs at 1 hour and previously reported LRGs at 6 hours (Extended Data Fig. 5a).

Similarly, induction of ERG TFs was highly correlated across cell types; however LRGs were more cell type specific, consistent with mouse *in vivo* data(Hrvatin et al., 2018) (Extended Data Fig. 5c-g). Cell type-specific late responses to activity included known EN-biased induction of OSTN, BDNF, and NPTX2(Ataman et al., 2016; Spiegel et al., 2014), IN-biased induction of IGF1(Mardinly et al., 2016), and IN-MGE-biased induction of KCNA1(Spiegel et al., 2014)(Extended Data Fig. 5h,j-n). Together, these findings support a shared early-response program across stimulation paradigms and cell types, with later responses exhibiting greater cell type specificity.

Whereas early gene expression responses were largely shared across cell types and separated later, activity-induced accessibility changes were largely cell type-specific as early as one hour after stimulation (Extended Data Fig. 5e,h-i). Chromatin reorganization after activity stimulation was most dramatic in excitatory neurons at K6, with more regions increasing rather than decreasing chromatin accessibility (Fig. 1o-q, Extended Data Fig. 4e). Underscoring the high degree of cell type- and context-specificity of these neuronal activity-dependent peaks, many are completely absent from developmental or adult brain chromatin accessibility atlases (Fig. 1p, Extended Data Fig. 6a-d), with 37% of human activity-up peaks not annotated in ENCODE brain data sets (22% not annotated in any tissues), a 2.1-fold excess compared to other accessible EN peaks (Fisher exact test p<2.2e-16, Extended Data Fig. 6e). Therefore, our experiment captured activity-responsive candidate cis-regulatory elements that were previously invisible due to their context specificity.

### A sequence model of the primate neuronal activity response

To learn the regulatory grammar of activity responses at single nucleotide resolution, we trained an S2F model on our multiomic atlas. For the model architecture, we extended Borzoi (Hingerl et al., 2025; Linder et al., 2023), a model that 1) predicts multiple assays across cell types and activity conditions from sequence, ideal for paired RNA and ATAC, and 2) utilizes the breadth of existing public datasets while allowing for computationally efficient, context-specific fine-tuning. We modified Borzoi’s output heads to predict genome-wide profiles for 36 datasets from our atlas spanning assays (RNA, ATAC), cell types (EN, IN, Astro), activity conditions (S0, K1, K6), and maturation pseudotime. We reasoned that the grammar of inducibility would need to be learned rather than simply transferred from the pretrained model, because Borzoi was trained without stimulated datasets, and many activity-responsive regions in our cultures were not represented as accessible in reference brain datasets (Fig. 1p). We therefore fine-tuned the model on our human data with the trunk unfrozen, generating a model we call Borzoi-Activity Response (Borzoi-AR). Held-out human data (Methods) were used for evaluating hyperparameters and generalization to unseen loci. Rhesus data were used to validate Borzoi-AR’s capacity for cross-species predictions.

To test whether fine-tuning improved performance, we scored Borzoi-AR against the best-matching brain dataset of stock Borzoi. Fine-tuning improved all 36 datasets, with a median Pearson correlation gain of 0.078 for accessibility and 0.175 for expression across all held-out regions, 0.186 at peaks that open on stimulation, and 0.172 at non-induced peaks matched to them on silenced accessibility (Fig. 2a). Performance improved most on the excitatory neuron tracks, which have the largest changes in activity-induced chromatin accessibility (Fig. 1q); at peaks that open on stimulation (K6 versus S0), correlation rose from 0.29 to 0.65.

**Figure 2:**
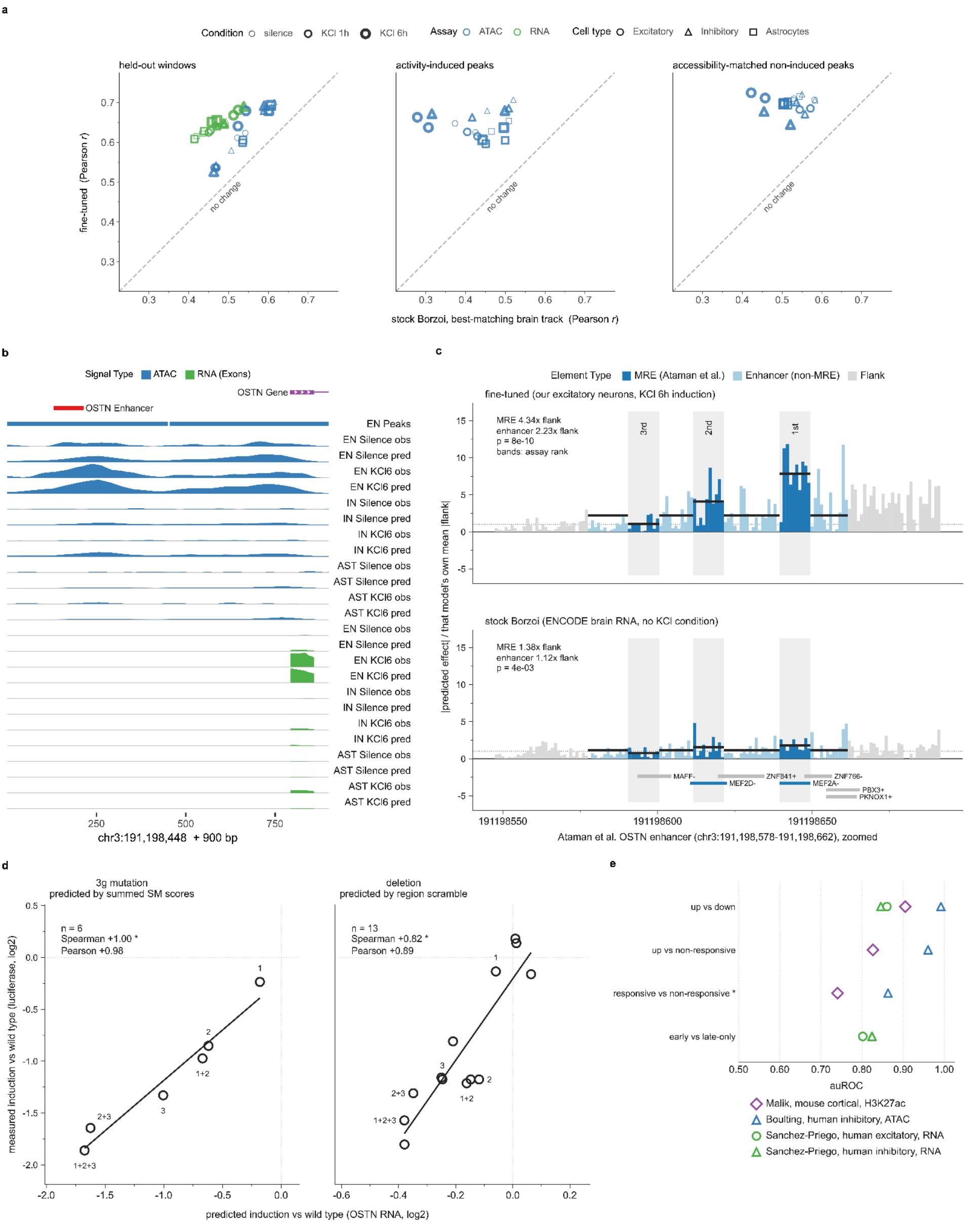
Accurate prediction of activity responses from sequence alone. a) Fine-tuning improves prediction for every cell type and assay over stock Borzoi’s best-matching brain dataset. Top: Pearson correlation of log1p observed and predicted coverage over 1,741 held-out windows (median gain ATAC +0.08, RNA +0.17). Middle and bottom: the same correlation over per-peak ATAC means, across activity-induced peaks (483 to 3,175 per cell type; +0.19) and across accessibility-matched non-induced peaks (+0.17). b) Observed and predicted (obs and pred) ATAC and RNA (blue and green) at the canonical OSTN enhancer (Ataman et al., hg38 chr3:191,198,448-191,199,348) for excitatory neurons (EN), inhibitory neurons (IN), and astrocytes (AST). c) Saturation mutagenesis identifies important bases at the OSTN enhancer, scored as predicted OSTN RNA induction (K6 minus S0). The fine-tuned model (top) shows increased attention to MEF2-response elements (MREs, dark), and ranks them in the same order as deletion experiments the model was never trained on (Ataman et al.). d) Measured (luciferase, experimental data from ref. (Ataman et al., 2016)) versus predicted (OSTN RNA) induction for mutant OSTN enhancer constructs (Pearson 0.98, mutations; 0.89, deletions). Points are labeled by one or more edited MREs. e) Area under the receiver operator characteristic curve (auROC) for fine-tuned model predictions on published datasets not used for model training in different species, cell types, and assays: 1) H3K27ac in depolarized mouse cortical neurons at 2h(Malik et al., 2014), 2) ATAC-seq in depolarized human iPSC inhibitory neurons at 2h(Boulting et al., 2021), and 3) RNA-seq in depolarized human PSC glutamatergic and GABAergic neurons at 4h(Sanchez-Priego et al., 2022). Model predictions used matching cell-type heads. The x axis starts at 0.5, the expected auROC for random ranking.

This improvement was apparent at the level of individual regulatory elements. Borzoi-AR reproduces anthropoid primate-specific activity induction at the previously characterized OSTN locus(Ataman et al., 2016), including cell type-specific increased chromatin accessibility and gene expression in ENs with KCl depolarization (Fig. 2b). These activity responses were previously shown to depend on three MEF2 response elements (MREs) in the proximal enhancer(Ataman et al., 2016). We scored all 1,536 single-nucleotide substitutions across the enhancer using predicted OSTN transcript levels after activity stimulation (Fig. 2c). Borzoi-AR pays close attention to the MREs, at 4.34-fold the flanking positions, ranking them in the same order as the experiment, whereas stock Borzoi ranks MREs almost evenly at 1.38-fold. Predicted RNA induction from Borzoi-AR, which was never trained on reporter experiments, is highly correlated with Ataman et al.’s measurements from luciferase constructs carrying MRE mutations and deletions (Pearson 0.98 and 0.89; Fig. 2d).

To validate more broadly, we compared predicted inducibility to public data from studies spanning different cell types, assays (RNA, ATAC, H3K27ac), culture conditions, and organisms. While Borzoi-AR achieved the highest performance, as measured by area under the curve (auROC) on our own validation set as expected, it also demonstrated high accuracy in distinguishing up- versus downregulated ATAC peaks (auROC = 0.992), activity-up versus non-activity regulated ATAC peaks (0.961), and activity-regulated vs non-activity responsive ATAC peaks (0.863) in human iPSC-derived GABAergic neurons(Boulting et al., 2021). On mouse cortical neuron H3K27ac(Malik et al., 2014), the model achieved an auROC of 0.905 at separating activity-up and activity-down peaks. For RNA, Borzoi-AR could accurately separate genes that increase expression under stimulation versus those that decrease(Sanchez-Priego et al., 2022) at 4h (auROC 0.861 in excitatory and 0.846 in inhibitory neurons), close to the 0.896 and 0.865 our own measured induction reaches on the same calls. Finally, Borzoi-AR separated ERGs from LRGs in human iPSC-derived neurons(Sanchez-Priego et al., 2022)(auROC 0.802 in excitatory and 0.824 in inhibitory neurons), despite differences in stimulation timepoints between datasets (45 min and 4h, compared with 1h and 6h in our data)(Fig. 2e). These results establish that Borzoi-AR’s predictions of activity responses generalize robustly to new experiments, species, and cellular contexts.

### Grammar of the shared activity response in human and rhesus

To investigate the regulatory grammar of motifs driving shared activity-dependent responses (quantified as predicted K6-S0), we employed several in silico perturbation approaches (Fig. 3a), following BPNet (Avsec et al., 2021). In the first approach, each motif inside a peak sequence is repeatedly shuffled, and the mean drop in predicted activity response is an estimate of its necessity. In the second, the canonical motif for a TF is inserted in the center of a shuffled (synthetic) sequence; a positive mean change in response indicates sufficiency of the motif.

**Figure 3:**
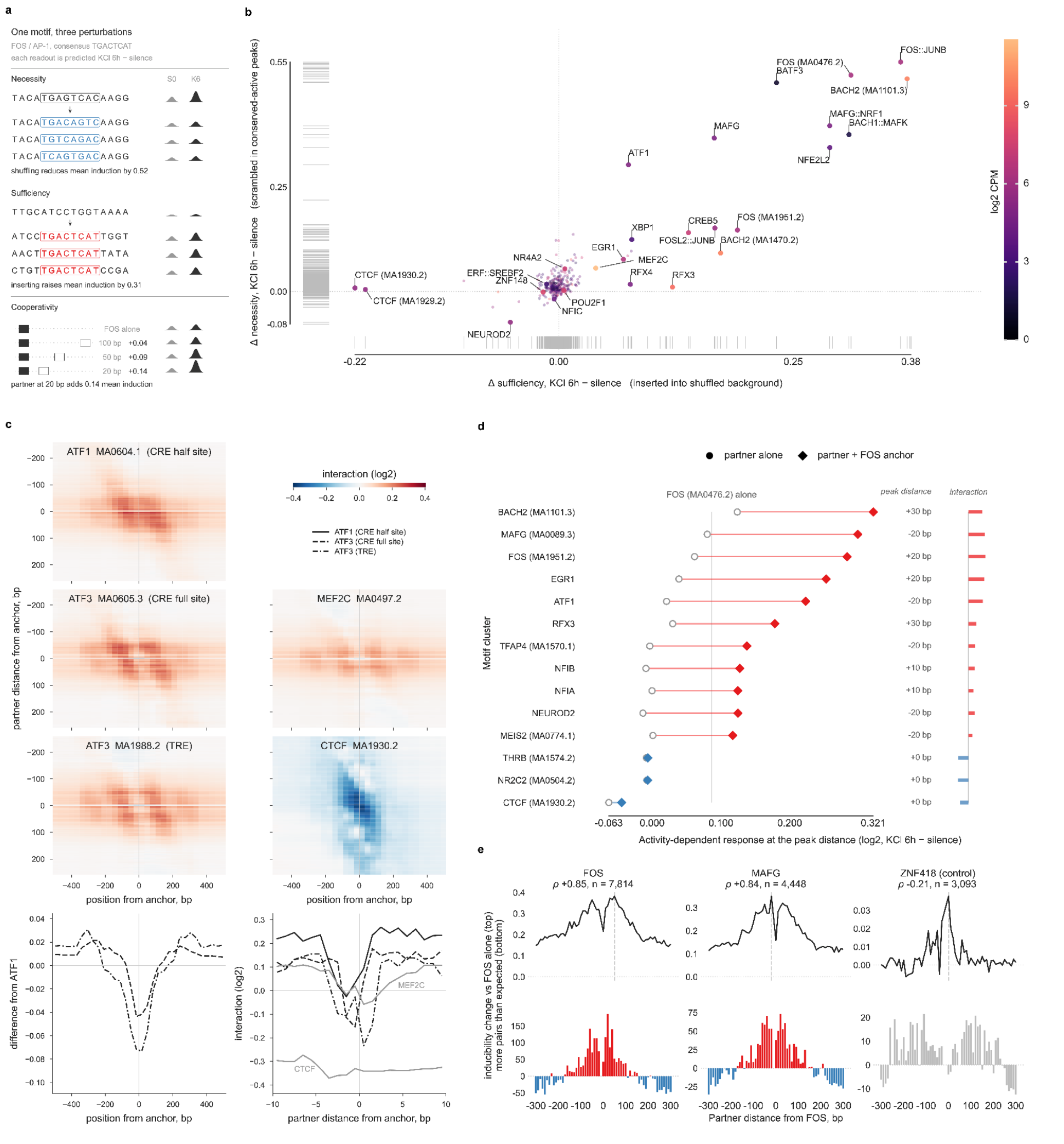
Sequence features shaping activity-dependent regulatory grammar. a) Schematic of three in silico perturbation methods, using FOS as an example. These computational experiments shuffle motif instances in experimental ATAC peaks (necessity), insert the motif consensus sequence in shuffled backgrounds (sufficiency), or embed the consensus sequence of FOS and a candidate partner motif at various distances into shuffled backgrounds (cooperativity). Each reports the mean predicted (K6 - S0) change. b) Necessity versus sufficiency per motif cluster (Methods), with points colored by maximum TF expression (log2CPM) across activity conditions. c) Interaction of a FOS anchor with five partners. Vertical axis: distance of the motif partner (named in title) relative to the anchor (FOS, distance 0); Horizontal axis: location of the change in accessibility relative to FOS anchor (position 0); Heatmap: change in predicted activity response (K6 - S0) upon inserting the partner motif (red=the pair exceeds the sum of each motif alone, blue=does not). The bottom left profile summarizes average interaction per position for CRE and TRE versions of ATF3 against a CRE half-site baseline; bottom right shows interaction by partner distance within 10bp of the anchor (averaged over +/- 64bp). d) The three most synergistic and three most antagonistic motif clusters (labeled by highest expressed TF), one per family, plus eight clusters carried over from Figure 4. Circle: the named partner alone; Diamond: partner plus FOS; Vertical line: FOS alone. Each row is the offset of maximum deviation from FOS alone. e) The same distances measured in conserved activity-up peaks: predicted response by offset (top) against observed minus expected pairs (bottom) for the two best-agreeing partners and a negative control.

Necessity and sufficiency identify similar motifs regulating activity-dependent induction (Fig. 3b; Methods). Motifs recognized by the basic leucine zipper (bZIP) family of TFs dominate, including TRE (AP-1) motifs predominantly bound by FOS/JUN heterodimers and cAMP response element (CRE) motifs bound by CREB/ATF family members(Sheng & Greenberg, 1990). For example, shuffling a representative AP-1 motif (FOS: JASPAR MA0476.2) in conserved activity-up peaks drops predicted induction (log2FC, K6 vs S0) by 0.52 across 9,829 peaks, and inserting its consensus motif into otherwise inert sequences increases it by 0.31.

To understand the model’s representation of distance-dependent motif interactions, we extended the sufficiency approach to two motifs: an anchor at the center and a partner at varying offsets. The difference between the response to the pair versus the sum of responses to each motif alone measures cooperativity at each distance: positive for synergy and negative for antagonism. We tested the motif of each expressed TF as a partner to an AP-1 anchor (Methods). Interactions are typically short range (Fig. 3c) and the strongest synergies are between AP-1 sites (Fig. 3d). Of 335 clustered motifs (Methods), 16 synergize and 16 antagonize at q < 0.05. The synergists are almost entirely bZIP motifs, including both TRE and CRE motifs, and other activity TF motifs EGR1 and MEF2C. Antagonists include CTCF and several nuclear receptor motifs (Supplementary Table 4).

The bZIP motifs were not equivalent in their distance-dependent interactions with AP-1. While representative CRE and TRE motifs synergized over similar distances, they differed in their predicted interactions with AP-1 at the closest spacings (Fig. 3c). For example, a half-site CRE (TGACGT) lost its synergy, while a full CRE (TGACGTCA) and a second TRE (TGACTCA) became antagonistic, with distinct spacing. These differences reveal sequence-dependent variation within the shared bZIP interaction grammar, and may reflect the flexibility of half-site recognition by different bZIP dimers(Rodríguez-Martínez et al., 2017).

We next asked whether the spacing preferences predicted in synthetic sequences were reflected in motif organization within experimentally defined conserved activity-up peaks. For each anchor-partner motif pair, we compared the predicted interaction at multiple offsets with the excess prevalence of anchor-motif pairs at the same offsets in conserved activity-up peaks, providing a model-independent test of the predicted spacing preferences. Real and synthetic spacings agree for the bZIP family (Spearman correlations 0.84 to 0.86 within 200bp), while a control TF had no measurable cooperativity with AP-1 (ZNF418 correlation -0.21)(Fig. 3e), supporting the biological relevance of the predicted spacing preferences. These findings show that Borzoi-AR has learned that the most strongly responsive elements tend to have multiple bZIP sites separated by a few tens of bases and that other motifs can enhance or suppress bZIP-driven activity responses.

### A shift in bZIP motif preference distinguishes human-biased activity responses

A subset of peaks show significant species-specific inducibility (Fig. 4a), driven either by sequence changes within the peak or by differences in the flanking sequence or the cellular environment. To test whether sequence divergence within a peak accounts for this divergence, we swapped whole peaks or motifs within them for their rhesus orthologs, creating chimeric sequences (Fig. 4b). Only the swapped region differs, so the flanking sequence is identical between alleles, including its GC content, repeat elements, and accessibility. Both alleles are scored by the same model, so the *in silico trans* environment is also held constant. First, we scored 2,304 divergent peaks on both the human and the macaque alleles, observing strong agreement between predicted and measured inducibility divergence (Spearman rho 0.80; Fig. 4c). We then embedded the difference between the alleles’ internal model representations in two dimensions and found that the model separates species-divergent peak sets using only their sequence content (Fig. 4d). These findings demonstrate that sequence changes inside peaks largely account for their divergent responses.

**Figure 4:**
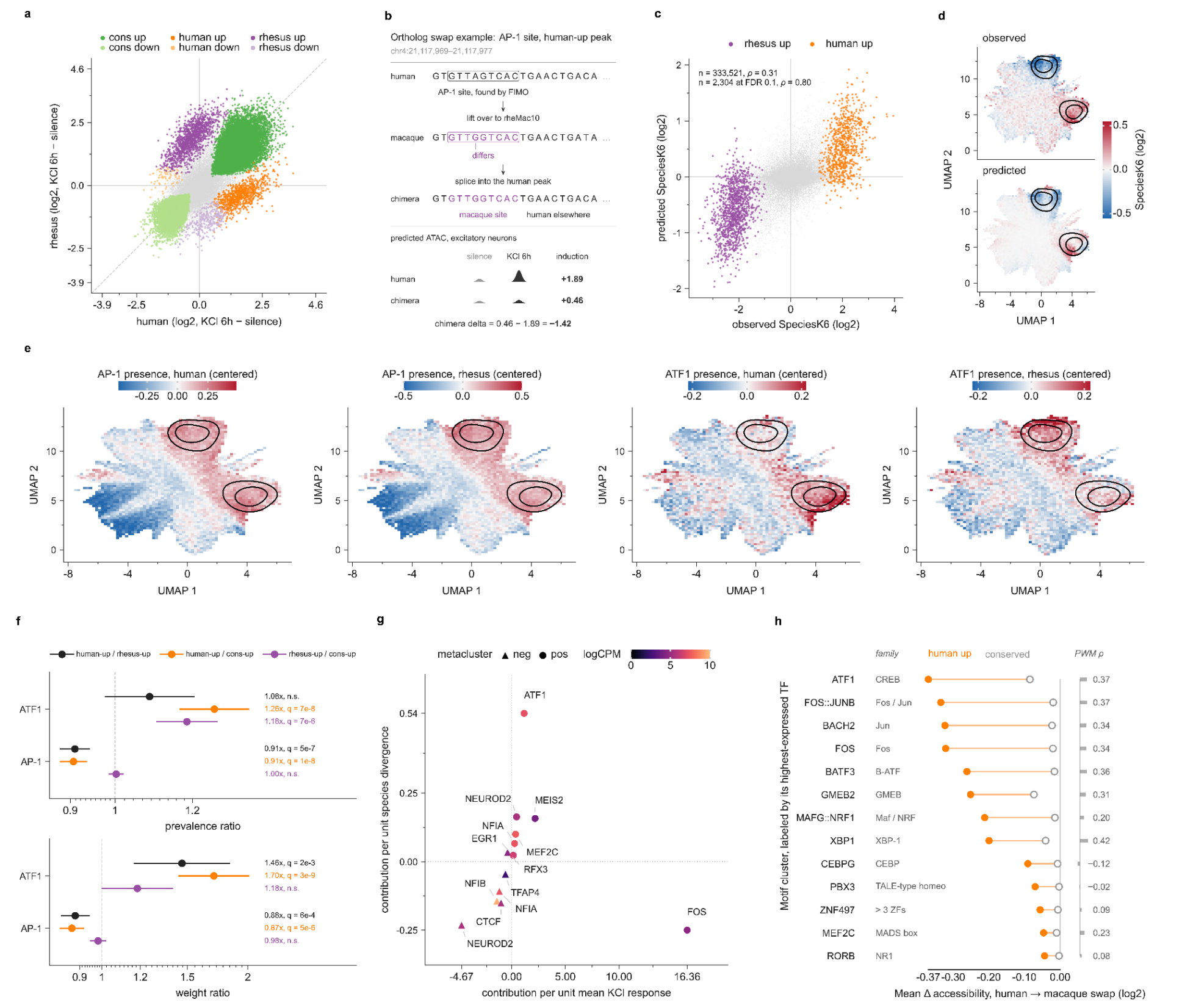
Motifs driving divergent activity responses between human and rhesus. a) Measured human versus rhesus activity response (log2 KCl 6h - silence) across all ATAC peaks (n=353,220, FDR 0.1), colored by class: conserved up and down (dark and light green), human up and down (dark and light orange), rhesus up and down (dark and light purple), or unassigned (grey). b) Schematic of chimeric sequence construction using an AP-1 motif as an example, though the same operation can be applied to whole peaks. A human peak sequence is modified to replace only the motif instance with the orthologous rhesus sequence, here a single base difference at a FIMO-called AP-1 site. The original and altered ("chimera") sequences are each scored at K6 and S0; the value shown is the difference between the two chimera-to-human log ratios. A negative value means the rhesus sequence reduces the predicted response. c) Measured versus predicted species difference in the KCl 6h response, one point per peak (log2); Spearman rho=0.31 over all peaks and 0.80 over 2,304 divergent peaks at FDR 0.1. Colors indicate human-up (n=769) and rhesus-up (n=1,169) peaks. d) The change in the model’s internal representation when the rhesus ortholog replaces each of the 333,521 human peaks that lift over to rheMac10, within an otherwise unchanged 524kb input window. These changes are embedded by UMAP and grouped into 2,843 bins of >=20 peaks. Bins are colored by median log2 species difference in inducibility: red, higher in human; blue, higher in rhesus. Black rings are kernel-density contours enclosing the densest 25% and 50% of rhesus-up (upper right) and human-up (lower right) peak sets. e) Atf1’s contribution to inducibility, not its presence, separates the human-up population. UMAPs show the trunk-embedding delta (hg38 minus rheMac10 chimera, peak region only) for all 333,521 excitatory-neuron peaks with a rheMac10 ortholog. Peaks are colored by AP-1 and Atf1 presence on each allele. Contours enclose the densest 25% and 50% of the human-up and rhesus-up peaks; color is centered on each map’s genome-wide median. f) ATF1 carries 1.47x the Fi-NeMo weight at human-up versus rhesus-up peaks and 0.88x for AP-1 (q = 1e-3, 6e-4), a shift in weight rather than prevalence. Rhesus-up peaks are indistinguishable from conserved activity-up peaks for both motifs, leaving human-up as the outlier (ATF1 1.71x, AP-1 0.87x; q = 2e-9, 6e-6). Human-up peaks (n = 769) use hg38 sequence, rhesus-up (n = 1,169) the rheMac10 chimera, and conserved activity-up (n = 17,078) whichever allele its compared set uses; every peak has a rheMac10 ortholog. Weight is averaged over peaks where Fi-NeMo calls a motif instance and prevalence is the fraction containing one. Error bars are 95% confidence intervals. Significance is a Wald test on the log ratio, Benjamini-Hochberg corrected within each panel. g) Change in each motif’s contribution per unit of the mean activity response or of species divergence. AP-1 contributes the most to the mean response and the least to divergence, while Atf1 shows the opposite pattern. Shapes mark whether a motif raises or lowers the predicted response. NFIA and Neurod2 do both, depending on sequence. Colors indicate expression of the labeled TF. h) Swapping human motifs with their rhesus ortholog reduces predicted induction in human-up peaks (filled) more than conserved activity peaks (open). Each row is one motif cluster; each circle is the mean over its swapped instances. Rows are 13 of 26 clusters clearing q<0.01 and |effect|>0.03, at most one per TF family. PWM rho correlates a swap’s effect with a position weight matrix match score; a positive value means the same drop is obtained from the sequence without the model.

To explore if these sequence differences alter cis-regulatory grammar, we used the model’s attributions to discover de novo motifs with TF-MoDISco(Shrikumar et al., 2018) and called their instances with Fi-NeMo (Methods). We used contrastive attributions (K6 -S0) to identify motifs that predict activity responses and summed the weights of a motif’s instances per peak to quantify its contribution to inducibility. Two high-scoring de novo motifs match bZIP elements with roles in divergent activity responses: TRE (the TGACTCA element bound by FOS/JUN dimers) and a CRE half-site (TGACGT, recognized by CREB/ATF family TFs of which an ATF1 motif is the best match). These motifs also demonstrated different distance-dependent patterns of synergy with TRE (Fig. 3c).

Divergent responses could result from differences in the presence of these sites, or in how existing sites are used. ATF1 is called at similar rates in human-up and rhesus-up peaks (1.08x, n.s.), so its presence does not distinguish the divergent peaks (Fig. 4e, Extended Data Fig. 7). However, ATF1 carries significantly more Fi-NeMo predictive weight at human-up versus rhesus-up peaks (Fig. 4f) (1.47x, q = 1e-3). AP-1 has the highest contribution per unit of mean response and the lowest per unit of divergence, whereas the ATF1-type element contributes the most toward divergence (Fig. 4g). To test motifs for causal effects on predicted activity responses, we replaced individual motif instances in human-up peaks with their rhesus orthologs and compared the predicted loss of induction with the same replacement in conserved-active peaks (Fig. 4h). Twenty-six of 308 clustered motifs lose induction (q < 0.01, |effect| > 0.03), with the largest drops observed at bZIP clusters including ATF1 and AP-1. Predicted effect sizes correlate with changes in position weight matrix matches (Spearman rho 0.37 for both AP-1 and ATF1-type clusters), so an ortholog that weakens the motif match loses more induction. Thus, multiple model-based analyses with de novo motifs reinforce and refine what we observed using known PWMs.

Collectively, Borzoi-AR reproduces and extends measured activity induction from prior literature to new species, assays, and cell types, and recovers the bZIP grammar of the shared response. These analyses locate the species difference inside that grammar, where substitutions at individual bZIP sites re-tune predicted induction, frequently via CRE half sites (ATF1) that contribute more in humans.

### Combining measured and predicted species differences across the primate phylogeny defines human-divergent activity-regulated elements (hDAREs)

To identify changes in activity-dependent chromatin accessibility that occurred on the human lineage, we next applied Borzoi-AR to make predictions for all experimentally divergent EN peaks (K6 vs S0) across the primate phylogeny using the most recent T2T primate alignment(Hebbar et al., 2026) and including the inferred human-chimpanzee ancestor (HCA) sequence. Comparing predictions for the human and HCA sequences isolates changes that evolved on the human lineage, capturing their combined effect within 524-kb sequence windows centered on each peak (Fig. 5), in addition to testing individual human-specific fixed variants (Fig. 6).

**Figure 5:**
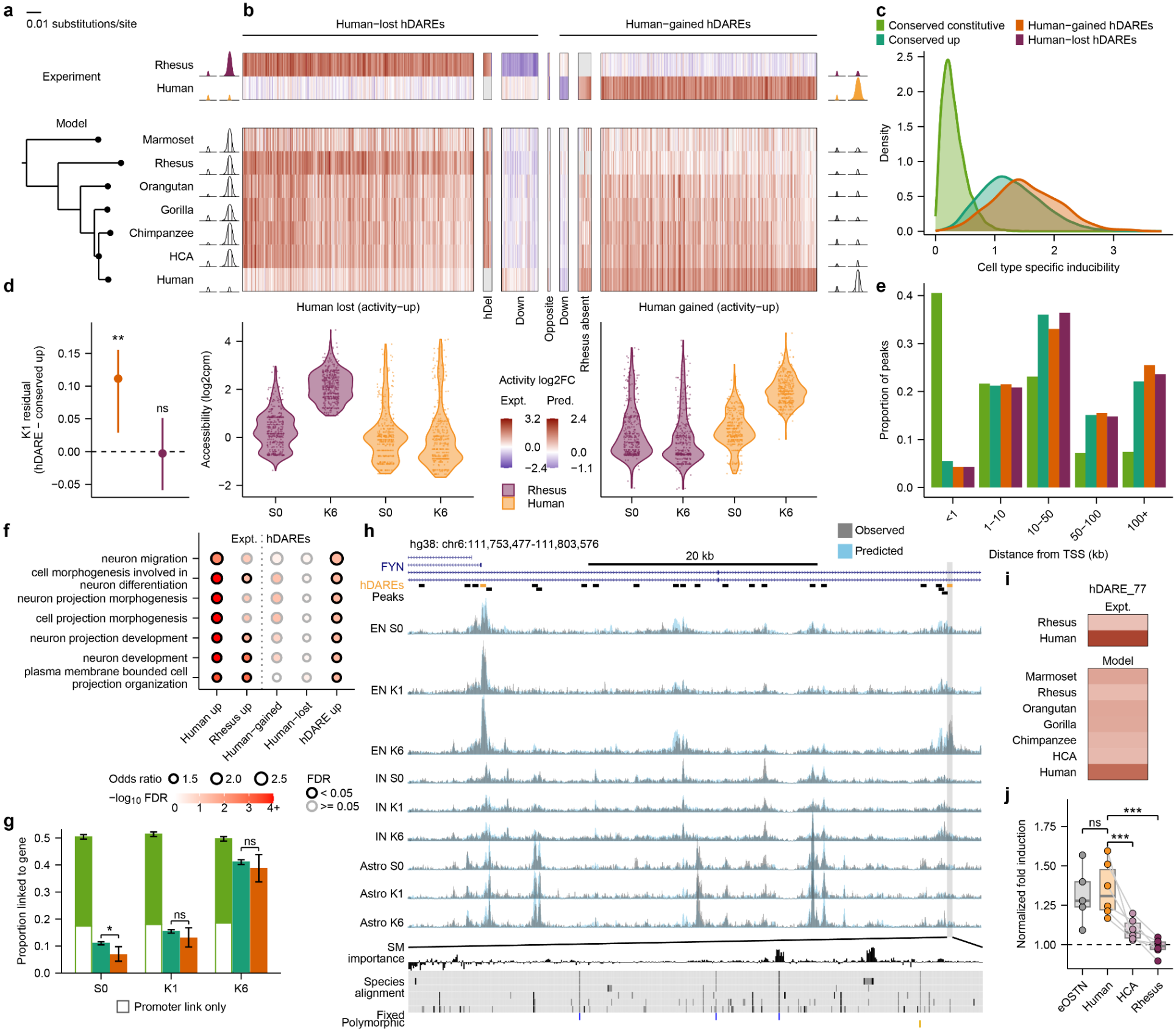
Identification, characterization, and validation of human-divergent activity-regulated elements. a) Primate phylogeny showing species for which predictions were made to identify hDAREs. Drawings to the left and the right of the heatmap schematize human-lost (loss of ancestrally activity-up element) and human-gained (gain of activity-up element) categories. Number of hDAREs: 398 human-lost (activity-up), 15 hDel, 63 human-lost (activity-down), 4 opposite, 15 human-gained (activity-down), 23 rhesus-absent, 372 human-gained (activity-up). b) Top, heatmap showing identification of hDAREs divided into categories, each ordered by human lineage z-score within each category with the heatmap indicating experimental or predicted activity logFC in each species (K6-S0). Bottom, violin plot showing median accessibility (log2cpm) across pseudobulk samples for each activity condition and species among the activity-up human-lost and human-gained hDAREs. c) Distributions of cell type specificity scores (mean absolute difference in K6 response between ENs and IN-local and between ENs and Astro) for each peak set. Wilcoxon rank-sum tests: human-gained hDAREs versus conserved activity-up, adj. p = 4.7 × 10⁻¹⁸; all other pairs, adj. p < 2.2 × 10⁻¹⁶. d) K1 residuals (deviation from expected response at K1 based on K6 response based on fit in Extended Data Fig. 9e) for human-gained hDAREs compared to conserved activity-up peaks in human and human-lost hDAREs compared to conserved activity-up peaks in rhesus. Points, difference in medians; error bars, bootstrap 95% CIs. Wilcoxon rank-sum tests: human-gained, adj. p = 0.0041; human-lost, adj. p = 0.77. e) Histogram showing binned distance from the nearest TSS across peak sets: conserved constitutive (accessibility matched), conserved activity-up, human-gained, and human-lost hDAREs. Wilcoxon rank-sum tests on distance: each set versus conserved constitutive, adj. p < 2.2 × 10⁻¹⁶; human-gained and human-lost versus conserved activity-up, adj. p = 0.27 and 0.29; human-gained versus human-lost, adj. p = 0.86. f) Gene set enrichment analysis (one-sided Fisher’s exact tests) for indicated peak sets (left, all experimentally divergent peaks, right hDAREs) versus conserved activity-up background; all terms with FDR <= 0.05 (thick outline) in the human-gained and human-lost hDARE combined set (hDARE up) are shown, sized by Fisher odds ratio and colored by FDR. n = 1,920 (human up), 3,047 (rhesus up), 572 (human-gained), 615 (human-lost) and 1,107 (hDARE up) foreground genes. g) Proportion of peaks in each set linked to at least one gene in each activity condition with scE2G (solid = distal enhancer link, outlined = promoter link only). Error bars, 95% binomial CIs. Fisher’s exact tests on distal links, human-gained hDAREs versus conserved activity-up peaks: adj. p = 0.038 (S0), 0.40 (K1) and 0.42 (K6). h) Top, Genome browser plot for intronic FYN locus in hg38 including hDARE_77 and hDARE_362 showing observed and predicted values, each scaled to the maximum in the window. Bottom, hDARE_77 sequence with SM importance scores calculated as the mean inducibility score over the three non-reference bases. Species sequences in the alignment are (top to bottom): HCA, chimpanzee, gorilla, orangutan, rhesus, marmoset. i) Heatmap (same legend as (b)) showing experimental data and Borzoi-AR predictions for hDARE_77. j) Lentiviral luciferase reporter assay normalized fold induction (K6/S0) for hDARE_77 human, HCA, and rhesus sequences with the OSTN enhancer (eOSTN)(Ataman et al., 2016) as a positive control. Linear mixed model: human versus HCA, one-sided p = 4.8 × 10⁻⁶; human versus rhesus, one-sided p = 1.4 × 10⁻⁹; human versus eOSTN, two-sided p = 0.58; n = 6 mice (5 for eOSTN). ns, not significant; *, p or adj. p < 0.05, **, < 0.01; ***, < 0.001 n = 12,124 conserved activity-up and 12,124 (sampled from 35,340 total to match accessibility, Methods) conserved constitutive peaks, 372 human-gained (activity-up) and 398 human-lost (activity-up) peaks except in (c), where 12,064 conserved activity-up, 12,039 conserved constitutive, and 370 human-gained peaks had values for all cell types.

**Figure 6:**
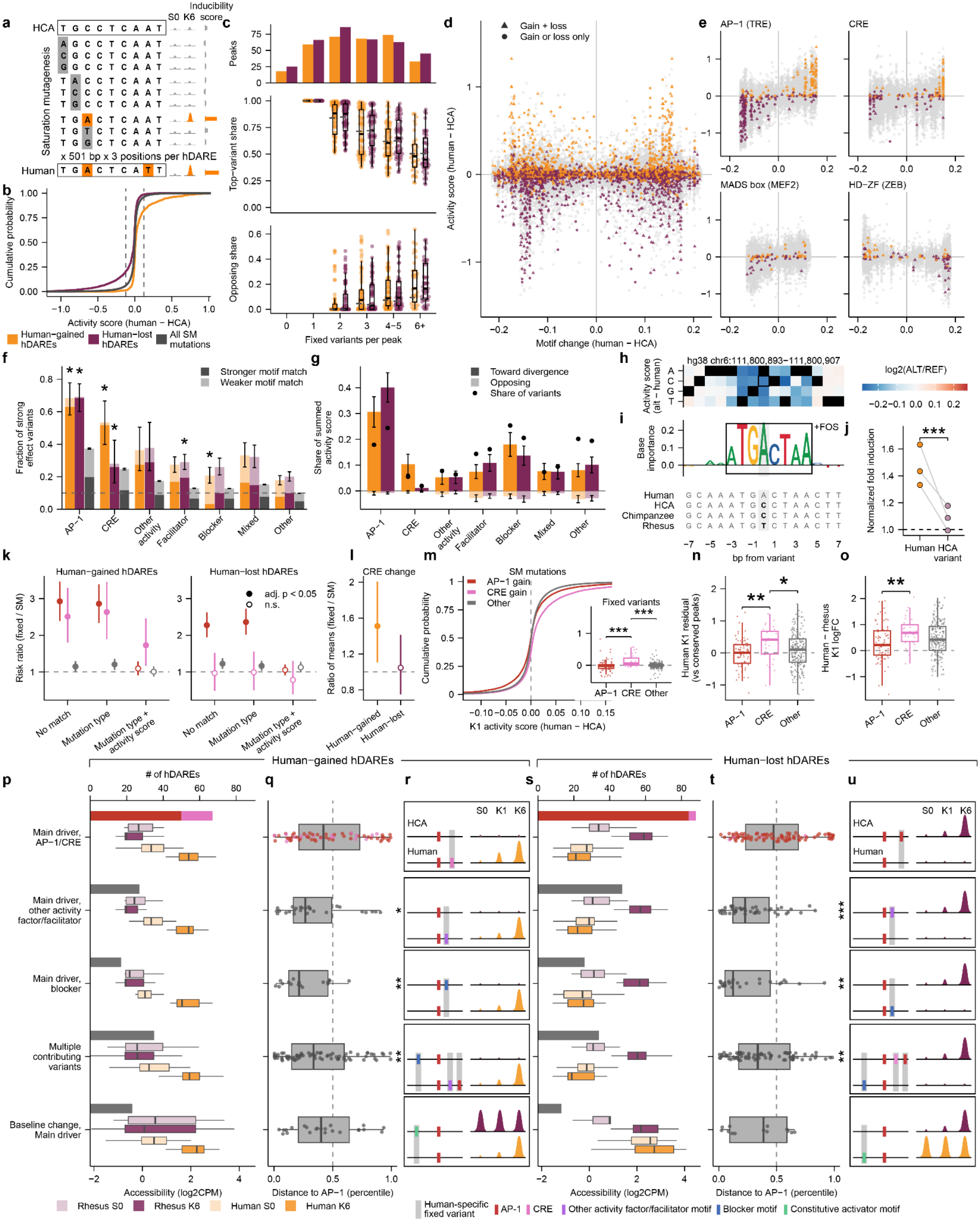
Mechanisms of human-specific evolution of neuronal activity-dependent enhancers. a) Schematic showing strategy for comparison of fixed human-specific variants versus SM mutations in hDAREs. b) Cumulative distribution of human-specific fixed variant inducibility scores (difference of predicted human K6 - S0 and HCA K6 - S0) in human-gained hDAREs, human-lost hDAREs, and all SM mutations in both categories, scored in the HCA sequences. Dashed lines, strong-effect cutoff (90th percentile of |SM score|, 0.123). Two-sample Kolmogorov-Smirnov tests against the SM distribution: human-gained and human-lost, both adj. p < 1 × 10⁻³⁰. c) Top, Histogram showing the number of hDAREs with the indicated number of fixed variants. Share of the summed absolute value of the inducibility score for all variants in each peak carried by the top variant (middle) and opposing variants (bottom) for each category of hDAREs. Dashed line represents permutation null. No bin median differed from the permutation null (1,000 shuffles of each set’s signed scores across its variants, corrected across all bins, sets and both measures): top-variant share, all adj. p >= 0.28; opposing share, all adj. p >= 0.096. Peaks per bin: human-gained, 18, 59, 71, 68, 74 and 33; human-lost, 25, 66, 86, 67, 63 and 45. d) Scatterplot showing the change in motif match on the human versus HCA sequence against the inducibility score for each fixed variant versus a background of all SM mutations in hDAREs (gray, subsampled to 50,000 points). Mutations may cause both gain and loss of different motifs, which are plotted separately and indicated by triangles when the motif change exceeds the 0.1 threshold in both directions. e) Same as (d) but subsetted to mutations falling in the indicated motif families. f) Barplot showing the fraction of variants with a strong predicted effect (inducibility score exceeding the 90th percentile of SM mutation scores) among those changing the PWM of a motif of each group above the 0.1 threshold. A variant counts in every group it changes above the threshold. Shading: solid, stronger motif match; pale, weaker. Error bars are 95% binomial CIs; the dashed line is the 10% of SM mutations expected by the cutoff. Asterisks, direction of motif change among strong-effect fixed variants differs from all strong SM mutations (two-sided exact binomial test, adj. p < 0.05). g) Barplot showing the share of the summed absolute value of the inducibility score in each peak accounted for by fixed variants in each motif class. A variant counts only for the class where it has the highest predicted effect. Shading indicates share in the same versus opposing direction as the absolute value of the summed inducibility score, dots indicate proportion of total fixed variants in each class, and error bars represent 95% t confidence intervals across peaks. CRE carried a larger share in human-gained than human-lost hDAREs (10.3% versus 1.1%; difference 9.2 percentage points, 95% CI 5.3-13.4, adj. p = 7.0 × 10⁻⁴, peak resampling) and AP-1 a smaller one (30.6% versus 40.1%; adj. p = 0.085); all other classes, adj. p >= 0.24. n = 186 human-gained and 215 human-lost peaks whose summed |inducibility score| exceeds the strong-effect cutoff. h) Heatmap showing SM inducibility score predictions in human sequence for hg38: chr6:111,800,893-111,800,907. i) Top, base importance (mean of the three alternate base inducibility scores) showing gain of FOS motif in human. Bottom, sequence alignment. j) Lentiviral luciferase reporter assay normalized fold induction (K6/S0) for hdare_77 human sequence and human sequence with the fixed HCA variant of interest (hg38: chr6:111800900:A->C). Linear mixed model, one-sided p = 2.7 × 10⁻⁶; n = 3 mice. k) Risk ratio of fixed to SM variant frequency in motif classes (colors from legend in (m)) in human-gained and human-lost hDAREs, without matching, matching mutation type, or matching mutation type and inducibility score (matched control comparison with peak-level bootstrap, Methods). Bars are 95% peak-resampled CIs, closed circles indicate adj. p < 0.05 (corrected across the three motif classes within each hDARE set and matching level). After matching on mutation type and inducibility score, only CRE gains in human-gained hDAREs remained enriched (p = 0.020); AP-1 adj. p = 0.49; and other motifs, adj. p = 0.92. l) Ratio of the mean CRE motif change (in the direction of strengthening for human-gained hDAREs and weakening in human-lost hDAREs) of fixed variants to that of SM mutations after matching on mutation type and inducibility score. Bars are 95% peak-resampled CIs, closed circles indicate adj. p < 0.05 (corrected across the three matching levels within each hDARE set, shown in Extended Data Fig. 11a). Human-gained, adj.p = 0.012; human-lost, adj.p = 0.79. m) Cumulative distribution of K1 inducibility scores for all SM mutations in human-gained hDAREs, divided into the three motif classes shown according to each mutation’s largest predicted effect. Inset, boxplots showing K1 inducibility scores for fixed variants in human-gained hDAREs. Wilcoxon rank-sum tests: CRE gain versus AP-1 gain and versus other routes, p = 7 × 10⁻¹⁰⁸ and 2 × 10⁻¹³⁹ (SM mutations; n = 7,600, 15,335 and 461,784) and p = 1 × 10⁻⁶ and 7 × 10⁻⁹ (fixed variants; n = 38, 89 and 847). n-o) Boxplots showing K1 residuals (n) and species differences in K1 log2FC (o) from the experimental data for human-gained hDAREs containing fixed variants predicted to have their largest effects on AP-1, CRE, or other motifs. n: Wilcoxon rank-sum tests, CRE gain versus AP-1 gain p = 0.0019 and versus other p = 0.024. o: Wilcoxon rank-sum tests, CRE gain versus AP-1 gain p = 0.0035 and versus other p = 0.059. n = 29 CRE gain, 75 AP-1 gain and 211 other peaks. p and s) Mechanism categories of human-gained (p) and human-lost (s) hDAREs, defined from Borzoi-AR predictions for fixed variants. Main driver indicates that the top-variant had share ≥ 0.75 of the summed |inducibility score| of the peak’s fixed variants. Bars (top axis), number of hDAREs per category; AP-1 and CRE colored as in m. Boxplots (bottom axis), measured accessibility per hDARE (median log2CPM across pseudobulk samples) by species and condition. Baseline-change hDAREs tended to be more accessible in the less inducible species than the other four categories combined (p, rhesus, p = 0.036 at S0 and 0.051 at K6; s, human, p = 2.6 × 10⁻⁸ at S0 and 2.5 × 10⁻⁸ at K6; Wilcoxon rank-sum test). n = (human-gained, human-lost) AP-1/CRE 67 and 88, other activity factor/facilitator 27 and 47, blocker 17 and 26, multiple contributing variants 35 and 34, baseline change 23 and 13. q and t) Distance to the nearest AP-1 motif in the HCA sequence for the top scoring variant in each of the main driver categories or all variants in the case of multiple contributing variants, shown as a percentile of the distances for all fixed variants in human-gained hDAREs (q) or human-lost hDAREs (t)(dotted line marks null expectation). Wilcoxon signed-rank tests of the within-peak percentile against 0.5: AP-1/CRE main drivers, adj. p = 0.66 (human-gained) and 0.76 (human-lost); other activity factor/facilitator, 0.039 and 2.2 × 10⁻⁵; blocker, 0.0032 and 0.0018; multiple contributing variants, 0.0032 and 0.0018; baseline change, 0.38 and 0.14. r and u) Schematic showing major mechanisms of human-gained hDARE (r) or human-lost hDARE (u) evolution, including gain/loss of different classes of motifs, differences in kinetics as shown by relative peak heights at K1 and K6, distance from existing AP-1 sites in the ancestral sequence, and change in accessibility at baseline or after activity stimulation. *, p < 0.05; **, p < 0.01, ***, p < 0.001 n = 323 human-gained and 352 human-lost hDAREs (974 and 1,049 fixed variants), and 1,013,403 SM mutations total across both sets.

Having established that Borzoi-AR can be used to infer activity responses accurately across species (Fig. 4c), we applied phylogenetic regression(Garland & Ives, 2000; Goolsby et al., 2017) to rank the experimentally divergent activity peaks by model-predicted evidence for differential activity responses on the human branch (Methods)(Extended Data Fig. 8). This approach enabled us to test peaks for greater change along the human lineage than expected under random drift, identifying peaks that diverged since the HCA (890 candidate hDAREs; Fig. 5a). In the experimental data, the majority of these peaks had low chromatin accessibility at baseline in both species and were induced at K6 in either rhesus (n = 398 human-lost hDAREs with loss or reduction of an ancestral activity-upregulated element) or human (n = 372 human-gained hDAREs with gain or increase of an activity-upregulated element) (Fig. 5b, Extended Data Fig. 9a), with smaller numbers representing gains or losses of activity-down elements and activity-dependent peaks that were located in human-specific deletions(Kronenberg et al., 2018)(Supplementary Table 3).

We intersected hDAREs with previously defined sets of human-specific sequences and elements (Methods). Human-lost hDAREs were enriched for human-specific insertions, which may have disrupted ancestrally activity-dependent regions. No other categories were significantly enriched in either human-lost or human-gained hDAREs (Extended Data Fig. 9c), indicating that prioritizing regions based on differences in context-specific chromatin responses uncovers a largely distinct set of putative human-specific regulatory elements compared to prior approaches.

Compared to constitutive peaks (accessibility-matched, conserved non-activity-dependent) and conserved activity-up peaks in our dataset (Extended Data Fig. 9b), human-gained hDAREs were more specifically induced in human ENs (Fig. 5c). Human-gained hDAREs were induced more quickly than conserved activity-up peaks, reaching a median of 24% of their 6-hour log2FC response by 1 hour compared to 17% for conserved activity-up peaks (median K1 residual difference 0.11 log2FC, q = 0.004). Kinetics for human-lost hDAREs did not differ from conserved activity-up peaks (K1 residual difference = -0.003, q = 0.77)(Fig. 5d, Extended Data Fig. 9d-f). Human-gained hDAREs and conserved activity-up peaks had lower GC content than constitutive peaks (Extended Data Fig. 9g), and both sets were located distal to transcription start sites (TSSs), with the majority between 1-50 kb (Fig. 5e), and exhibited H3K27ac marks in at least one ENCODE dataset (Extended Data Fig. 9j). These trends are consistent with previous evidence that most activity-regulated peaks are distal enhancers rather than promoters(Malik et al., 2014).

To examine the types of genes that hDAREs could regulate, we performed gene set enrichment analysis on genes with hDAREs versus conserved activity-up peaks within their regulatory domains. hDAREs tended to be near genes involved in neurodevelopmental processes such as neuron projection development (FDR < 0.05) with human-up experimentally divergent peaks and human-gained hDAREs having greater enrichment than the corresponding rhesus-up and human-lost sets (Fig. 5f). When correcting for the number of peaks within a gene’s regulatory domain, we found enrichment of neuron cell-cell adhesion and SYNGO synapse-related terms in genes linked to hDAREs (Extended Data Fig. 9m). Examples of genes with higher activity-dependent response in human linked to human-gained hDAREs included genes involved in dendritic spines and synapses SPTBN1, SORBS2, AGAP1, and LRRC4C and genes involved in neuron projection development CSMD3 and EPB41L3 (Supplementary Table 3).

To understand sequence level divergence and constraint across peak sets, we compared human-masked mammalian phyloP scores(Kuderna et al., 2024; Sullivan et al., 2023), a measure of ancestral sequence conservation, and gnomAD mutational constraint scores(Koenig et al., 2024), a measure of sequence constraint across modern human populations. All peak sets had positive median values for both measures. Conserved activity-up peaks had higher phyloP scores (median 0.38) than human-lost hDAREs (0.26, FDR = 2.2 × 10⁻⁹) and human-gained hDAREs (0.22, FDR = 3.3 × 10⁻¹⁷; two-sided Wilcoxon rank-sum tests) (Extended Data Fig. 9h). However, gnomAD constraint scores were not significantly different in either hDARE set (human-gained median 0.17, human-lost median 0.19, both FDR = 0.87) compared to conserved activity-up peaks (0.22)(Extended Data Fig. 9i). Together, this suggests that hDAREs arose from less deeply evolutionary conserved regions but are under similar constraint in modern human populations compared to conserved activity-up peaks, supporting the divergent regulatory potential of hDAREs.

To prioritize candidates, we focused on hDAREs that were linked to genes with species differences in activity-regulated gene expression. We linked hDAREs to genes with scE2G(Sheth et al., 2026), applied separately in each activity condition to each peak set. About half of conserved constitutive peaks were linked to genes across all conditions whereas about 40% of both conserved activity-up and human-gained hDAREs were linked specifically in the K6 condition (Fisher’s exact test FDR = 0.42 at K6) (Fig. 5g, Extended Data Fig. 9n), consistent with similar regulatory potential for hDAREs compared to conserved activity-up peaks. Genes linked to human-gained hDAREs by higher-confidence scE2G links tended to show greater activity-dependent induction in human (Extended Data Fig. 9o). Ranking genes by the number of scE2G-linked hDAREs and their linkage scores, we found two human-gained hDAREs (hDARE_77 and hDARE_362) linked to the FYN gene (Fig. 5h), which is involved in neuron projection development, synapses, and long-term potentiation(Grant et al., 1992) and is significantly activity-upregulated in both human and rhesus in the experimental data (FDR = 1.3 x 10^-7^ in human and 1.6 x 10^-4^ in rhesus), with a trend towards greater upregulation in human neurons (Extended Data Fig. 9p, logFC = 0.3, fdr = 0.18). Both hDAREs were induced only in human ENs but not INs or Astro, which was captured well by the model (Fig. 5h,i). With a chromosomally integrated lentiviral luciferase reporter assay in mouse cortical neurons (Supplementary Table 5), we validated that the human sequence of hDARE_77 acts as an enhancer capable of driving reporter gene expression with activity induction significantly higher than the HCA (one-sided p = 4.8 x 10^-6^) and rhesus (p = 1.4 x 10^-9^) alleles, at a level similar to the previously characterized OSTN enhancer(Ataman et al., 2016)(Fig. 5j).

### Identification of variants and motifs that drive human-specific activity-dependent enhancers

To understand the sequence basis of human-specific differential neuronal activity responses in hDAREs, we compared Borzoi-AR’s predicted inducibility scores for human-derived fixed variants (derived allele frequency ≥ 0.99, Methods, n = 974 and 1,049 fixed variants in human-gained and human-lost hDAREs, Supplementary Table 6) to those of every possible single nucleotide mutation (saturation mutagenesis, SM) on the HCA sequence (1,013,403 SM mutations) (Fig. 6a). Fixed variants tended to have higher inducibility scores in human-gained hDAREs and lower scores in human-lost hDAREs, consistent with predictions for whole peaks (Fig. 6b). Both human-gained and human-lost hDAREs had a median of 3 fixed variants (interquartile range 2-5), and the top-scoring one accounted for a median of about 70% of the summed variant score which was not significantly different from chance given the heavy-tailed distribution of variant effects (Fig. 6c). Inducibility scores were highly correlated on the human and HCA sequence backgrounds (Pearson = 0.94, p < 2.2 x 10^-16^), suggesting that most variants are predicted to act independently (Extended Data Fig. 10a). Fixed variants had stronger effects on inducibility than common human polymorphisms (Extended Data Fig. 10b,c), consistent with positive gnomAD constraint scores in hDAREs (Extended Data Fig. 9i).

We next compared predicted variant effects on inducibility to changes in position weight matrix (PWM) matches for motifs of expressed TFs (Fig. 6d). Strengthening AP-1 (TRE), CRE, and MADS-box (MEF2) motifs or weakening blocker motifs such as ZEB1/2 generally increased predicted inducibility (Fig. 6e). We classified motif families as AP-1, CRE, or other activity TFs based on established roles in activity response, and as facilitators, blockers, or mixed based on predicted effects on inducibility (Extended Data 10d-e, Methods, motif family regression).

Whereas SM variants with strong effects were equally likely to strengthen or weaken motifs in all activity classes, fixed variants with strong effects preferentially strengthened TRE, CRE, other activity motifs (EGR, MADS box, NPAS4, NR4) and facilitator motifs (such as TALE-type homeodomain (MEIS2, PBX1), POU domain (POU3F2/3), HD-LIM (LHX2) motifs), while weakening blocker motifs (such as Tal-related bHLH (BHLHE22, NEUROD2), HD-CUT (CUX2, SATB1), HD-ZF factors (ZEB1/2), and ARID-related) in the more activity-dependent sequence (Fig. 6f, Extended Data Fig. 10f). Although a subset of individual TFs in all classes differed in expression and/or induction between human and rhesus in the experimental data, there were no clear species-specific shifts (Extended Data Fig. 10h,i). Changes in AP-1 motifs accounted for the largest proportion of predicted variant effects (31% in human-gained and 40% in human-lost hDAREs), but variants in non-activity dependent TF motifs collectively accounted for a significant fraction of the divergence (41% and 42%, respectively)(Fig. 6g, Extended Data 10g). Thus, evolved variants influencing inducibility extend beyond core activity-responsive motifs to the broader regulatory grammar that facilitates or restricts their effects.

To assess the model’s predictions of variant effects, we performed *in silico* experiments in the previously described human OSTN activity-dependent enhancer(Ataman et al., 2016), finding high levels of agreement with published reporter assay data (Pearson 0.98; Fig. 2d). Second, we scored all human-rhesus single nucleotide differences in the experimentally divergent peaks and found that the sum of variant scores explained a significant proportion of the species differences observed in our ATAC data (R² = 0.33, p < 2.2 x 10⁻¹⁶, Extended Data Fig. 11f). Finally, we tested fixed variant effects in hDAREs using lentiviral luciferase reporter assays. In hDARE_77, a human-derived substitution creates a FOS motif with high predicted importance for inducibility (Fig. 6h-i). Reverting the human base back to the ancestral state significantly reduced activity-dependent reporter gene expression (one-sided p = 2.7 × 10⁻⁶)(Fig. 6j).

Another high-scoring fixed variant in a different peak (hDARE_39) destroys a ZEB1/2 site near AP-1/CRE (25 bp) and MEF2 motifs (14 bp), and replacing the HCA base in the human sequence also reduced reporter gene induction (p = 0.051)(Extended Data Fig. 11g,h).

Since human-gained hDAREs begin to open earlier than conserved activity-up peaks (Fig. 5d), we wondered whether this property could be attributed to their preferential gain of CRE motifs, which are bound by CREB family TFs that respond to neuronal activity through rapid phosphorylation (unlike FOS-family AP-1 TFs which require new transcription and translation). Despite the predominant contribution of AP-1 motif changes to hDARE divergence, variants affecting CRE motifs were about twice as likely to have strong effects in human-gained hDAREs as in human-lost hDAREs (Fig. 6f) and accounted for about ten times the effects (permutation q = 7 x 10^-4^)(Fig. 6g). Fixed variants created AP-1 and CRE motifs in human-gained hDAREs nearly three times as often as SM mutations, but only CRE motifs remained significantly enriched (Fig. 6k) and were strengthened more (∼1.5-fold; Fig. 6l) relative to SM mutations matched for mutation type (including CpG context) and predicted effects on inducibility (Extended Data Fig. 11a; Methods). Borzoi-AR predicted higher K1 inducibility for both SM mutations and fixed variants that caused CRE motif gains than for those that caused AP-1 or other motif gains in human-gained hDAREs (Fig. 6m). In the experimental data, human-gained hDAREs that gained CRE sites had earlier chromatin opening (Fig. 6n) and greater human-rhesus differences at the 1-hour timepoint (Fig. 6o) than those that gained AP-1 or other motif sites, while responses at the 6-hour timepoint (Extended Data Fig. 11b-c) and the number of AP-1 sites retained from the HCA were similar (Extended Data Fig. 11j-k). This difference is unlikely to reflect *trans* differences in CRE pathway activation or sensitivity across species because activity peaks with conserved CRE sites showed similar or slightly smaller early responses in human compared to rhesus (Extended Data Fig. 11d-e). Together, these findings suggest that evolutionary gains of different classes of bZIP sites can alter not only the magnitude but also the temporal properties of neuronal activity responses.

To distill general principles of hDARE evolution, we classified hDAREs by the predicted inducibility effects of their fixed variants and the motifs they alter. For hDAREs whose whole-peak inducibility score was explained by the sum of their fixed variants (57% of human-gained and 62% of human-lost hDAREs; Methods), we distinguished those with a single main driver variant (n = 134 human-gained and 174 human-lost), those with multiple contributing variants (n = 35 and 34), and those with no high-scoring single variant (n = 16 and 12) (Extended Data Fig. 11i). The most common route to divergence among these elements involved a single main driver variant altering an AP-1 or CRE site, with CRE sites making up a larger share of gains (n = 50 AP-1, 17 CRE) than of losses (n = 84 AP-1, 4 CRE) (Fig. 6p, s, Extended Data Fig. 11l).

Variants in other types of motifs also contribute to divergence in hDAREs (Extended Data Fig. 11m,n). Other main driver variants tended to cause loss (in human-gained hDAREs) or gain (in human-lost hDAREs) of blocking motifs (n = 17 human-gained and 26 human-lost hDAREs) or changes in motifs for non-bZIP activity factors or other TFs (n = 27 and 47). While variants changing AP-1/CRE sites were no closer to existing AP-1 sites in the HCA sequence than expected by chance (human-gained, adj.p = 0.66 and human-lost, adj.p = 0.76), variants that changed inducibility through effects on other activity factor/facilitator motifs (median human-gained 24 bp and human-lost 25 bp) or blocker motifs (26 and 14 bp) were located significantly closer to intact AP-1 sites than average (all adj. p < 0.04)(Fig. 6q,t). While most variants that changed activity responses altered accessibility predominantly in the activity condition, a smaller subset of fixed variants were predicted to act mainly by changing baseline accessibility (Baseline change, main driver: n = 23 human-gained and 13 human-lost hDAREs). This pattern was present in the experimental data and recapitulates Borzoi-AR’s prediction that the main variant alters inducibility by changing baseline accessibility on the human lineage (Fig. 6p,s). Together, these results reveal multiple routes by which human-derived substitutions reshape inducibility: altering activity-responsive motifs, changing the nearby motifs that shape their effects, and shifting the baseline chromatin state from which induction begins (Fig. 6r,u).

## Discussion

Our study presents a cross-species multiome atlas of gene expression and chromatin accessibility responses to neuronal activity in molecularly defined primary primate cortical cells during a critical stage when activity influences early brain development and plasticity. We develop an S2F model, Borzoi-AR, that allows us to dissect the regulatory grammar of neuronal stimulation responses and recapitulates measured human-rhesus differences. We make predictions in primate species for which primary neurons are inaccessible, reveal multiple sequence mechanisms by which human-derived substitutions can create or destroy activity-responsive enhancers, and identify candidate human divergent activity regulated elements (hDAREs). Our findings implicate human-derived gains of CRE motifs in enhanced early activation of human-gained hDAREs, suggesting that evolutionary changes on the human lineage have altered both the magnitude and timing of activity responses.

Because context-specific responses are more subtle than the tissue and cell type differences that have been the focus of many recent S2F studies(Linder et al., 2025; Nagai et al., 2026), we co-cultured human and rhesus primary cells in a shared environment to isolate cell-intrinsic regulatory changes by minimizing batch effects and other cell-extrinsic differences. Compared to a reference atlas, human cells in our primary culture system, especially cortical excitatory neurons, exhibited significantly higher transcriptomic fidelity than organoids, which tend to have more immature and metabolically stressed neurons(Bhaduri et al., 2020) and iNeurons, which lack key cortical lineage TFs(Habich et al., 2025; Shan et al., 2024) (Extended Data Fig. 3). Primary neurons also matured to the equivalent of late gestation and infancy, when spontaneous and sensory-evoked activity shape development. As neuronal activity responses are highly cell type-specific and maturation-dependent, this fidelity was crucial for our goal of identifying the regulatory mechanisms and principles underlying the evolution of neuronal responses to activity during human cortical development.

We built our S2F model on the well-validated Borzoi model(Hingerl et al., 2025; Linder et al., 2023), fine-tuned for the study of neuronal activity-dependent responses. We extended model interpretability approaches to comparisons between activity-stimulated and silenced conditions, allowing us to compute contrastive attribution, whole-peak, and variant scores to isolate the regulatory grammar of the activity response. A concurrent study conditioned a Borzoi-based model on an AP-1 motif activity score to predict activity-associated accessibility across mammals without stimulation data(H. Liu et al., 2026); our model instead learns activity responses, and the motifs driving them, directly from stimulated versus silenced primary cortical neurons. Because Borzoi-AR accurately recapitulated experimental human-rhesus differences and requires only genome sequence as input, we predicted activity responses across the primate phylogeny, including species from which primary neurons are inaccessible and the inferred human-chimpanzee ancestor (HCA) sequence. Moving beyond pairwise comparisons with outgroups, we used phylogenetic regression to identify and rank peaks whose predicted activity response diverged on the human lineage (hDAREs). This approach combines an evolutionary tree-based treatment of predicted regulatory activity(Kaplow et al., 2023) with S2F-based polarization of human-derived changes(Kaplow et al., 2023; Mangan et al., 2026; Wang et al., 2026; Yamada et al., 2026), and extends these approaches to neuronal activity responses rather than baseline accessibility.

Several lines of evidence support enhancer activity at hDAREs. They are enriched near genes involved in neurodevelopment, including neuron projection development and synapses, are linked to genes at similar rates as conserved activity-up peaks, are associated with concordant species differences in activity-dependent gene expression, and are under constraint in modern human populations. We confirmed that the human sequences of several hDAREs drove higher levels of activity-dependent reporter gene induction than the HCA or rhesus alleles or the human sequence with single causal variants through luciferase reporter assays, but future higher throughput experiments such as massively parallel reporter assays are needed to test the enhancer activity of hundreds of hDAREs and their causal sequence variants. Individual hDAREs have predicted links to activity-upregulated genes implicated in neurodevelopmental disorders, including SFARI autism-associated genes LRRC4C, AGAP1, and SPTBN1 (Cousin et al., 2021; Rosenfeld et al., 2021; Satterstrom et al., 2020; Zhou et al., 2022). Targeting hDAREs in their native sequence contexts will be necessary to confirm linked genes and disentangle cellular phenotypes in neurodevelopment and disease.

Although there has been a strong focus on AP-1 TFs as central regulators of neuronal activity response(Carter et al., 2026; H. Liu et al., 2026; Malik et al., 2014), a strength of our approach is that it is unbiased with respect to the TFs involved in the evolution of activity-dependent regulation. We found that AP-1 family motifs make the largest contributions to activity responses (Figures 3 and 4), and that single variants causing human-specific gains and losses of AP-1 motifs are the largest individual drivers creating hDAREs. However, our analysis also revealed that, collectively, changes in other motifs are a major mechanism for creating hDAREs, including motifs that facilitate or block the effects of AP-1 and motifs that change baseline accessibility and therefore the dynamic range available for induction (Figure 6).

Although de novo motif discovery on Borzoi-AR contrastive attributions identified AP-1 motifs as the strongest drivers of observed activity responses in both human and rhesus, AP-1 had a slightly but significantly lower contribution in human whereas a CRE half site (closest match ATF1) had higher contribution, suggesting a rebalancing of AP-1 and CRE motifs in human activity-up peaks. Similar early responses across species in peaks with conserved CRE sites argue against a trans difference in global CREB signaling upstream. Complementary analysis based on PWM score changes and predicted variant effects found that a disproportionate share of human-gained hDAREs were created through gain or strengthening of CRE motifs. In addition, fixed variants were more likely to cause CRE gains, but not AP-1 gains or CRE losses, than possible mutations with similar effect sizes in the same peaks. Human-gained hDAREs, especially those with CRE motif gains, responded earlier than conserved activity-up peaks while maintaining similar late responses. Although both AP-1 and CREB family factors can bind to CRE motifs with different affinities(Rodríguez-Martínez et al., 2017), the observed timing difference suggests that posttranslationally activated factors in the CREB/ATF family are likely acting at these sites. With as many AP-1 sites as other human-gained hDAREs, CRE-gain hDAREs may represent a class of peaks whose opening is initiated by CREB/ATF binding and sustained by AP-1 binding. The addition of CREB/ATF binding sites could contribute both to earlier responses and to greater sensitivity to brief periods of activity(Tyssowski et al., 2018) in human neurons. Future studies could specifically focus on dynamics by sampling more granular timepoints after activity stimulation and/or modeling a continuous transition between accessibility states rather than discrete timepoints. Together, these findings suggest that the onset of an enhancer’s activity response is encoded in its sequence through the balance between sites for CREB/ATF and AP-1 factors, and that human-derived changes to this balance have changed the kinetics of a subset of newly defined human-gained hDAREs.

Our study has several limitations that open avenues for future work. Our experimental atlas includes human and rhesus, and we used model predictions to isolate changes on the human lineage. Directly measuring comparable neuronal activity responses in other great apes for which primary cells are inaccessible will require stem cell-derived cortical neurons with improved maturation, homogeneity, and fidelity to in vivo cell types. Although several recent studies alongside ours have shown that models trained on one species can make accurate predictions in other species(Kaplow et al., 2022; H. Liu et al., 2026; Wang et al., 2026), a complementary model trained on rhesus data could enable additional cross-species analyses at the cost of independent species validations. Because related TFs recognize similar sequences, our motif analyses nominate regulatory sequence classes and TF families without establishing which factors occupy individual elements, a known limitation of sequence-based models.

We integrated experimental and model-based evidence for human divergence when defining hDAREs, prioritizing strong candidates and excluding elements that may have changed repeatedly in different directions during primate evolution. Comparisons across additional primate branches could test whether the human-derived features we have discovered, such as the increased contribution of CRE motifs, are specific to humans or also arose independently in other lineages. We focused on late fetal/early postnatal stages when neuronal activity has a critical role in neurodevelopment using depolarization and synaptic activity to broadly identify responses. Future studies could examine how regulatory principles extend across maturation and physiological patterns of activity within intact circuits to adjust gene expression and drive activity-dependent developmental refinement, homeostatic plasticity, or experience-dependent plasticity.

Our study extends single-cell atlases and S2F deep learning models beyond static maps of the brain’s constituent cell types to the evolution of cell type-specific responses in the context of neuroplasticity. Dynamic responses are crucial to allow organisms to alter their behavior in response to a changing environment, and the capacity for dramatic behavioral adaptability and complex learning is a defining feature of human cognition. Our approach provides a path toward a mechanistic understanding of how human-derived sequence changes can alter activity-dependent gene regulation and contribute to the evolution of the human brain.

## Author contributions

Conceptualization: J.L.W., S.W., K.S.P., A.A.P.; Formal analysis: J.L.W., S.W.; Funding acquisition: J.L.W., K.S.P., A.A.P.; Investigation: J.L.W., S.W., K.F., S.N., J.W.W.B., M.S.O., A.B., D.M.S., L.E.H., B.J.P.; Methodology: J.L.W., S.W., S.N., A.E., N.K.S., B.J.P.; Project administration: K.S.P., A.A.P.; Resources: N.K.S.; Software: J.L.W., S.W., N.K.S.; Supervision: J.L.W., B.J.P., K.S.P., A.A.P.; Visualization: J.L.W., S.W.; Writing – original draft: J.L.W., S.W.; Writing – review & editing: J.L.W., S.W., K.S.P., A.A.P. All authors reviewed and approved the final manuscript.

## Acknowledgements

We thank Jessica West and Nadav Ahituv for plasmids, equipment, and advice related to luciferase assays; Matthew Schmitz, Mohammed Mostajo-Radji, and Yashodara Abeykoon for assistance with rhesus tissue collection; Walter Mancia, Marilyn Steyert, and Kyle Ko for assistance with mouse embryo harvest and dissection for mouse primary cultures; Kaylynn Hoglin for assistance with lentivirus production; Alex Starr for the human-masked phyloP track and advice about comparing distributions of fixed and polymorphic variant scores; current and former members of the Pollen and Pollard labs, especially Alexander Floren and Xinru Zhang, for helpful discussions; and Kelsey Tyssowski for methodological advice and helpful insights. We thank Alice Tarantal at the National Biomedical Research Institute, UC Davis and Shaohui Wang for providing samples; and the Center for Advanced Technology at UCSF, Northwest Genomics Center, and CZ Biohub Genomics Sequencing cores.

## Extended Data figures

**Extended Data Figure 1:**
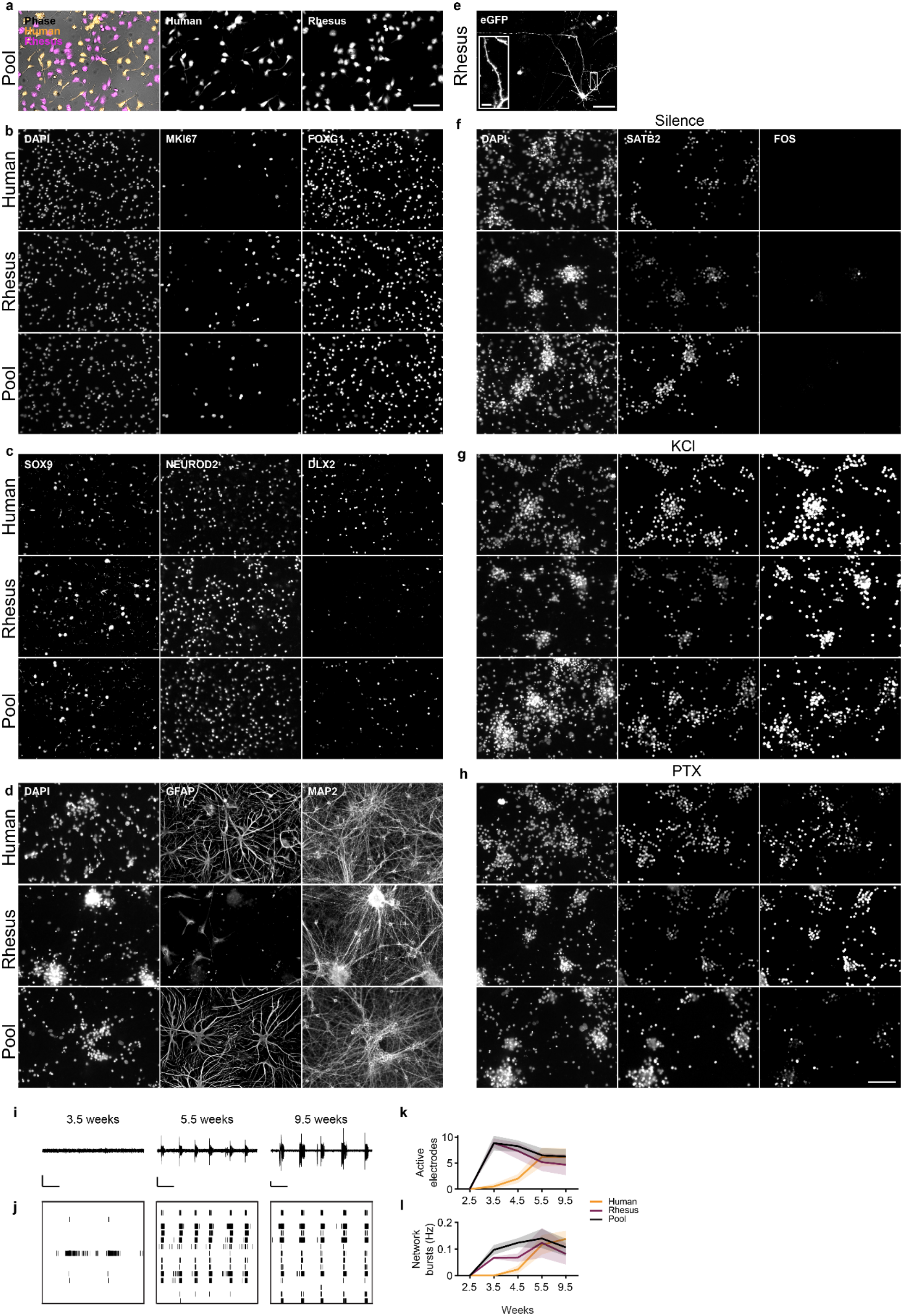
Molecular and electrophysiological characterization of human and macaque primary cortical cells. a) Human and rhesus cortical cells labeled separately with different CellTrace dyes before pooling, 1 day after plating in interspecies pools. b) Immunohistochemistry of human and rhesus primary cells, showing expression of telencephalic marker FOXG1 and cycling cell marker MKI67 with nuclei marked by DAPI. Cells from each species were grown separately in parallel to the pooled cultures used for multiome sequencing. c) Immunohistochemistry of human and rhesus primary cells showing expression of cell type markers SOX9 (radial glia), NEUROD2 (excitatory neurons), and DLX2 (inhibitory neurons) three days after plating. d) Immunohistochemistry of human and rhesus primary cells showing expression of GFAP (astrocytes) and MAP2 (neurons) at 5.5 weeks of maturation. e) Sparse lipofectamine eGFP labeling of a rhesus neuron at 6 weeks of maturation reveals complex neuronal morphology including dendritic spines (inset). Scale bars, 100 μm (main) and 10 μm (inset). f-h) Immunohistochemistry of SATB2 (excitatory neurons) and FOS in the pooled culture in the Silence (top), KCl (middle), and PTX (bottom) activity conditions. i) Representative raw extracellular voltage trace from one electrode in a human–rhesus pooled-culture well. Each trace shows 30 s of the recording. Scale bars, 5 s (horizontal) and 25 µV (vertical). To better show spike waveforms, the vertical range differs between timepoints (±50, ±60 and ±110 µV). j) Spike raster plots for all 16 electrodes of the same well over the same 30 s windows as in i. Each row is one electrode and each tick is one detected spike. k) Development of spontaneous activity across maturation in wells containing human cells (orange; n = 6 wells), rhesus cells (purple; n = 6 wells) or human–rhesus pools (black; n = 12 wells) showing the number of active electrodes per well (of 16 total). Lines show the mean across wells and shading shows ± standard error of the mean (SEM). l) Network burst frequency (Hz). Lines show the mean across wells and shading shows ± SEM. Scale bar (panels a-h), 100 μm. The scale bar in panel h applies to b-d and f-h.

**Extended Data Figure 2:**
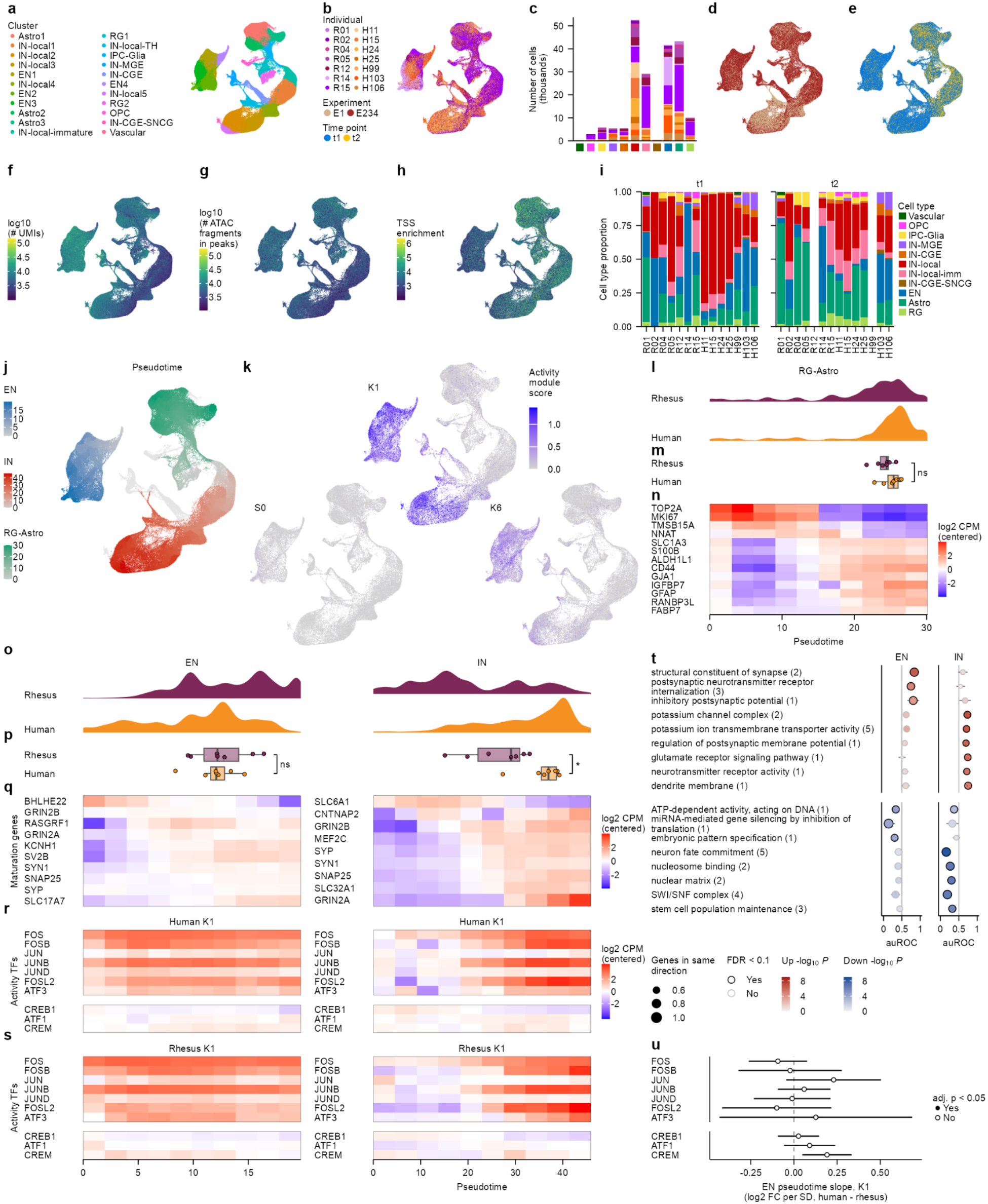
Multiome quality control and characterization of maturation across cell types and species. a) Annotated cell clusters before combining into the cell types shown in the main figure. b) UMAP showing nuclei colored by individual of origin. c) Barplot showing the makeup of each cell type, labeled by legend in (i), by individual. d-h) UMAPs showing nuclei colored by experiment (d), timepoint (e), number of RNA UMIs (f), number of ATAC fragments in peaks (g), and Signac TSS enrichment (h). i) Cell type proportions for each individual at each of the maturation timepoints. j) Monocle pseudotime trajectories for EN, IN-local, and RG-Astro cell classes. Cell types for which pseudotime was not calculated are shown in light gray. k) UMAPs showing nuclei colored by activity module score based on expression of canonical ERGs. Color scale shows zero to the 99th percentile of scores in the K1 condition, and values outside this range are set to the nearest limit. l,o) Ridgeplot showing the distribution of human and rhesus cells along the maturation pseudotime trajectory for the RG-Astro lineage (l) and the EN and IN-local lineages (o), with cells pooled across all conditions and timepoints. m, p) Boxplot showing the median pseudotime of cells from each individual along the RG-Astro, EN, and IN-local trajectories. Wilcoxon rank-sum test on individual medians, human versus rhesus, adj. P across the three trajectories: RG-Astro, 0.19; EN, 0.62; IN-local, 0.021; n = 7 individuals per species. n, q) Heatmap showing expression of maturation-associated genes along the binned pseudotime trajectory including cells from all species and conditions. Color shows pseudobulk log2(CPM+1) per bin, centered on the mean of each gene across bins, so values are log2 differences from that mean (color scale shared across cell types). RG-Astro with maturation genes from (Sloan et al., 2017), ENs with maturation genes from (Gordon et al., 2021; Herring et al., 2022; Wallace & Pollen, 2024), and INs with maturation genes from (Herring et al., 2022; Keefe et al., 2025). As pseudotime progressed, we observed downregulation of NMDAR subunit GRIN2B and upregulation of GRIN2A in ENs, an increase in synaptic gene expression in ENs (SYN1, SNAP25, SYP, SV2B, SLC17A7) and INs (SYN1, SNAP25, SYP, SLC32A1), and upregulation of genes involved in mature cellular functions such as glutamate transport (SLC1A3) in astrocytes. r, s) Heatmap showing expression of activity-regulated TFs along the binned pseudotime trajectory in the K1 condition in human (r) and rhesus (s) EN (left) and IN-local (right). Color shows pseudobulk log2(CPM+1) per bin, centered for each gene on its mean across the S0 and K1 bins of each species and trajectory (color scale shared across cell types and species). In each heatmap, the top block shows transcriptionally activated ERGs, and the bottom shows posttranslationally activated CRE-binding TFs. t) GO terms associated with expression changes along the EN (left) and IN (right) pseudotime trajectories. auROC is the probability that a gene in the term has a higher pseudotime statistic than a gene outside it (gray line, 0.5, no enrichment); error bars, 95% confidence intervals. Dot size, proportion of genes in the term that change in the indicated direction (up or down along the pseudotime trajectory); color, −log10(nominal p value); black outline, FDR < 0.1 (BH-corrected across all GO terms tested within each trajectory). Terms significant in EN (FDR < 0.1) or IN-local (FDR < 0.001) were grouped by semantic similarity, and the most significant term of each group is shown for both trajectories with the number of significant grouped terms in parentheses. u) Species differences in the change in expression of activity-regulated TFs along the EN pseudotime trajectory in the K1 condition. Points show the human minus rhesus difference in pseudotime slope within the pseudotime range covered by both species (5.21-17.55); error bars, 95% confidence intervals. Positive values indicate that genes increase more with pseudotime in human than in rhesus. None of the slopes differed significantly across species (Wald z-tests, n = 7 individuals per species, all adj. P > 0.085). ns, not significant; *, adj. p < 0.05.

**Extended Data Figure 3:**
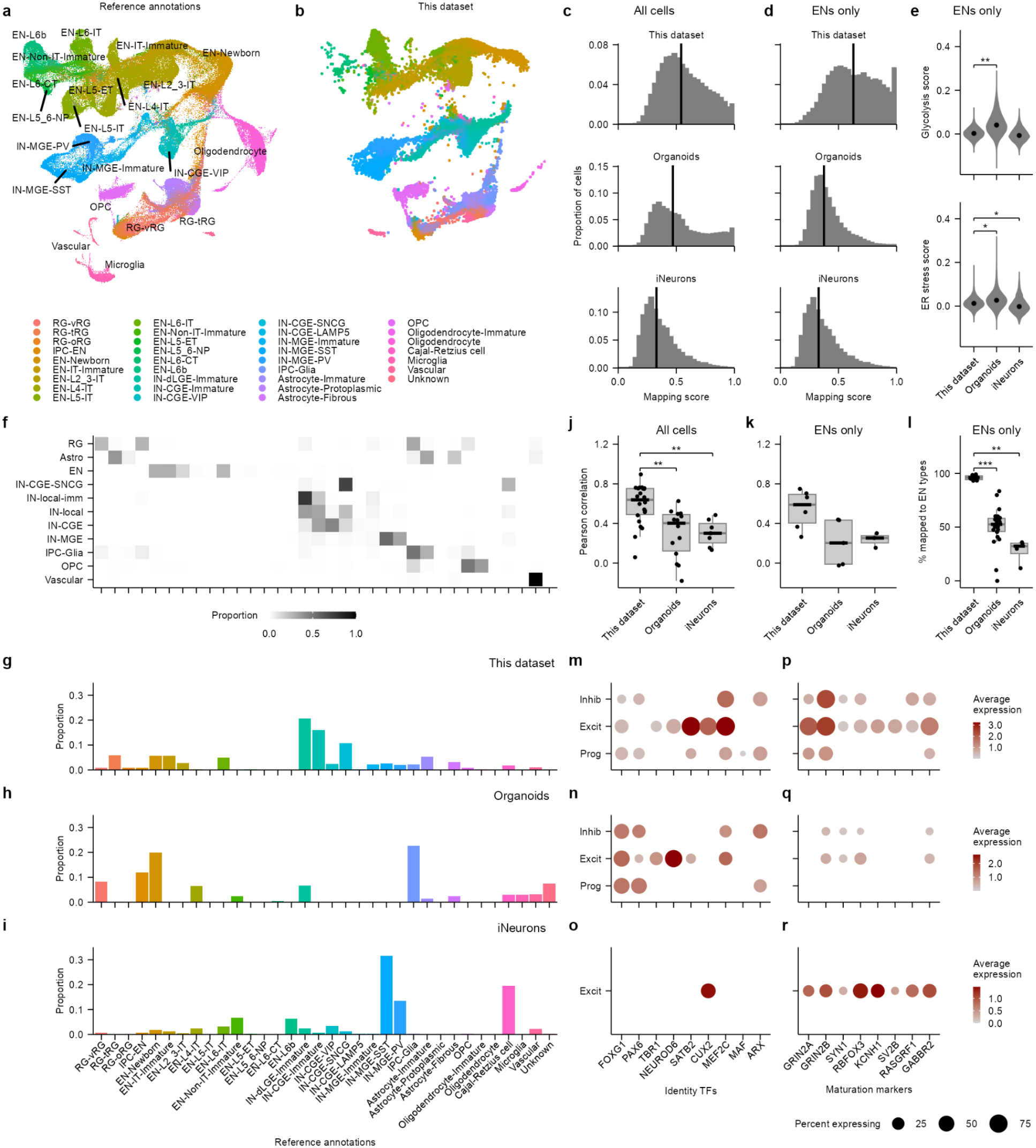
Benchmarking primary culture system to reference atlas shows improved fidelity and maturation compared to other human model systems. a) UMAP based on reprocessed snRNA-seq data from ref. (Wang et al., 2025), colored by reference cell type. b) Human nuclei from this dataset projected onto the reference UMAP in (a), coloured by predicted reference cell type. c) Histograms showing distributions of mapping scores (maximum cell-type prediction score from Seurat label transfer, Methods) for this dataset (top), organoid data compiled from multiple studies(He et al., 2024), and iNeurons(Shan et al., 2024). Black lines mark the median. Bars show the proportion of cells in each bin. Mapping scores are significantly higher in this dataset compared to organoids and iNeurons (median 0.54 in this dataset with n = 78,679 cells, 0.47 in organoids with 200,000 cells, and 0.33 in iNeurons with 3,738 cells, Wilcoxon rank-sum tests on all cells, all adj. p < 2.2 × 10^-16^). The probability that a cell from this dataset scores higher is 0.58 vs organoids and 0.81 vs iNeurons. d) Same as (c) but for neurons annotated as excitatory neurons in each dataset (median 0.63 in this dataset, 0.37 in organoids and 0.33 in iNeurons). The probability of a higher score in this dataset is 0.82 vs organoids and 0.86 vs iNeurons. Wilcoxon rank-sum tests as in (c), both adj. p < 2.2 × 10⁻¹⁶; n = 16,064; 98,416; 3,583 cells. e) Violin plots showing glycolysis (top) and ER stress (bottom) module scores for ENs in each dataset. Violins show single cells; black points mark the median. Wilcoxon rank-sum tests on the median score per sample, across the 7 individuals in this dataset, 22 organoid publications and 4 iNeuron samples (BH-adjusted across the two comparisons for each score), show that glycolysis scores, indicating neuronal immaturity, were lower in this dataset than in organoids (median of sample medians −0.001 vs 0.035; adj. p = 0.007) and not significantly different from iNeurons (−0.012; adj. p = 0.073). ER stress scores were lower in iNeurons than in this dataset (−0.012 vs 0.019; adj. p = 0.024) and lower in this dataset than in organoids (0.019 vs 0.027; adj. p = 0.013). f) Heatmap showing the proportion of cells annotated to each cell type in this dataset (rows) assigned to their best mapping reference cell type based on mapping to ref. (Wang et al., 2025) (columns, in the order of the x axis in g-i). g-i) Barplot showing the proportion of all cells in this dataset mapping to each reference cell type in this dataset (g), organoids (h), and iNeurons (i). j-k) Pearson correlation of mean expression across the top 50 marker genes of each reference type, between query cells and reference cells of the same predicted type, for all reference types (j) and excitatory reference types only (k). Points are reference types that were predicted for at least 100 cells in each dataset (j, n = 22, 14 and 7 for this dataset, organoids and iNeurons; k, n = 6, 5 and 3). Correlations were higher in this dataset than in organoids and iNeurons across all types (medians 0.64, 0.40 and 0.30; Wilcoxon rank-sum tests, adj. p = 0.0012 and 0.0019) and in excitatory neuron types (adj. p = 0.052 for both). l) Percentage of each sample’s excitatory neurons annotated in each dataset whose predicted reference type is excitatory. Points are samples (n = 7 donors, 22 organoid publications and 4 iNeuron samples). Pooled across samples, 97.6% of excitatory neurons in this dataset mapped to excitatory types, compared with 55.0% in organoids and 23.4% in iNeurons (Wilcoxon rank-sum tests on the percentage per sample, adj. p = 2.6 × 10⁻⁶ vs organoids and 0.006 vs iNeurons). m–r) Expression of cortical cell type identity transcription factors (m–o) and maturation markers (p–r) in progenitors, excitatory neurons and inhibitory neurons of this dataset (RG, EN and IN-local), organoids (dorsal telencephalic NPC and IP, dorsal telencephalic NT-VGLUT neurons and ventral telencephalic NT-GABA neurons) and iNeurons (all clusters except the immature cluster, classified as excitatory neurons). Dot size shows the percentage of cells expressing each gene (not drawn below 10%); colour shows log(1 + mean normalized expression), scaled separately for each dataset. * adj. p < 0.05, ** < 0.01, *** < 0.001

**Extended Data figure 4.**
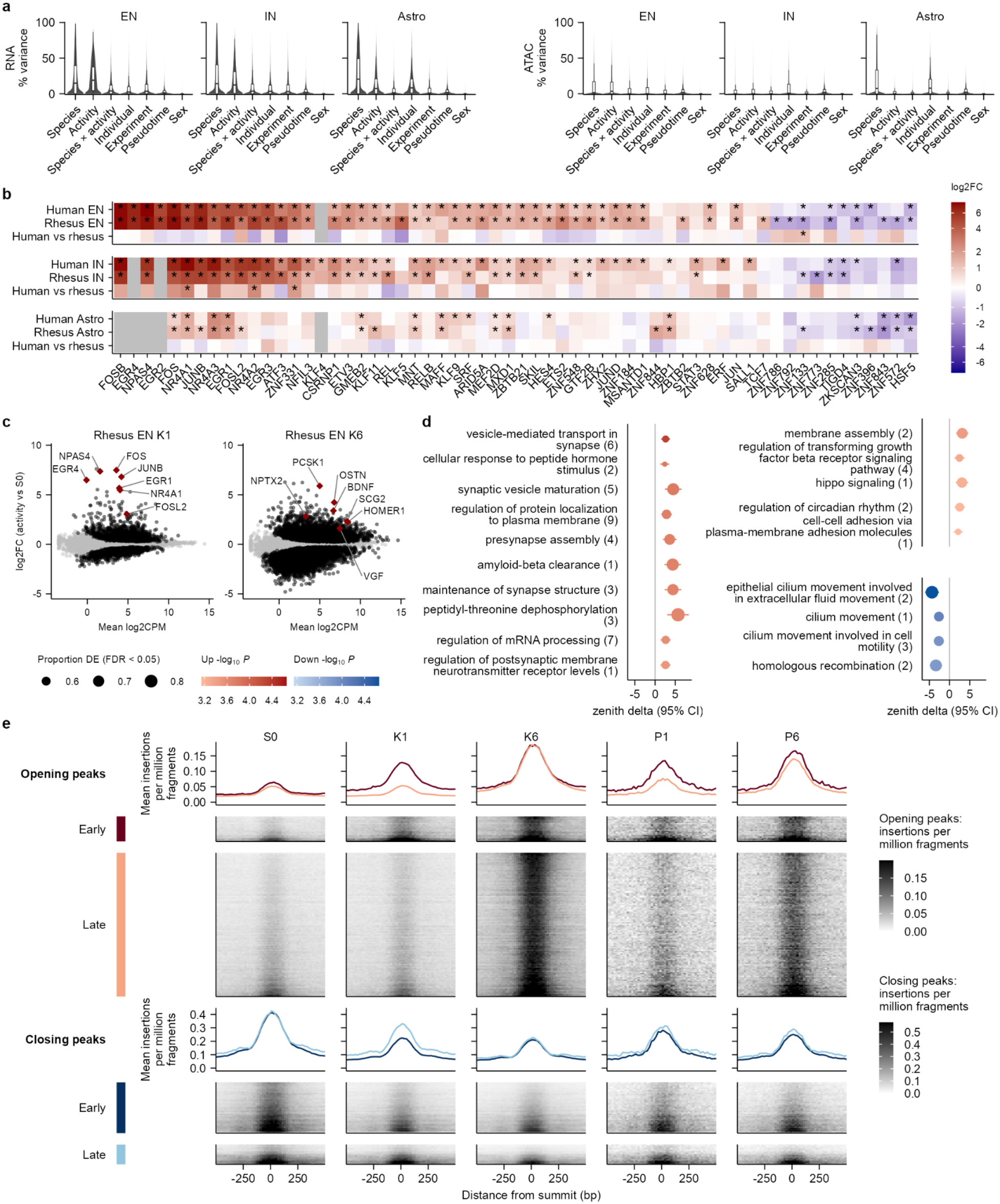
**(related to Figure 1)** a) Variance partition analysis for RNA (left) and ATAC (right) in the three most abundant cell types. Violins show the distribution across genes or consensus peaks of the percentage of variance in pseudobulk expression or accessibility explained by each term. Species x activity is an interaction term describing species differences in activity responses (Methods). Residual variance is not shown (median for EN, IN and Astro, respectively: 19.8%, 19.7% and 22.6% for RNA; 57.9%, 72.8% and 54.8% for ATAC). Box plots show the median (center line) and interquartile range (box), with whiskers extending to 1.5x the interquartile range; outliers are not drawn. b) Log2FC for K1 versus S0 for activity-regulated TFs(Lambert et al., 2018) in EN, IN, and Astro with FDR < 0.01 in at least one cell type, selected by largest |log2FC| and ordered by log2FC. Human vs rhesus shows the species difference in induction (human − rhesus log2FC). Grey, gene not tested in that cell type. The colour scale is pseudo-logarithmic. c) Scatterplots showing mean (average of S0 and KCl log2cpm) pseudobulk normalized expression for all genes (gray) including activity DEGs (black; FDR < 0.01, dreamlet linear mixed model, n = 16,522 genes) versus log2FC for K1 versus S0 (left) or K6 versus S0 (right) in rhesus ENs, highlighting known ERGs and LRGs. d) Gene Ontology terms enriched among upregulated (red) or downregulated (blue) genes at K6 in ENs (both species combined; zenith competitive gene set test). Terms with FDR < 0.085 are shown, clustered by semantic similarity. Each row shows the representative term with the number of clustered terms in parentheses. Points, zenith delta (difference in mean differential expression statistic between genes inside and outside the set); error bars, 95% confidence interval; point size, proportion of genes in the set differentially expressed in the indicated direction (FDR < 0.05); color, nominal P value. e) Chromatin accessibility plotted as mean Tn5 insertions per million fragments in human ENs at peaks that respond to KCl (FDR < 0.01 at K1 or K6), centered on peak summits. Peaks were divided into those opening or closing at K6, then into early (more than half of the K6 log2FC vs S0 present at 1 hour; n = 1,929 opening, 3,901 closing) and late (n = 11,044 opening, 1,528 closing) groups. In the heatmaps, each row is ordered by decreasing |log2FC| at K6 within each group and represents the mean of 100 ordered peaks (the last row also includes remaining peaks). Color scales are capped at the 99th percentile for each direction. n = 3,825 (S0), 3,034 (K1), 5,695 (K6), 146 (P1) and 312 (P6) nuclei. *, FDR < 0.01

**Extended Data figure 5.**
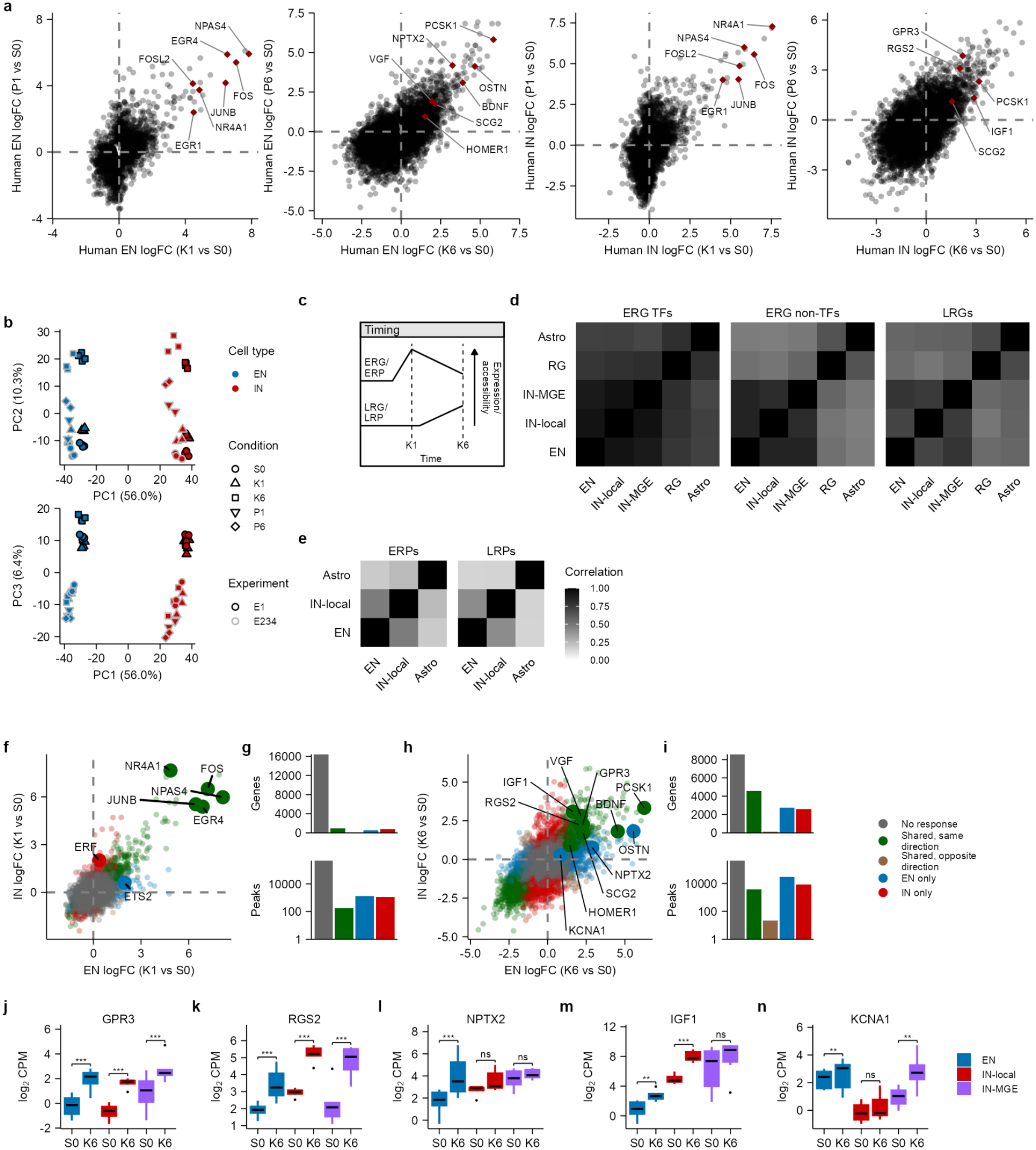
**(related to Figure 1)** a) Scatterplot showing KCl versus PTX gene expression responses in human EN and IN-local as logFC against the S0 condition. Plotted genes have FDR < 0.05 in at least one of the two contrasts. Red diamonds mark ERGs (1 hour plots) and LRGs (6 hour plots) highlighted in panels f/h and Fig. 1. Gene expression changes are correlated between KCl and PTX conditions (Pearson r over the plotted genes (left to right): 0.55, 0.60, 0.52 and 0.57; n = 3,737; 10,507; 5,470 and 10,629 genes; all p < 2.2 × 10^-16^). At 6 hours, downregulated genes scatter more than upregulated genes, mainly because their logFCs are less precise: scaled by their standard error, their departure from the fitted line (Deming regression; Methods) is 0.89-fold (EN) and 1.10-fold (IN) that of upregulated genes. b) Principal component analysis (PCA) of normalized (log2CPM) pseudobulk gene expression in human EN and IN-local, based on the cross-cell type dreamlet model in human cells (Methods). Each point is one individual in one activity condition and one cell type. The PCA used the 2,000 most variable genes among those with mean expression ≥ 1 log2CPM in ENs or INs. PC1 (56.0% of variance) separates samples by cell type (R² = 0.98), PC2 (10.3%) by activity condition (R² = 0.96) and PC3 (6.4%) by experiment and individual (R² = 0.88 and 0.91; individuals are nested within experiments). Each R² value is the fraction of variance in a PC’s sample scores in a separate linear model for each variable. Fill color shows cell type, shape shows condition and outline shows experiment. n = 7 individuals at S0, K1 and K6, and 2 individuals at P1 and P6. c) Schematic of activity response timing showing classification of activity-regulated genes and peaks in (d) and (e). Early-response genes and peaks (ERGs and ERPs) rise rapidly and peak by K1. Late-response genes and peaks (LRGs and LRPs) peak at K6. Genes with FDR < 0.01, or peaks with FDR < 0.05, at K1 or K6 in at least one cell type were classified as late-response when the absolute logFC was larger at K6 than at K1 in most of the cell types where they were significant (ties classified as late-response), and as early-response otherwise. ERGs were classified as TFs based on ref. (Lambert et al., 2018). d) Pearson correlation of K1 or K6 versus S0 logFC for activity-dependent genes across EN, IN-local, IN-MGE, RG, and Astro based on the cross-cell type dreamlet model in human cells (Methods), for ERG TFs (n = 81), ERG non-TFs (n = 729) and LRGs (n = 10,803). Correlations use K1 logFC for ERGs and K6 logFC for LRGs across all cell types. e) Pearson correlation of K1 or K6 versus S0 logFC for activity-dependent peaks in EN, IN-local, and Astro, based on the cross-cell type dreamlet ATAC model in human cells for ERPs (n = 1,696) and LRPs (n = 42,421). f,h) logFC in ENs against logFC in IN-local at K1 (f) and K6 (h) for all genes in the cross-cell type dreamlet model in human (n = 18,607). Points are coloured by response category at FDR < 0.01 (dreamlet linear mixed model). Shared genes are significant in both cell types, with logFCs of the same sign (same direction) or opposite signs (opposite direction). EN-only and IN-only genes are significant in one cell type, and genes with no response are significant in neither. Example genes with previously reported shared or cell type-specific activity induction are labeled. g,i) Number of genes (top, linear axis) and peaks (bottom, log10 axis) in each response category at K1 (g) and K6 (i), with genes at FDR < 0.01 and peaks at FDR < 0.05. j-n) Boxplots showing normalized median gene expression values for genes with previously reported cell type-shared (GPR3, RGS2), EN-biased (NPTX2), IN-local-biased (IGF1), or IN-MGE-biased (KCNA1) activity induction across pseudobulk samples (log2 CPM) at S0 and K6 in EN, IN-local and IN-MGE. K6 vs S0 FDR (dreamlet linear mixed model) in EN, IN-local and IN-MGE, respectively: GPR3, 2.5 x 10⁻⁷, 5.5 x 10⁻⁸ and 6.2 x 10⁻⁴; RGS2, 2.1 x 10⁻⁸, 3.3 x 10⁻¹⁴ and 9.5 x 10⁻⁹; NPTX2, 1.4 x 10⁻⁷, 0.086 and 0.53; IGF1, 0.0069, 7.1 x 10⁻¹⁴ and 0.12; KCNA1, 0.0061, 0.57 and 0.0011. n = 7 individuals. * FDR < 0.05, ** < 0.01, *** < 0.001, ns not significant.

**Extended Data figure 6.**
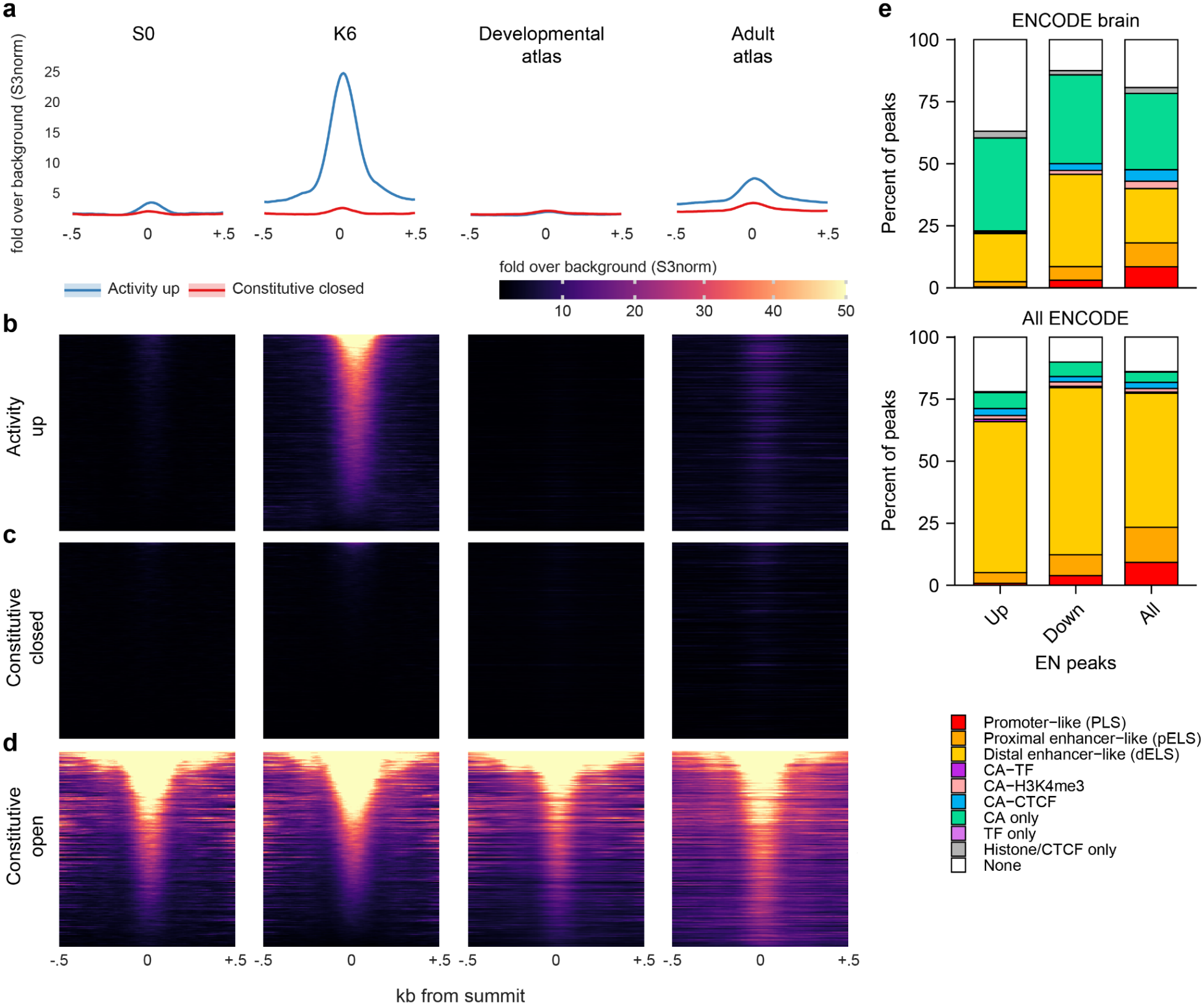
**(related to Figure 1)** a) Mean coverage profiles for activity-up peaks and constitutively closed peaks in human ENs in our dataset (S0 and K6 conditions), a developmental atlas (late second trimester samples)(Wang et al., 2025), and an adult(Li et al., 2023) atlas. b) Coverage heatmaps of chromatin accessibility for 8,331 activity-up human EN peaks in the bottom quartile of S0 accessibility in our dataset and the reference atlases (first three panels are the same as in Figure 1p). Blocks are drawn over +/- 500bp around the summit in 10bp bins and collapsed to bands of 40 peaks. c) Coverage heatmaps as in (b) for peaks that are closed in both S0 and K6 conditions in our dataset. d) Coverage heatmaps as in (b) for peaks that are open in both reference atlases. e) Stacked barplot showing the percent of peaks in each set (activity-up, activity-down, or all peaks) whose summit overlapped each of the ENCODE v4 cCRE categories(Moore et al., 2026) in brain biosamples (top) or across all biosamples (bottom).

**Extended Data figure 7.**
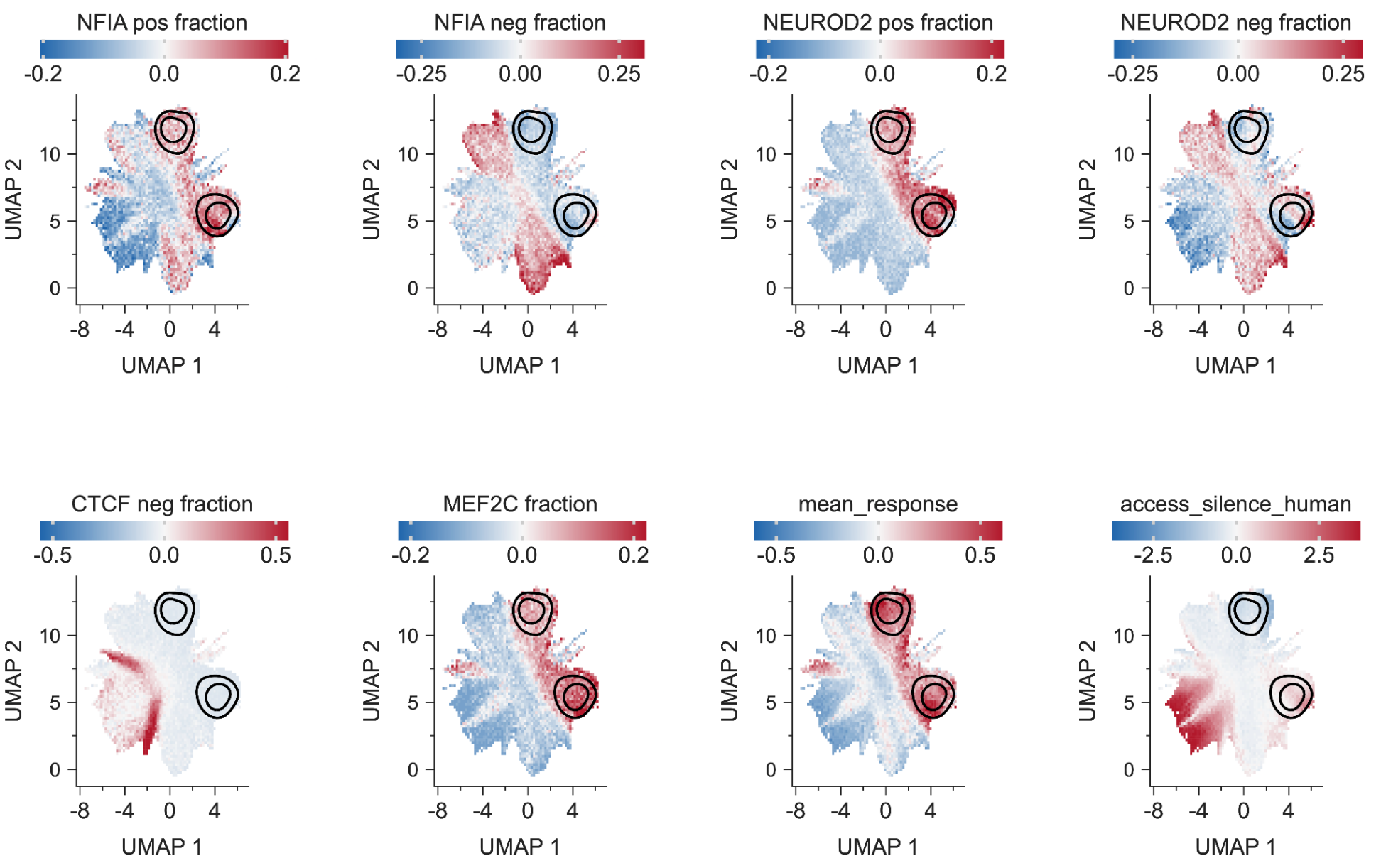
**(related to Figure 4)** Motif families occupy distinct regions of the ortholog-swap embedding from Fig. 4. Activating (pos) and repressing (neg) patterns of NFIA and NEUROD2 are grouped in different regions, while CTCF exists apart from both divergent populations. Colors indicate the fraction of peaks per bin carrying the motif (centered on its genome-wide mean), KCl response averaged over both species, or human accessibility at silence. Contours enclose 25% and 50% of human-up (right) and rhesus-up (top) peaks.

**Extended Data figure 8.**
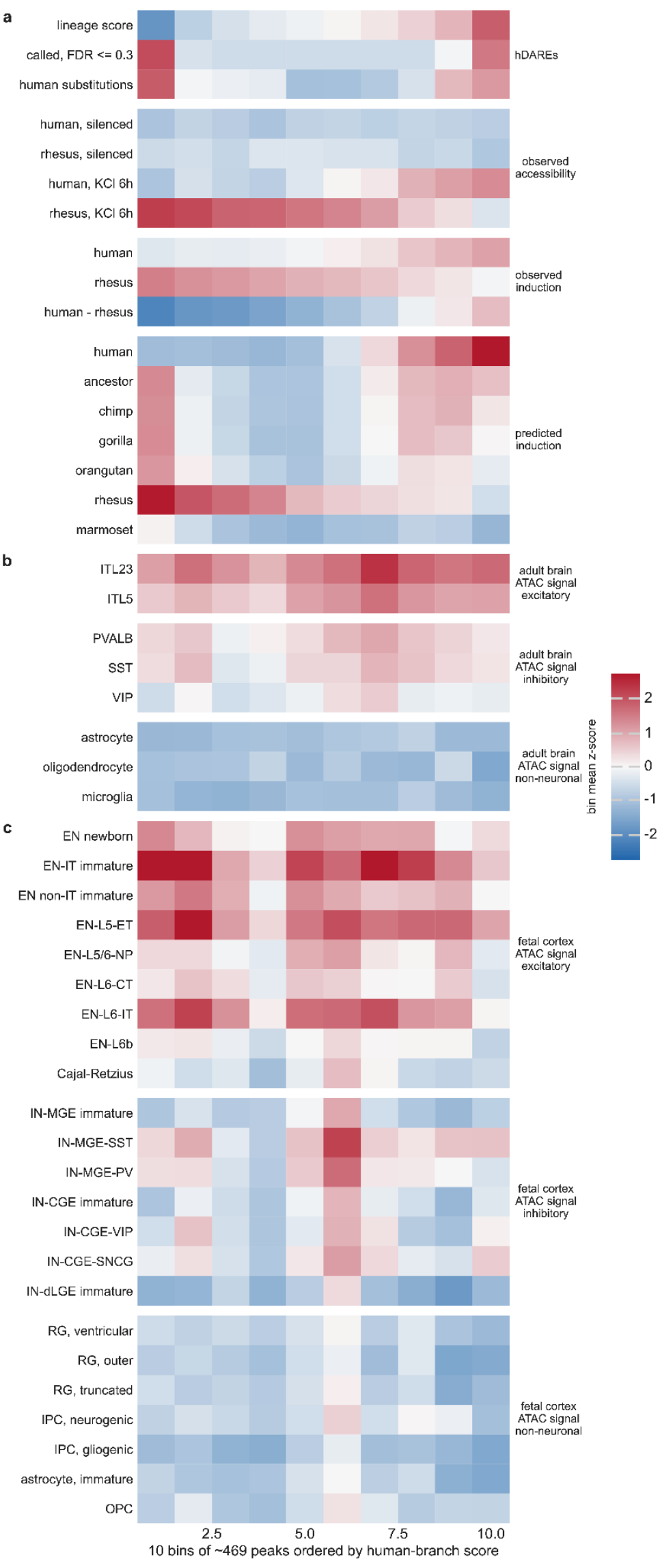
**(related to Figure 5)** a) Peaks with human-biased responses have higher predicted induction in human than the human-chimp ancestor. 4,693 divergent activity-up excitatory neuron peaks (including 778 hDAREs) are ordered by human-branch score in 10 bins. b, c) Accessibility is highest in excitatory neurons in fetal(Wang et al., 2025) and adult(Li et al., 2023) atlases. Colors indicate the bin mean, z-scored across bins within each block (each row for hDAREs).

**Extended Data figure 9.**
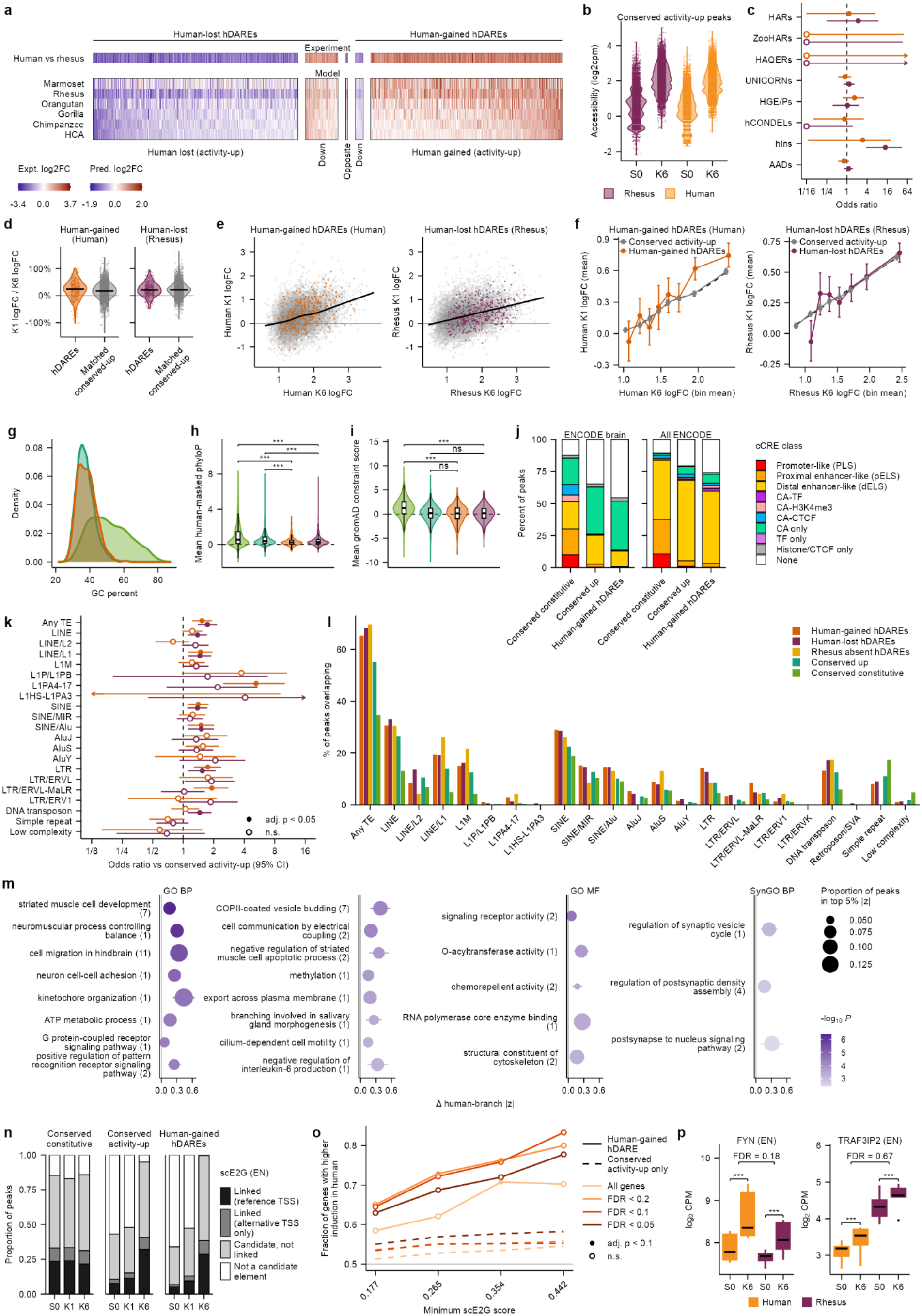
**(related to Figure 5)** a) Heatmap showing hDAREs divided into categories, ordered as in Fig. 5b, with the heatmap indicating experimental or predicted species differences in K6 versus S0 logFC (human activity logFC - other species activity logFC). b) Violin plot showing median accessibility (log2cpm) across pseudobulk samples for each activity condition and species among conserved activity-up peaks. c) Forest plot showing enrichment odds ratios and 95% CIs for the indicated categories of sequence variation for human-gained and human-lost hDAREs versus conserved activity-up peaks. HARs, human accelerated regions merged across several studies (HARs)(Capra et al., 2013; Pollard et al., 2006); zooHARs, Zoonomia-defined human accelerated regions (Keough et al., 2023); HAQERs, human ancestor quickly evolved regions(Mangan et al., 2022), UNICORNs, unannotated intergenic constrained regions (Christmas et al., 2023); HGE/Ps, human-gained enhancers and promoters(Reilly et al., 2015), hCONDELs, indel-sized human-specific deletions in conserved regions (Xue et al., 2023); hIns, human-specific insertions(Kronenberg et al., 2018), AADs, archaic hominin ancestry (admixture and incomplete lineage sorting) deserts(N. K. Schaefer et al., 2021). Fisher’s exact tests: hIns in human-lost hDAREs, adj. p = 0.0017; all others, adj. p >= 0.828. d) Share of the 6-hour response reached by 1 hour (K1/K6 log2FC per peak) for human-gained hDAREs and human-lost hDAREs. Each hDARE set is compared with conserved activity-up peaks in the species where its activity response was measured by sampling the 10 conserved activity-up peaks with the closest K6 log2FC to each hDARE. Medians are shown by black bars: human-gained, 24% (95% CI 20–27%) vs matched conserved activity-up 17% (16–18%); human-lost, 21% (19–24%) vs matched conserved activity-up 22% (21–23%). CIs are from bootstrap resampling of hDAREs with their matched conserved activity-up peaks. e) Scatterplot showing K6 logFC versus K1 logFC for human-gained hDAREs and conserved activity-up peaks (left, measured in human) and human-lost hDAREs and the same conserved activity-up peaks (right, measured in rhesus) with generalized additive model (GAM) fits for the conserved activity-up peaks in each species. K1 residuals were measured from each hDARE peak to the GAM curve in each species to obtain the distribution in Fig. 5d. f) Mean over binned values from (e) showing that human-gained hDAREs in the highest bins are the ones with higher K1 logFC than expected based on K6 logFC. Error bars, 95% CIs of the mean from bootstrap resampling of peaks within each bin (2,000 resamples). g) Distributions of GC percent for each peak set. Wilcoxon rank-sum tests: human-gained hDAREs versus conserved activity-up, adj. p = 0.0040; all other pairs, adj. p < 2.2 × 10⁻¹⁶. h) Violin plot showing the distributions of mean human-masked phyloP scores (computed on the 447-way placental mammal alignment(Kuderna et al., 2024; Sullivan et al., 2023)) for each peak set. Wilcoxon rank-sum tests: human-gained versus conserved activity-up, adj. p = 3.3 × 10⁻¹⁷, and versus conserved constitutive, adj. p = 2.8 × 10⁻²³; human-lost, adj. p = 2.2 × 10⁻⁹ and 1.5 × 10⁻¹⁶. i) Violin plot showing the distributions of mean gnomAD mutational constraint scores(Koenig et al., 2024) for each peak set. Wilcoxon rank-sum tests: both hDARE sets versus conserved activity-up, adj. p = 0.87; versus conserved constitutive, adj. p = 2.0 × 10⁻²⁵ (human-gained) and 1.8 × 10⁻²⁷ (human-lost). j) Stacked barplot showing the percent of peaks in each set whose summit overlapped each of the ENCODE v4 cCRE categories in brain biosamples (left) or across all biosamples (right). Proximal enhancer-like and distal enhancer-like elements are defined by ENCODE based on high H3K27ac(Moore et al., 2026). k) Enrichment of different classes of transposable elements in human-gained and human-lost hDAREs compared to conserved activity-up peaks. Error bars, 95% CIs. LINE/L1, SINE/Alu and LTR elements were enriched in both sets (all adj. p < 0.03). l) Percent of peaks in each category overlapping each class of transposable elements. m) Gene set enrichment using the continuous absolute value of the human lineage z-score for all peaks that were activity-dependent in human or rhesus (Methods), comparing the mean score for peaks linked to genes within each term versus the mean of all peaks (one-sided test). Terms with FDR < 0.05 are shown in each category: GO (gene ontology) BP = biological process, MF = molecular function, CC = cellular component (no terms significant), and SynGO, the synaptic gene database(Koopmans et al., 2019). Dot size is the proportion of peaks in each term in the top 5% of absolute scores, and shading is −log10(p). n = 37,818 peaks. Terms were grouped by semantic similarity, and the most significant term of each group is shown with the number of significant grouped terms in parentheses. n) Stacked barplot showing the proportion of peaks in each set and activity condition that were linked with scE2G to a reference TSS, alternative TSS only, candidate but not linked (met accessibility criterion but not linked to a TSS, Methods), or not a candidate element (did not meet accessibility criterion). o) Fraction of genes linked to human-gained hDAREs with link scores above the scE2G threshold score (0.177 = default threshold, and other values are 1.5x, 2x, 2.5x multiples) that had higher K6 induction in human versus rhesus (among genes with a species difference in K6 induction at the given FDR), with the same metric for genes linked only to conserved activity-up peaks plotted with dashed lines. Filled circles, adj. p < 0.1; open circles, adj. p > 0.1 (Fisher’s exact tests, human-gained hDARE-linked versus conserved activity-up-linked genes, adjusted across the 16 nested comparisons shown by permutation of gene labels, 10,000 permutations). Overall permutation test, p = 0.044. All genes (in order of increasing score threshold): n = 171, 95, 65 and 37 versus 1,802, 1,550, 1,279 and 1,045; FDR < 0.2: n = 83, 48, 38 and 20 versus 800, 676, 562 and 468; FDR < 0.1: n = 62, 36, 29 and 12 versus 625, 535, 440 and 371; FDR < 0.05: n = 54, 32, 25 and 9 versus 505, 434, 364 and 309. p) Boxplot showing gene expression in human and rhesus for scE2G genes linked to hDARE_77. Dreamlet linear mixed model, K6 vs S0 in human and rhesus: FYN, FDR = 1.3 × 10⁻⁷ and 1.6 × 10⁻⁴; TRAF3IP2, FDR = 4.5 × 10⁻⁴ and 2.9 × 10⁻⁴; species difference in K6 response, FDR = 0.18 (FYN) and 0.67 (TRAF3IP2); n = 7 individuals per species. ns, not significant; ***, adj. p or FDR < 0.001 n = 12,124 conserved activity-up and 12,124 (sampled from 35,340 total to match accessibility, Methods) conserved constitutive peaks, 372 human-gained and 398 human-lost peaks except for UNICORNs and AADs in (c), which are defined only on autosomes (11,899 conserved activity-up, 368 human-gained and 397 human-lost autosomal peaks) and in (i) where 10,297 conserved activity-up, 8,833 conserved constitutive, 300 human-gained hDAREs, and 333 human-lost hDAREs with gnomAD scores covering at least half of the peak were retained.

**Extended Data figure 10.**
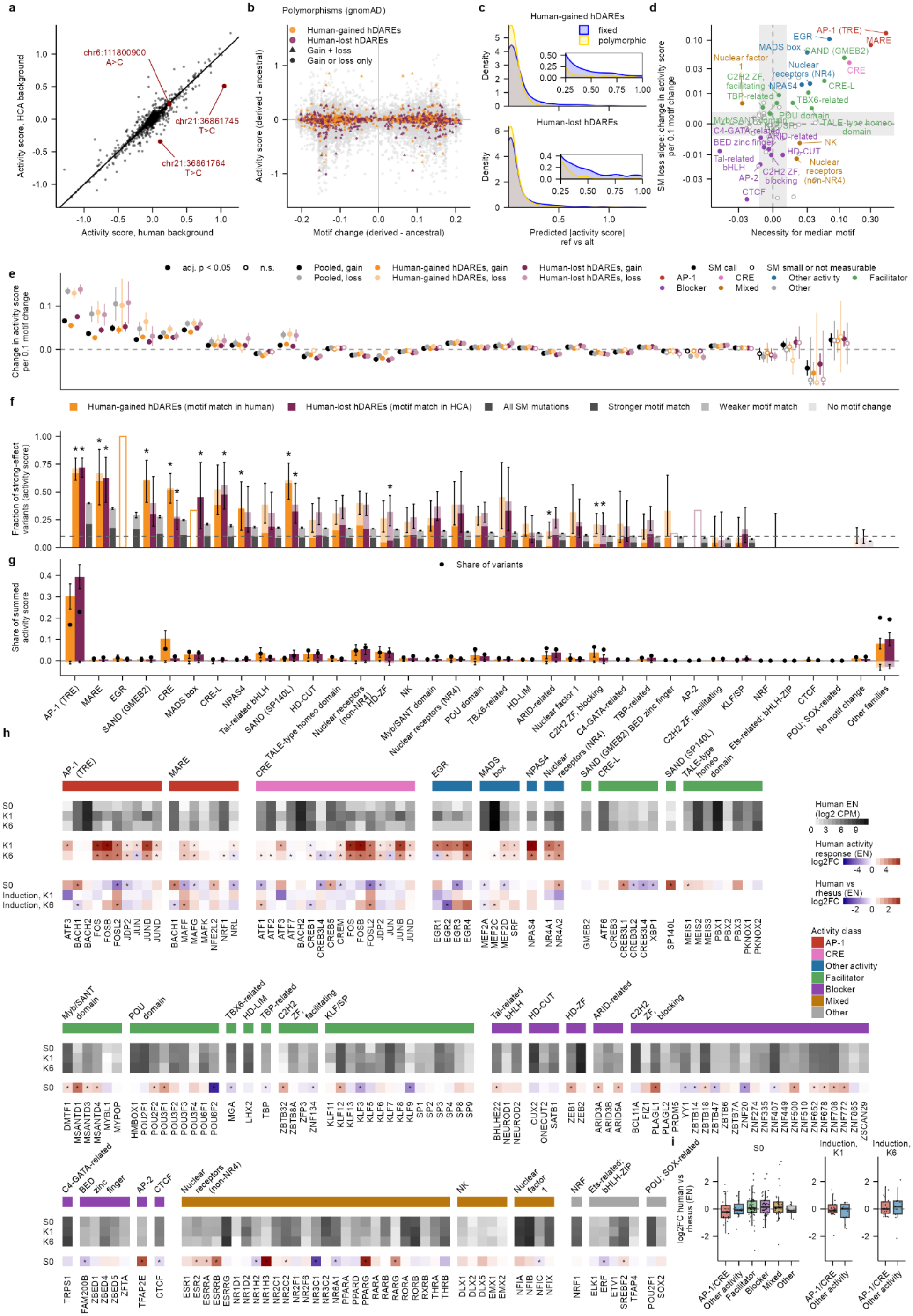
**(related to Figure 6)** a) Scatterplot showing that Borzoi-AR inducibility scores for fixed variants in hDAREs on the human background (hg38) are correlated with those on the HCA background (Spearman ρ = 0.82, p < 2.2 × 10⁻^16^; Pearson r = 0.94, p < 2.2 × 10⁻^16^). Variants in hDARE_77 and hDARE_39 that are discussed and/or validated by luciferase are labeled. n = 2,041 fixed variants scored on both backgrounds. b) Scatterplot showing the change in motif match from the ancestral to the derived human allele against the inducibility score for each polymorphic human variant (minor allele frequency ≥ 0.1 in at least one gnomAD ancestry group and ancestral HCA allele matching one of the segregating human alleles) versus a background of all SM mutations in hDAREs (gray, subsampled to 50,000 points). Mutations may cause both gain and loss of different motifs, which are plotted separately and indicated by triangles when the motif change exceeds the 0.1 threshold in both directions. n = 426 and 492 polymorphisms with a motif change, of 440 and 499 in human-gained and human-lost hDAREs. c) Density plot showing the distribution of predicted inducibility scores (absolute value of logFC for ref vs alt in K6 vs S0) for human-derived fixed variants and common human polymorphic variants (maximum minor allele frequency ≥ 0.25 across gnomAD ancestry groups) in human-gained hDAREs and human-lost hDAREs (insets show strong effect variants from the same distributions). Fixed variants had significantly higher scores than polymorphic variants (one-sided Wilcoxon rank-sum tests, fixed > polymorphic: human-gained, p = 2.1 × 10⁻⁴, n = 1,058 fixed and 299 polymorphic; human-lost, p = 0.0097, n = 1,140 and 357. d) Scatterplot showing necessity (scrambling entire motifs in conserved activity-up peaks as in Fig. 3) versus the SM regression coefficient on hDAREs in the HCA background (expressed as log2FC in inducibility score per 0.1 motif change). Necessity was centred on the median over all motifs and averaged over the motif clusters in each family. Both axes use a pseudolog scale (linear within +/-0.01 on the x-axis and within +/-0.003 on the y-axis, shown by gray bands, and logarithmic elsewhere). The SM coefficient correlated with necessity (Spearman ρ = 0.38, p = 0.0013; Pearson r = 0.73, p = 4.2 × 10^⁻12^). Filled circles indicate families with supported effects (Methods) and colors show the motif class to which they are assigned. n = 67 motif families with a necessity score. e) Gain and loss coefficients for human-gained, human-lost, and both categories combined (“Pooled”) hDAREs for each motif family with a supported effect (Methods) from the SM regression of inducibility score on the HCA background in hDAREs, shown as the change in Borzoi-AR inducibility score per 0.1 motif change. Positive coefficients for both directions mean that gaining the motif raises and losing it lowers the inducibility score. Error bars are 95% CIs from standard errors clustered by peak. CTCF loss CIs (17 peaks) extend beyond the axis (full range: -0.239 to 0.085). f) Barplot showing the fraction of variants with a strong predicted effect (inducibility score exceeding the 90th percentile of SM mutation scores) among those changing a motif of each family above the 0.1 threshold. A variant counts in every family it changes above the threshold. Shading: solid, stronger motif match; pale, weaker. Error bars are 95% binomial CIs; the dashed line is the 10% of SM mutations expected by the cutoff. Bars of a set with fewer than 10 variants of the class are drawn as outlines without CIs. Asterisks, direction of motif change among strong-effect fixed variants differs from all strong SM mutations (exact binomial test, nominal p < 0.05). g) Barplot showing the share of the summed absolute value of the inducibility score in each peak accounted for by fixed variants in each motif family. A variant counts only for the family where it has the highest predicted effect. Shading indicates share in the same versus opposing direction as the summed inducibility score, dots indicate proportion of total fixed variants in each class, and error bars represent 95% t confidence intervals across peaks. N = 186 human-gained and 215 human-lost peaks whose summed |inducibility score| exceeds the strong-effect cutoff. h) Heatmaps showing expression (grayscale, median log2cpm across pseudobulk samples in human ENs), induction in human (log2FC of K1 or K6 versus S0), and species differences (at S0, or in activity induction at K1 or K6) of TFs in different activity classes. Induction and species differences in induction are only shown for activity-dependent TFs since most other TFs have small, nonsignificant changes after activity. Note that some bZIP TFs can bind both TRE and CRE sites as homo- or heterodimers and have multiple motifs in JASPAR; these motifs are assigned by site (Methods) but expression is shown by TF here, so they appear in both categories. *, dreamlet linear mixed model FDR < 0.05 i) Boxplots showing species differences (left to right) at S0, or in activity induction at K1 or K6 by activity class, with each dot representing the log2FC for one TF. No class differed from AP-1/CRE in the magnitude of species differences at S0 or in induction at K1 or K6 (Wilcoxon rank-sum tests on |log2FC|, all adj. p = 0.45), and no group differed from zero (Wilcoxon signed-rank tests, all adj. p >= 0.66); n = 3 genes with motifs in more than one group are not shown. n = 21 AP-1/CRE, 11 other activity, 51 facilitator, 43 blocker, 36 mixed and 6 other TF genes.

**Extended Data figure 11.**
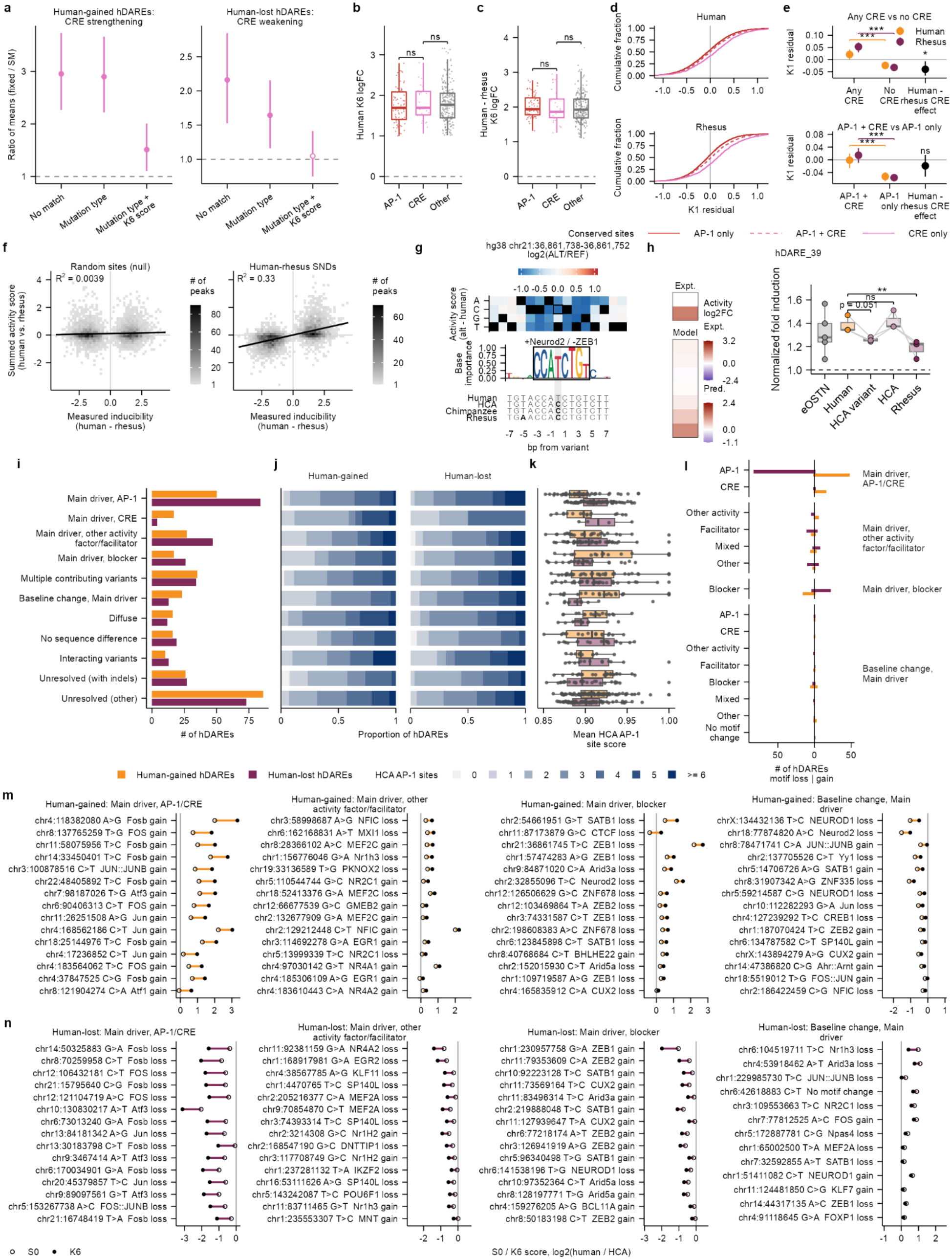
**(related to Figure 6)** a) Ratio of the mean CRE motif change of fixed variants to that of matched SM mutations in human-gained (left) and human-lost (right) hDAREs. CRE motif change is each variant’s largest CRE relative PWM score change in the direction of divergence: strengthening in human-gained hDAREs and weakening in human-lost hDAREs, 0 if no change. Ratios are plotted without matching, matching mutation type, matching mutation type and predicted K6 inducibility score (same values as Fig. 6l). Bars are 95% peak-resampled CIs; closed circles indicate adj. p < 0.05 (corrected across the three matching levels within each hDARE set). Matched control comparison with peak bootstrap as in Fig. 6k. Human-gained at each level: adj. p ≤ 1.5 × 10⁻⁴, ≤ 1.5 × 10⁻⁴ and 0.012; human-lost: adj. p = 6 × 10⁻⁴, 0.0099 and 0.79. b) Boxplots showing K6 versus S0 log2FC from the experimental data for human-gained hDAREs containing fixed variants predicted to have their largest effects on AP-1, CRE, or other motifs. There were no significant differences between hDAREs with CRE gains and the other groups (Wilcoxon rank-sum test, CRE gain versus AP-1 gain, p = 0.55, and versus other routes, p = 0.78). c) Boxplots showing species differences in K6 log2FC for human-gained hDAREs. There were no significant differences between hDAREs with CRE gains and the other groups (two-sided Wilcoxon rank-sum test, p = 0.40 and 0.89). d) Cumulative distribution of K1 residuals in human (top) and rhesus (bottom) for activity-up peaks with conserved identical motif sites for AP-1, CRE, or both. The curves for peaks with CRE motifs are shifted to the right in both species, showing that CRE-containing peaks reach more of their K6 response at K1 than peaks with AP-1 motifs (Wilcoxon rank-sum tests, adj. p in human and rhesus: CRE only versus AP-1 only, 5 x 10⁻¹⁷ and 1 x 10⁻³⁴; CRE only versus AP-1 + CRE, 5 × 10⁻⁷ and 2 x 10⁻¹²; AP-1 + CRE versus AP-1 only, 4 x 10⁻⁷ and 1 x 10⁻¹⁴). n = 7,654 AP-1 only, 2,663 AP-1 + CRE and 797 CRE only peaks. e) Top, peaks with any conserved CRE motif (CRE only or AP-1 + CRE, n = 3,460) versus peaks without a CRE motif (AP-1 only or neither, n = 9,648); bottom, AP-1 + CRE (n = 2,663) versus AP-1 only (n = 7,654) peaks. Colored points show the median K1 residuals in the indicated peak sets, and black points show the species difference in the effect of CRE motifs on response timing (human CRE effect minus rhesus CRE effect), compared in two different ways. Error bars, bootstrapped 95% confidence intervals. For each comparison, the CRE effect is the median K1 residual in the first group minus the median in the second group. Peaks with conserved CRE motifs have larger K1 residuals in both species (brackets, Wilcoxon rank-sum tests within each species). In the first comparison, conserved CRE motifs have a slightly smaller effect on K1 residuals in human than in rhesus (paired peak bootstrap adj. p = 0.028), and in the second, there is no significant difference across species (paired peak bootstrap adj. p = 0.23), suggesting that differences in CRE pathway activation or sensitivity are unlikely to explain larger K1 residuals in human-gained hDAREs. f) Binned density scatterplots showing measured inducibility in experimentally divergent peaks (human K6 vs S0 minus rhesus K6 - S0) versus the sum of Borzoi-AR inducibility scores for all single nucleotide differences (SNDs) between human and rhesus (right) against a null of random sites scored in the same peaks (left). Measured inducibility correlated with summed SND scores (Pearson r = 0.57, 95% CI 0.56–0.59, R² = 0.33, p < 2.2 × 10⁻¹⁶; n = 5,881 peaks containing 161,772 SNDs; same sign in 80% of peaks) but only weakly with random site scores (r = 0.06, 95% CI 0.04–0.09, R² = 0.004, p = 1.5 × 10⁻⁶; same sign in 51% of peaks). Because SNDs were scored individually and indels were not included, this correlation underestimates how well Borzoi-AR predicts the divergence of whole peaks (shown in Fig. 4c). The random-site null indicates that the correlation reflects the identity and position of the observed SNDs rather than general model sensitivity to these peaks. This supports using Borzoi-AR variant inducibility scores to attribute divergence to specific variants. n = 5,881 peaks containing 161,772 human-rhesus SNDs. g) Top, heatmap showing SM inducibility score predictions in human sequence for hg38: chr21:36,861,738-36,861,752. Middle, base importance calculated from SM scores showing gain of NEUROD2 and loss of ZEB1 motif in human. Bottom, sequence alignment. h) Left, Heatmap (same species order as Fig. 5) showing experimental data and model predictions for hDARE_39. Right, Lentiviral luciferase reporter assay normalized fold induction (K6/S0) for hDARE_39 in human, HCA, human with the fixed variant of interest (hg38: chr21:36861745:T->C) and rhesus sequences with the OSTN enhancer (eOSTN)(Ataman et al., 2016) as a positive control. Borzoi-AR correctly predicted that the fixed variant of interest lowered induction by itself (linear mixed model one-sided p = 0.051), but the entire HCA peak sequence was not significantly less inducible than the human sequence, likely due to compensatory effects of another nearby fixed variant in a MEF2/NK site (hg38: chr21:36861764 T>C). Borzoi-AR detected interactions between these two variants since they are outliers when scored separately on the human versus HCA backgrounds (Extended Data Fig. 10a), but likely underestimated them. i) Barplot showing the number of human-gained and human-lost hDAREs falling into each mechanism category defined by Borzoi-AR variant predictions (same as Fig. 6 but including additional categories). j) Stacked barplot showing the number of AP-1 sites in the HCA sequence for hDAREs in each category. Human-gained hDAREs with a CRE main driver (n = 17) do not differ from the other human-gained hDAREs explained by their sum of variants (n = 168) in the number of AP-1 sites in the HCA sequence (median 2, IQR 2–5, vs 3, IQR 2–4; Wilcoxon rank-sum adj.p = 0.81), and neither AP-1 main drivers (adj. p = 0.81, n = 50 versus 135) nor CRE versus AP-1 main drivers (adj. p = 0.81, n = 17 versus 50) differ. In human-lost hDAREs, AP-1 main drivers have more AP-1 sites in the HCA sequence than the other explained peaks (median 4 versus 3, adj. p = 0.0085, n = 84 versus 136), while CRE main drivers do not differ from the other explained peaks (adj. p = 0.40, n = 4 versus 216) or from AP-1 main drivers (adj. p = 0.29, n = 4 versus 84). k) Boxplot showing the mean motif score across all AP-1 sites in the HCA sequence for hDAREs in each category (in hDAREs with at least one above-threshold AP-1 site). In human-gained AP-1 main driver hDAREs, the AP-1 sites in the HCA sequence of those peaks are weaker than those of the other explained peaks (Wilcoxon rank-sum adj. p = 0.014, n = 49 versus 134); in human-lost AP-1 main driver hDAREs, the AP-1 sites in HCA are stronger (adj. p = 0.018, n = 84 versus 133). CRE main drivers do not differ from the other explained peaks in either set (adj. p = 0.47, n = 17 versus 166, and adj. p = 0.62, n = 4 versus 213), or from AP-1 main drivers (adj. p = 0.47, n = 17 versus 49, and adj. p = 0.72, n = 4 versus 84). Adjusted p values are corrected across the three comparisons of each set. l) Barplot splitting the categories from (i) that are based on a single main driver variant based on the motif classes that are gained or lost in the human lineage. m-n) Borzoi-AR S0 and K6 scores for the top variants in each main driver category in human-gained (m) and human-lost (n) hDAREs. Variant scores are on the HCA background, and coordinates are on hg38. Each variant is annotated with the motif on which it has the largest predicted effect. *, p or adj. p < 0.05; **, < 0.01; ***, < 0.001 n = 323 human-gained and 352 human-lost hDAREs (974 and 1,049 fixed variants), and 1,013,403 SM mutations total across both sets.

## Supplementary tables

**Supplementary Table 1:** Metadata for tissue donors and sequencing libraries

**Supplementary Table 2**: Differential gene expression results across all activity conditions, cell types, and species

**Supplementary Table 3**: Differential chromatin accessibility results in ENs in each peak set, hDARE human lineage z-scores and gene links

**Supplementary Table 4**: JASPAR motif clusters, motif families, activity classes, necessity, motif family regression, and cooperativity results

**Supplementary Table 5**: Luciferase construct sequences

**Supplementary Table 6**: Fixed variants in hDAREs

**Supplementary Table 7**: Summary statistics and results of statistical tests for each figure

## Methods

### Human and rhesus macaque primary tissue

#### Collection

De-identified human tissue samples from 7 individual donors were collected with previous patient consent in strict observance of the legal and institutional ethical regulations. Protocols were approved by the Human Gamete, Embryo, and Stem Cell Research Committee (institutional review board) at the University of California, San Francisco. The Primate Center at the University of California, Davis provided brain tissue from 7 rhesus macaque individuals. All animal procedures conformed to the requirements of the Animal Welfare Act, and protocols were approved before implementation by the Institutional Animal Care and Use Committee at the University of California, Davis.

#### Tissue Processing and Preparation

In every experiment, human and rhesus cells were co-cultured and stimulated together in shared interspecies pools, providing internally batch-matched comparisons between species. Metadata describing all donors, experiments, and sequencing libraries are in Supplementary Table 1. Experiment E1 pooled cells from four human and four rhesus individuals, whereas E234 used three human–rhesus donor pairs cultured in separate interspecies pools. For E1, samples were first cryopreserved (Protocols A and B), while for E234, samples were plated without cryopreservation (protocols C and D). Rhesus samples were collected and transported to UCSF in mFresr media with less than 3 hours postmortem interval. Human samples were collected in artificial cerebrospinal fluid (ACSF) and transported to the laboratory in Hibernate media.

For samples that underwent collection and freezing protocol A (3 sets of matched human and rhesus individuals), fresh cortical tissue was dissociated with pre-warmed papain solution (Worthington Biochemical Corporation, LK003153) following the manufacturer protocol with the following modifications: tissue was cut into small chunks (<1 mm^2^) and incubated for 20 minutes (GW15 and E40 samples) or 30 minutes (E65 and GW18 samples) with manual agitation every 10 minutes followed by sequential pipetting through serological, wide bore, and P1000 pipettes, ten times each. Cells were centrifuged at 300g for 5 minutes and plated in progenitor media(Onorati et al., 2016) with Rock inhibitor Y-27632 (MedChem Express HY10583). Culture plates were coated overnight with 0.01% poly-L-ornithine (Millipore Sigma #P4957) at 37⁰ C. Plates were washed three times with water and then coated with 5 ug/ml mouse laminin (Corning cat. 354239) and 1 ug/ml fibronectin (Corning cat. 354008) for at least two hours at 37⁰ C. Cells were grown in culture with the same media for 2-4 weeks before cryopreservation with passages every 1-2 weeks when cells reached confluence. For both passaging and cryopreservation, cells were incubated with accutase for 6 minutes and dissociated into small (<1 mm^2^) clumps. For cryopreservation, confluent cells were frozen in progenitor media with 10% DMSO (rhesus samples) or Bambanker (NIPPON Genetics, BB02)(human samples) in CoolCell (Corning 432000) at -80 and transferred to liquid nitrogen storage within 2 weeks. Cells were thawed rapidly in a 37⁰ C water bath and 1 mL of progenitor media with CEPT(Y. Chen et al., 2021) was added dropwise with a P1000 pipet followed by 3 mL with a serological pipet over approximately 3 minutes. Cells were centrifuged at 300g for 3 minutes, resuspended in progenitor media, and plated on culture plates that were coated with 0.1% PEI (Sigma P3143 diluted in borate buffer, Thermo 28341) for 1 hour, washed three times with water, and coated with growth factor-reduced matrigel (Corning) for at least 15 minutes at 37⁰ C. Cells from each individual were grown separately in progenitor media for 5-7 days (with media changes three times per week) before passaging into the interspecies pool (see below).

For samples that underwent collection and freezing protocol B (1 set of matched human and rhesus individuals), cortical tissue was dissected and frozen in small chunks in progenitor media with 10% DMSO (rhesus sample) or Bambanker (human sample) on the day of collection. Cortical tissue chunks were then thawed in EBSS, centrifuged at 300g for 30s, and the EBSS was aspirated and papain was added and dissociation proceeded as described for fresh samples above. Cells were plated in progenitor media on culture plates that were coated with PEI and matrigel as above and were grown in culture with the same media as for protocol A for 2-4 weeks with passages every 1-2 weeks when cells reached confluence before passaging into the interspecies pool.

#### Plating of interspecies cultures

For the last passage into the interspecies pool, cells from all eight individuals in experiment E1 were dissociated with papain, centrifuged at 300g for 5 minutes, resuspended in progenitor media with CEPT, and counted. Cells were added to the interspecies pool at equal ratios except cells from rhesus R01 and rhesus R02 were added at half of the ratio of the other individuals. Cells were plated in progenitor media with CEPT at 75k/cm^2^ for sequencing on glass coverslips embedded in a 6-well plate (CellVis 6-well plates with 20 mm micro-well #1.5 cover glass, P06-20-1.5-N), 50k/cm^2^ for immunostaining on96-well plates (Cellvis P96-1.5H-N plates), and 30k cells/well on 24-well MEA plates (Axion Biosystems). All plates were coated with PEI as above and 50 μg/ml lam521 (Biolamina) at 4 degrees overnight before plating. To explore including a non primate outgroup, papain-dissociated E16.5 mouse cortical cells were added to experiment E1, maturation timepoint 1 interspecies pools at 100k cells/cm2 but, due to low cell numbers, were not included in downstream analyses and not added to E1 timepoint 2 or to E234. For experiment E234, the collection protocol was adjusted to optimize the recovery of excitatory cortical neurons from the brain. For samples that could be collected on the same day (two pairs of human and rhesus individuals, collection protocol D), cortical tissue was dissociated with papain as above and cells were immediately plated in interspecies pools of one human and one rhesus individual at equal ratios at a total density of 300k/cm^2^ for sequencing on glass coverslips embedded in a 6-well plate and 90k cells/well on 24-well MEA plates coated with PEI and 50 μg/ml lam521 in progenitor media with CEPT. For one pair of human and rhesus individuals that could not be collected on the same day (collection protocol C), cells were plated separately at 200k/cm^2^ on dishes coated with PEI and matrigel and grown for 7-8 days in progenitor media before being passaged as described above into an interspecies pool in equal ratios at a total density of 150k/cm^2^ for sequencing and 45k cells/well on 24-well MEA plates.

Media formulations, plate coating, and tissue culture plates were the same as described in detail above.

#### Long-term culture and maturation

For both experiments, 90% of the media was replaced with progenitor media + CEPT the day after passaging. Depending on cell health and density, 3-4 days after passaging 50% of the media was replaced with Neurobasal N2/B27 media(Bardy et al., 2015) with 8 uM PD0325901, 10 uM SU5402, and 10 uM DAPT (hereafter PSD)(Qi et al., 2017) to promote rapid cell cycle exit. For both experiments, cells were fed with Neurobasal N2/B27 media + PSD media three times per week with 50% media changes for 3 weeks. From the fourth week onwards, cells were fed with Brainphys N2/B27 media(Bardy et al., 2015) with 50% media changes. Cells were maintained in a humidified incubator at 37⁰C/5%CO_2_ with additional humidification from water between the wells (6-well plates, MEA plates) or in the wells around the border (96 well plates). Activity stimulation was performed and cells were collected at an early maturation timepoint (t1, 38-39 days for both experiments) and a late maturation timepoint (t2, 65-66 days for experiment E234 or 91 days for experiment E1).

#### Activity stimulation

For the KCl conditions, cultures were silenced with APV (100μM, Tocris 0106) and CNQX (10μM, MedChem Express HY-15066) to block NMDA and AMPA receptors. At 16-18 hours later, cultures were stimulated with a final concentration of pre-warmed 55 mM potassium chloride (KCl) using KCl depolarization solution (170mM KCl, 10mM HEPES, 1mM MgCl2, 2mM CaCl2 at pH 7.4 and 300 mOsm) as described previously(Malik et al., 2014; Tyssowski et al., 2018) and collected after 0 (silence condition), 1, or 6 hours. For the PTX conditions, 100 μM of picrotoxinin (MedChem Express HY-B1494)(Wu et al., 2016) was added to each well, and cultures were collected after 1 or 6 hours. Immediately before collection, TTX (HelloBio, 1 μM) was added to each well to prevent spontaneous neuronal activity during dissociation.

#### Live cell labeling

For labeling with CellTrace, we prepared stock solution fresh by diluting in DMSO per the manufacturer’s instructions and then diluting this 1:1000 in DMEM/F12 basal media. Freshly dissociated human and rhesus primary cells were incubated with CellTrace Yellow and CellTrace FarRed for 20 minutes in the incubator, spun down, resuspended in progenitor media, counted, and pooled at equal ratios. Media was changed and cells were imaged 24 hours later. For sparse labeling of mature neuronal morphology, 0.5 ug of eGFP plasmid was diluted in 50 ul of Brainphys media with 1 ul of lipofectamine 2000, mixed, and incubated at room temperature in the dark for 25 minutes before mixing and adding to culture media at a 1:20 dilution. Media was changed and cells were imaged 48 hours later.

#### Immunocytochemistry

Cells were fixed in 2% PFA in basal media for 15 minutes at room temperature, washed 3 times with wash buffer (PBS + 0.1% Tween-20), fixed in ice cold 90% MeOH for 10 min, and washed 3 more times. After 30 minutes in blocking solution (5% BSA, 0.3% Triton-X in PBS), cells were incubated with the following primary antibodies diluted in blocking solution at room temperature for 1 hour: goat-SOX9 1:300 (R&D, AF3075), rabbit-NEUROD2 1:500 (Abcam, ab104430), mouse-DLX2 1:200 (Santa Cruz Biotechnology, sc-393879), mouse-KI67 1:500 (BD, 550609), rabbit-FOXG1 1:500 (Abcam, ab196868), mouse-SATB2 1:300 (Abcam, ab51502), sheep-FOS 1:200 (R&D AF7254), rabbit-MAP2 1:100 (Proteintech, 17490-1-AP), chicken-GFAP 1:600 (Abcam, ab4674). The cells were then washed 3 times, incubated with secondary antibodies diluted in blocking solution for 1 hr at room temperature (Life technologies Alexa Fluor/Fluor Plus 1:1000), and washed 3 more times before counterstaining with 1 μg/mL DAPI.

#### Imaging

Images were acquired on an Evos M7000 fluorescent microscope with a 10X objective or Leica SP8 laser scanning confocal microscope with a Fluotar VISIR 25x/0.95 NA objective and pinhole size set to 3 Airy units. Images were processed in ImageJ, which included cropping the field of view and adjustments to brightness and contrast. All images were adjusted uniformly across the field of view and identical settings were applied across species for imaging each antibody combination within an experiment. For sparse neuron labeling, the main image was processed with rolling ball background subtraction (50-pixel radius) and the main image and inset were adjusted separately for brightness and contrast.

#### Multielectrode array recordings

Acquisition. For the maturation timecourse in Extended Data Fig. 1, cells from experiment E3 were plated on a Lumos MEA 24 plate (Axion BioSystems), with 16 electrodes per well, as described above. There were 6 technical replicate wells each of human cells and rhesus cells, and 12 for the interspecies pool. We recorded spontaneous activity on a Maestro Edge system (Axion BioSystems) running AxIS Navigator v2.0.4.21. Plates were held at 37 °C and 5% CO2 throughout, with 10 minutes of equilibration time before the beginning of acquisition. Five minutes of spontaneous activity was sampled at 12.5 kHz with median referencing and filtered with a 200 Hz IIR high-pass filter and a 3 kHz Kaiser-window low-pass filter, with settings held constant across the maturation timecourse.

Pharmacology. Drugs were applied in sequence at the second maturation timepoint of experiment 1 without washout. The sequence was spontaneous recording, then addition of picrotoxinin (50 μM, MedChem Express HY-B1494), APV (100μM, Tocris 0106) and CNQX (10μM, MedChem Express HY-15066), then TTX (HelloBio, 1 μM). The recording period was 5 minutes in each case and began 10 minutes after drug application for picrotoxinin and 5 minutes after application for the other drugs.

Analysis. We processed all recordings analyzed together in one batch in AxIS Navigator v2.0.4.21, using the Neural offline configuration with the following settings. Spikes were detected with the default adaptive threshold-crossing method at 6 standard deviations of each electrode’s noise, counting threshold crossings only (pre-spike window 0.84 ms, post-spike window 2.16 ms, spike-count interval 1 s). To remove artifacts, we used the default well-level coincident event filter. Active electrodes were electrodes with at least 5 spikes/minute.

Single-electrode bursts were detected with the interspike interval (ISI) threshold method, defined as at least 5 spikes separated by no more than 100 ms (default settings). Network bursts were detected with the ISI threshold method, defined as at least 25 spikes separated by no more than 100 ms that involved at least 25% of the electrodes in a well. We set the synchrony window to 20 ms. We set network burst frequency to 0 Hz for wells with no detected network bursts. The resulting spike files and statistics compiler output files were loaded into Matlab using the functions provided by Axion, and the data were analyzed and processed with custom scripts.

### Single nucleus multiome sequencing

#### Preparation of samples

After activity stimulation, a pipet tip was used to detach 2D cultures from the plate in a single layer. Cultures were dissociated into small pieces (approximately 5 mm^2^) by pipetting with a wide bore pipet tip. They were transferred to Eppendorf tubes and the tubes were centrifuged at 300g for 3 minutes before the liquid was removed. Samples were dipped into an isopentane bath on dry ice for 1 minute for flash freezing and stored at -80C.

#### Nuclei isolation for multiome sequencing

To isolate nuclei, we used the 10x Genomics demonstrated protocol *Nuclei Isolation from Embryonic Mouse Brain for Single Cell Multiome ATAC + Gene Expression Sequencing (CG000366 Rev C)* with several modifications. Flash frozen samples were pipetted 10 times with a P1000 wide bore pipet tip, incubated for 4-5 minutes on ice, pipetted 10 times with a regular P1000 pipet tip, and then incubated for 4-5 more minutes on ice in 0.1x lysis buffer. Nuclei were then passed through 70 μm and then 40 μm Scienceware® Flowmi™ cell strainers and washed in wash buffer containing 2% BSA five times. After the final wash, nuclei were resuspended to a target concentration of 8000 nuclei/μL and concentration and viability were determined by Propidium iodide (PI)/HOECHST or Trypan blue staining using a Countess cell counter (Invitrogen Model Countess 3 FL). The quality of the nuclei was further verified by imaging with a high magnification 40x objective, as recommended by 10x Genomics.

#### Library generation and sequencing

To process nuclei and to generate multiome single cell GEX and ATAC libraries, the 10x Genomics provided protocol *(Chromium Next GEM Single Cell Multiome ATAC + Gene Expression User Guide CG000338 Rev F)* was used. The Chromium NEXT GEM Chip J was loaded with nuclei to target recovery of 15,000 nuclei per lane and run on the Chromium X controller. Each lane was loaded with a pool of human and rhesus individuals at one maturation timepoint and activity condition (Supplementary Table 1). The quality of the resulting libraries was assessed using Bioanalyzer High Sensitivity DNA Analysis kits (Agilent) on the 2100 Bioanalyzer, and they were sequenced on the Illumina NovaSeq S4 or Illumina NovaSeqX (10 billion reads per flow cell) platform with the recommended cycle parameters from 10X genomics.

### Analysis of single-cell multiome datasets

#### Reference genomes and read alignment

We used genome assemblies hg38 (human) and rheMac10 (rhesus macaque) that were annotated previously(Mao et al., 2021) using Progressive Cactus(Armstrong et al., 2020) and the Comparative Annotation Toolkit (CAT)(Fiddes et al., 2018) with the human Gencode annotation v33(Frankish et al., 2021) as the source for homology-based annotations. We filtered the annotations as previously described(Nolbrant et al., 2024) using a publicly available pipeline (https://github.com/nkschaefer/litterbox/commit/e81b64c). We assigned cells to their species of origin using CellBouncer (https://github.com/nkschaefer/cellbouncer/commit/4575782)(N. K. Schaefer et al., 2026) and aligned reads to the reference genome for each species using cellranger-arc 2.0.2. Clustering, cell type annotation and pseudotime used these count matrices. We also aligned reads from both species to the inferred genome of the human–rhesus most recent common ancestor built on data from refs. (Kronenberg et al., 2018; Mao et al., 2021) to recover genes lost because of remaining differences between the two species’ annotations. We recovered genes (395 removed by the filtering pipeline and 630 that had zero counts in one species) that had counts in both species on the ancestral genome, were present in the hg38 annotation and were not segmental duplications, defined as genes with at least 50% of the 3′-terminal 1 kb of exonic sequence of their transcripts in hg38 segmental duplications with at least 95% identity (UCSC genomicSuperDups track)(Bailey et al., 2002). The combined count matrix (32,931 genes) was used for differential gene expression and downstream analyses.

#### Demultiplexing of individual identity

Human individuals. Human samples were genotyped on the Illumina Infinium Global Screening Array v3.0 with PsychArray-24 at the Northwest Genomics Center. Data were converted to plink and then to vcf format and lifted to hg38 reference. CellSNP-lite (v1.2.3)(X. Huang & Huang, 2021) followed by Vireo (v0.5.9)(Y. Huang et al., 2019) were used to assign cells to human individuals based on reference-free genotyping using the set of 7.4 million common SNPs from the 1000 genome project provided by CellSNP-lite. Demultiplexing was run separately on each 10X library, the same individuals were identified across libraries based on matching to the individual with the highest similarity and results were manually verified for each library with similarity plots. Finally, individuals in reference libraries for each experiment were aligned to the genotyping vcf to match the separate donors to experimental metadata using custom scripts, and cell barcodes were labeled with the corresponding individual metadata.

Rhesus macaque individuals. To generate whole genome sequencing data from the rhesus individuals, we purified genomic DNA from 3-5 million frozen cells (New England Biolabs, cat. T3010S) and generated libraries using a PCR-free kit (New England Biolabs, cat. E7435L) according to the provided protocol for high sample inputs with 450 bp insert size. Libraries were sequenced on the Illumina NovaSeq S4 platform with the following cycle parameters: 151×12×24×151. Reads were aligned to rheMac10 with nuclear mitochondrial sequences masked using minimap2 v2.17 with the short-read preset (-x sr), and duplicates were marked with samtools v1.21. Variants were called jointly across the seven donors with freeBayes v1.3.6(Garrison & Marth, 2012) (--use-best-n-alleles 4, --min-alternate-count 4). We filtered variants with a minimum variant quality of 50 and donor-specific depth limits, with a lower limit of 5 reads and an upper limit at the 99.5th percentile of each donor’s depth distribution. Using bcftools v1.21, we then retained biallelic single nucleotide variants with variant quality ≥ 100 and genotypes missing in fewer than half of the donors, resulting in 17,991,998 variants. We used Cellbouncer’s demux_vcf program(N. K. Schaefer et al., 2026) to assign the nuclei in each library to individuals based on the alleles in their snRNA-seq reads. For each library, we restricted the possible identities to the two to four rhesus donors in the culture pool and their pairwise doublets, applied no additional variant quality filter (-q 0), and otherwise used default parameters.

#### Quality control, integration, and annotation of snRNA-seq data

Single cell data analysis was performed in Seurat v5.1.0(Hao et al., 2024). We processed 34 libraries: 33 from the five activity conditions (S0, K1, K6, P1 and P6) and one that received neither activity blockers nor stimulation (baseline, B). We retained nuclei with more than 500 detected genes, more than 1,000 UMIs and less than 20% mitochondrial reads. Counts were log-normalized (scale factor 10,000) and the top 2,000 most variable genes were used for scaling and principal component analysis (PCA). Each combination of library and species was kept as a separate layer. We integrated these layers across species, experiments, and activity conditions with reciprocal PCA (RPCA; IntegrateLayers, k.anchor = 10). We built a shared nearest-neighbor graph from the first 30 integrated RPCA dimensions, clustered it with the Louvain algorithm (resolution 0.4), and computed a UMAP embedding from the same dimensions. We annotated clusters using canonical marker genes shown in Figure 1. We removed two clusters identified as doublets that had co-expression of markers from distinct lineages and one low-quality cluster with low UMI and gene counts. We then reran normalization, variable gene selection, scaling, PCA, RPCA integration, neighbor graph construction and UMAP on the remaining nuclei. Final clustering at resolution 0.5 gave 22 clusters (Extended Data Fig. 2a), which we combined into cell types based on marker gene expression and reference mapping. After clustering, we removed nuclei that were identified as doublets or left unassigned to an individual in the individual demultiplexing. We also removed the baseline library without activity blockers or stimulation (6,152 nuclei) from downstream analysis. The final dataset had 197,204 nuclei: 78,679 human nuclei from 7 individuals and 118,525 rhesus nuclei from 7 individuals, across 33 libraries, 2 experiments and 2 maturation time points. In the combined count matrix (32,931 genes, excluding genes that had 0 counts in one or both species), median UMIs per nucleus were 6,688 (human) and 5,462 (rhesus), and median detected genes were 2,751 and 2,428.

#### Reference mapping

Reference atlas. We used a single-nucleus multiome atlas of the developing and postnatal human neocortex as a reference (Wang et al. 2025). Starting from the RNA counts, we split the data by source dataset and processed it with Seurat v5.1.0 (Hao et al., 2024). We log-normalized counts (NormalizeData), selected variable genes (FindVariableFeatures), scaled the data while regressing out the difference between the S-phase and G2M-phase cell-cycle scores (ScaleData, vars.to.regress = ’CC.Difference’), and ran PCA. All of these steps used default settings except as noted. We integrated the source datasets with reciprocal PCA (IntegrateLayers, method = RPCAIntegration). We computed a UMAP from dimensions 1–30 of the integrated embedding and kept the UMAP model so that query cells could be projected onto it. We used the reference cell type annotations and donor age groups from the reference metadata, except that we split the second trimester into early (77–98 post-conception days) and late (112–147 post-conception days) stages. To define marker genes for each reference cell type, we ran FindAllMarkers with both positive and negative markers (only.pos = FALSE, Wilcoxon rank-sum test) and kept the 50 genes with the smallest adjusted p values for each cell type. We mapped three query datasets to this reference: 1) this dataset (human nuclei snRNA-seq), 2) cells from the Human Neural Organoid Cell Atlas (HNOCA)(He et al., 2024) whose regional annotation was dorsal or ventral telencephalon and excluding cells in level-4 classes choroid plexus, neural crest derivatives, pluripotent stem cells, EC and MC. We then randomly sampled 200,000 of the remaining cells, took the length-normalized counts provided with the atlas and log-normalized them. 3) NGN2-induced iNeurons(Shan et al., 2024) (GEO GSE244370) at the day 28 timepoint (3,738 cells). For each query dataset, we found transfer anchors between the query and the reference PCA (FindTransferAnchors, normalization.method = ’LogNormalize’, reference.reduction = ’pca’, dims = 1:30) with Seurat. With these anchors, TransferData predicted each cell’s reference cell type, subclass and developmental stage, using dimensions 1–30. Each prediction came with a prediction score for every reference class: the sum of the anchor weights linking the cell to reference cells of that class, ranging from 0 to 1.

We defined the mapping score as the maximum prediction score across reference cell types and assigned each cell to the reference type with the highest mapping score. We transferred post-conception age as a continuous value in the same way. We projected query cells onto the reference UMAP with MapQuery (reference.reduction = ’pca’, reduction.model = ’umap’). We plotted the distribution of mapping scores across all cells of each query dataset. We also plotted it separately for the cells each dataset’s own annotation classified as excitatory neurons: EN in this dataset, dorsal telencephalic NT-VGLUT neurons in HNOCA, and all clusters except the immature cluster in the iNeurons. To compare expression profiles with the reference, we averaged normalized expression (in non-log space; AverageExpression) for each predicted cell type in the query and each cell type in the reference. For each query–reference pair, we computed the Pearson correlation across the reference type’s marker genes detected in both datasets. We excluded OPC, immature and mature oligodendrocyte, vascular, microglia and unknown types. We set correlations to missing for query predicted types with 100 or fewer cells.

#### Gene module scores

Module scores. We calculated gene module scores for every cell from log-normalized expression with AddModuleScore in Seurat v5.3.0 (default settings). AddModuleScore bins all genes into 24 bins by average expression across the dataset. For each gene in a set, it draws 100 control genes from the same bin, and scores each cell as the mean expression of the set’s genes minus the mean expression of the control genes. A score above zero therefore indicates higher expression of the set than of control genes with similar average expression. To compare metabolic state and cellular stress across query datasets, we scored glycolysis and the response to endoplasmic reticulum stress in each dataset separately with gene sets from MSigDB: HALLMARK_GLYCOLYSIS (200 genes) and GOBP_RESPONSE_TO_ENDOPLASMIC_RETICULUM_STRESS (268 genes). Missing genes (at most 11 per gene set in any dataset) were omitted from the scores. To visualize the transcriptional response to neuronal activity, we calculated an activity module score from six ERGs (NR4A1, NR4A2, NR4A3, FOS, JUNB, and FOSL2), with human and rhesus macaque cells from all conditions scored together.

#### Monocle pseudotime

We inferred maturation trajectories separately for EN, IN (IN-local-imm and IN-local clusters), and Astro (RG, IPC-glia, and Astro clusters) lineages using Monocle 3 (v1.4.26). Each trajectory was fit jointly on human and rhesus nuclei from the integrated UMAP embedding. For each lineage, nuclei were subset from the full dataset and converted to a Monocle cell_data_set with SeuratWrappers (v0.4.0). Nuclei were clustered on this embedding (cluster_cells, Leiden algorithm, default parameters). A principal graph was then fit across all partitions (learn_graph, use_partition = FALSE) with the root node chosen manually based on distance from progenitor clusters and known maturation genes. In pseudobulk differential expression and accessibility models for EN, IN-local, and Astro, each nucleus’s pseudotime was included as a standardized fixed-effect covariate to account for differences in maturation state within cell types. To test whether expression of activity-responsive TFs changes differently with EN maturation in human and rhesus, we modeled raw RNA counts in single EN nuclei from the S0, K1, and K6 conditions as a function of pseudotime. We restricted the analysis to the pseudotime range covered by both species, defined as the overlap between the central 95% of human and rhesus EN nuclei (2.5th to 97.5th percentiles within each species; shared range, 5.21–17.55) and scaled pseudotime across the retained nuclei. For each gene, we fitted a negative binomial generalized linear mixed model with a log link and quadratic mean–variance relationship (family nbinom2) using glmmTMB v1.1.15.2 with the following formula:

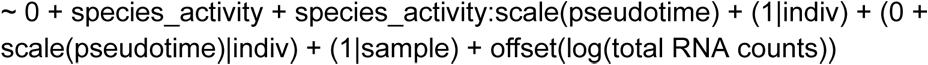

where species_activity is a grouping variable with levels for all six combinations of species and activity condition, indiv refers to individual of origin, sample refers to each combination of individual, experiment and activity condition. We included a random intercept for each sample (each individual in each condition) to account for variation between individuals in their response to each condition, because nuclei from the same sample are not independent. We calculated the species difference in pseudotime slope in each condition as Human slope − Rhesus slope, with standard errors derived from the covariance matrix of the fixed effects, and tested it with a two-sided Wald z-test, performing BH correction across the 10 tested TFs. Slope differences and standard errors were divided by ln(2) to report them as log2 fold changes per standard deviation of pseudotime, and 95% confidence intervals were calculated as the estimate ± 1.96 standard errors.

#### Peak calling and consensus peak set

We called peaks using MACS2(Gaspar, 2018) from within Signac(Stuart et al., 2021) using default arguments with the addition of the --call-summits flag and using the group.by parameter to obtain peak sets for each cell type (EN, IN-local, Astro, IN-MGE, IN-CGE, RG) in human and rhesus. We used CrossPeak(Nolbrant et al., 2024) v1.0.0 (https://github.com/jenellewallace/CrossPeak) to generate cross-species consensus peak sets on all standard chromosomes excluding chrM and chrY with the following parameters: summit_half_width = 5, peak_half_width = 250, indel_tol = 5, overlap_tol = 350, summit_half_width_rd2 = 25, indel_low = 5; indel_med = 50; indel_high = 450 and using the inferred ancestral genome for the most recent common ancestor between human and rhesus (**Reference genomes**). We excluded peaks from both species that overlapped blacklisted regions in either species. For human, we used the blacklist “blacklist_hg38_unified” included in the Signac package. For rhesus, we created a blacklist of genomic regions on rheMac10 as previously described (Nolbrant et al., 2024) using a publicly available tool (https://github.com/nkschaefer/numty-dumpty/commit/58c26af). The resulting peak set contained 492,825 consensus peaks with orthologous sequence in both human and rhesus, 6,860 human peaks that could not be confidently lifted over to rhesus, and 8,041 rhesus peaks that could not be confidently lifted over to human (because the peak failed liftover or contained a large indel). Overall, CrossPeak retained 96.4% and 94.0% of the original human and rhesus peaks, respectively.

#### Quality control of snATAC-seq data

We analyzed chromatin accessibility in the cell types used for peak calling with Signac v1.13.9003. We calculated quality metrics for each nucleus using the peak set of its own species before consensus peaks were built. We retained nuclei that passed all RNA quality filters and had TSS enrichment > 2 (Signac function TSSEnrichment()) and more than 1,000 fragments in peaks. Of the 158,634 nuclei of these cell types in the final snRNA-seq dataset, 116,188 (73.2%) were retained for accessibility analysis: 51,674 of 70,991 human nuclei and 64,514 of 87,643 rhesus nuclei. We then generated peak-by-nucleus count matrices with the Signac function FeatureMatrix(), in which each entry is the number of unique (deduplicated) ATAC fragments from a nucleus that overlap a peak.

### Differential gene expression and differential accessibility analysis

To explore major sources of variation in the data, we used variancePartition(Hoffman & Schadt, 2016) v1.36.3. We used dreamlet v1.7.1 for differential gene expression and chromatin accessibility analysis.(Hoffman et al., 2026; Hoffman & Roussos, 2021) We created a linear mixed model for gene expression or accessibility for each cell type across species with the following formula:

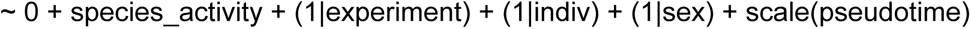

where experiment refers to experimental batch, indiv refers to individual of origin, sex refers to the sex of each individual, scale(pseudotime) is scaled per-cell Monocle3 pseudotime values, and species_activity is a grouping variable with levels for all combinations of species and activity conditions which allows us to construct straightforward contrasts to model the interaction of species and activity condition. The gene expression models for IN-MGE and RG used the same formula without the pseudotime term. For genes whose EN, IN-local, or Astro gene expression model could not be fitted with the full formula, we refitted the model without the random effect (experiment, individual, or sex) that explained the smallest fraction of variance for that gene (111 genes in EN, 130 in IN-local, and 177 in Astro). We excluded a gene from the affected cell types if the refit failed in any of them or if different random effects would have been removed in different cell types (13 genes in EN, 18 in IN-local, and 30 in Astro). FDRs for refitted genes were taken from the corresponding refitted model. For differential gene expression we used the following parameters in processAssays(): min.count=5, min.cells=5, min.prop=0.25, and for differential accessibility we used: min.count=2, min.cells=5, min.prop=0.1.

We used the following contrasts from these cross-species models (examples for KCl 6 hours but similar contrasts can be constructed for all activity conditions):

HRSilence (difference in human and rhesus in silence condition): Human silence -Rhesus silence

HumanK6 (human response to KCl 6 hour condition): Human KCl6 -Human silence

RhesusK6 (rhesus response to KCl 6 hour condition): Rhesus KCl6 - Rhesus silence

SpeciesK6 (species difference in activity response in the KCl 6 hour condition): (Human KCl6 - Human silence) - (Rhesus KCl6 - Rhesus silence)

Because a subset of peaks did not have coordinates in one of the species due to failed liftover in the CrossPeak pipeline, we also created species-only models for each cell type in each species separately using the following formula:

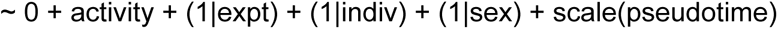

We used the following parameters in processAssays(): min.count=2, min.cells=5, min.prop=0.2. For these peaks, we used the values for HumanK6 or RhesusK6 from these models and treated the cross-species contrasts as missing.

To investigate questions about cell type specificity, we also created cross-cell type models for the human gene expression and accessibility data to directly compare cell types across conditions. The gene expression model included five cell types (EN, IN-local, IN-MGE, RG, and Astro), and the accessibility model included the three main cell types (EN, IN-local, and Astro). We included in each model all genes or peaks that met filtering criteria in the cross-species models for any of its cell types and turned off the default count filtering method in processAssays() by using parameters min.count=0, min.cells=5, min.prop=0. We used the following formula:

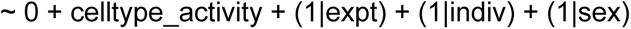

where celltype_activity is a grouping variable with levels for all combinations of cell type and activity conditions which allows us to construct straightforward contrasts to model the interaction of cell type and activity condition. We used the following contrasts from these cross-cell type models (examples for EN and IN at KCl 6 hours but similar contrasts can be constructed for all combinations of cell types and activity conditions):

ENvsIN_S0 (difference between EN and IN in silence condition): Human EN silence - Human IN silence

CelltypeK6_ENvsIN (cell type difference in activity response in the KCl 6 hour condition): (Human EN KCl6 - Human EN silence) - (Human IN KCl6 - Human IN silence)

For all differential gene expression and gene set enrichment analysis, we excluded ribosomal genes from the analysis by removing all genes included in GO terms including “ribosom”.

Reported results are from the cross-species models unless specifically stated otherwise. For gene expression, FDR was calculated across five cell types (EN, IN-local, Astro, IN-MGE, RG) after removing ribosomal genes and for differential accessibility it was calculated across three cell types (EN, IN-local, Astro).

#### Comparison of PTX and KCl responses

For each cell type and time point, we compared gene logFCs for PTX vs silence and KCl vs silence across genes with FDR < 0.05 in either contrast. Because both logFCs carry estimation error, we fit a line through the origin by Deming regression rather than ordinary least squares, with the ratio of error variances set to the median squared standard error of the PTX logFCs divided by that of the KCl logFCs. We obtained standard errors as each logFC divided by its standardized test statistic from dreamlet. For each gene, we defined its departure from the fitted line as logFC_PTX − b × logFC_KCl, where b is the fitted slope, with standard error √(SE_PTX² + b² × SE_KCl²). We classified genes as upregulated or downregulated by the sign of the mean of the two logFCs. We then compared the median absolute departure and the median absolute departure divided by its standard error between downregulated and upregulated genes, as a ratio of medians.

#### Time course of accessibility at KCl-responsive peaks

For the heatmaps in Extended Data Fig. 4e, we plotted Tn5 insertions around the summits of consensus peaks that responded to KCl in human ENs (FDR < 0.01 for HumanK1 or HumanK6). For each condition, we pooled all human EN nuclei and counted both ends of each fragment as insertions, using fragments with both ends within 1,500 bp of a summit. We summed insertions in 20-bp bins within ±500 bp of the summit and divided by the total number of fragments from the EN nuclei in that condition, expressed as insertions per million fragments. We classified peaks as opening (logFC_HumanK6 > 0) or closing (logFC_HumanK6 < 0), and as early if logFC_HumanK1 / logFC_HumanK6 was > 0.5 (more than half of the 6-hour change was present at 1 hour) or late otherwise.

### Peak sets

Experimentally divergent peaks were defined with the following filters based on the dreamlet contrasts described above with the dreamlet false discovery rate calculated across all cell types in the model (EN, IN_local, and Astro):

Consensus peaks: ((fdr_HumanK6 < 0.05 and abs(logFC_HumanK6) > 1) or (fdr_RhesusK6 < 0.05 and abs(logFC_RhesusK6)> 1)) and (fdr_SpeciesK6 < 0.2)

Human peaks with no rhesus ortholog: fdr_HumanK6 < 0.05 and abs(logFC_HumanK6) > 1

Rhesus peaks with no human ortholog: fdr_RhesusK6 < 0.05 and abs(logFC_RhesusK6) > 1

Conserved activity up peaks were defined as follows for consensus peaks: (fdr_HumanK6 < 0.05 and logFC_HumanK6 > 0 and fdr_RhesusK6 < 0.05 and logFC_RhesusK6 > 0) and (fdr_SpeciesK6 > 0.2) and maximum absolute logFC for HumanK6 OR RhesusK6 > 1

Conserved constitutive peaks were defined as follows for consensus peaks: fdr_humanK6 > 0.1 and fdr_RhesusK6 > 0.1 and abs(logFC_HumanK6) < 0.5 and abs(logFC_RhesusK6) < 0.5 and fdr_HRSilence > 0.2 and fdr_HRK6 > 0.2 and abs(logFC_HRSilence) < 0.5 and abs(logFC_HRK6) < 0.5

All peak sets were further filtered for maximum accessibility across silence and KCl 6 hour conditions > 0.9 log2cpm (median normalized accessibility across pseudobulk samples). Experimentally divergent peaks were required to exceed this threshold in a species with a significant KCl 6 h response, or in the only species where the peak was called. Conserved and constitutive peaks were required to exceed the threshold in either species.

hDAREs were subsetted from the set of experimentally divergent peaks based on additional criteria (see below in **Human lineage scoring and hDARE definitions)**

We sampled conserved constitutive peaks 1:1 to conserved activity-up peaks within quantile bins of human EN K6 accessibility (12,124 of 35,340 peaks, sampled without replacement). This accessibility-matched set was used in all figure panels and comparisons.

### Gene set enrichment analysis

#### Databases

We tested biological process (BP), molecular function (MF), and cellular component (CC) terms from GO (GO.db/org.Hs.eg.db v3.20.0, Sept. 2024) and SynGO v1.3 BP and CC terms (Koopmans et al., 2019). For display, we clustered significant gene sets by semantic similarity (Rel similarity, complete linkage on 1 − similarity, and a tree cut at 0.7) with rrvgo v1.18.0(Sayols, 2023), separately for each ontology and direction of effect. Each cluster is represented by its term with the lowest p value.

#### Genes

For gene set enrichment analysis for activity-regulated genes, we used zenith v1.8.0, which calculates enrichment based on the full spectrum of test statistics from dreamlet analysis. We used zenith_gsa() with default settings. We plotted the effect size (delta, the difference in mean test statistic between genes in the set and all other genes). For enrichment analysis of genes changing along pseudotime, for each gene, we fit a quasipoisson regression to raw counts from single cells using the monocle3 function fit_models() with default settings (expression_family = "quasipoisson"): counts ∼ pseudotime + individual + activity condition, with the log of each cell’s size factor as an offset to account for differences in sequencing depth. Because this model treats cells as independent observations, we used the test statistics only for gene set enrichment and did not assess the significance of individual genes. We applied zenithPR_gsa() to the pseudotime test statistics with the settings described above, except that we used ranks (use.ranks = TRUE) because the test statistics were heavy-tailed. We plotted the effect size as the area under the receiver operating characteristic curve, the probability that a gene in the set has a higher test statistic than a gene outside the set.

#### Peaks

Gene-level test. We assigned peaks to genes with the default GREAT(McLean et al., 2010) basal-plus-extension rule, using rGREAT v2.8.0(Gu & Hübschmann, 2023) and the GREAT v4 gene set with gene symbols updated to match our annotation through Ensembl IDs. We compared five EN foreground sets against conserved activity-up peaks: experimental human-up and experimental rhesus-up divergent peaks, human-gained hDAREs, human-lost hDAREs, and activity-up hDAREs (human-gained plus human-lost). Foreground genes were genes linked to at least one foreground peak, and the background included genes linked to foreground peaks and genes linked to conserved activity-up peaks. We tested for over-representation of foreground genes with a one-sided Fisher’s exact test. We tested GO BP, MF, and CC terms with at least 10 genes among the foreground and background genes, and adjusted p values with the Benjamini–Hochberg method across all terms tested within each comparison.

Peak-level test. To test whether peaks linked to particular gene sets changed in predicted inducibility on the human lineage while controlling for the number of peaks linked to each gene, we used a competitive test with the peak as the unit. We used EN peaks that were activity-up in either human or rhesus and required K6 vs S0 fdr < 0.05 and logFC > 1 in that species, with accessibility > 0.9. We scored each peak with the absolute value of its human-branch z-score (see **Human lineage scoring and hDARE definitions**). We linked peaks to genes with the same GREAT rule and kept only links to EN-expressed genes. We converted z-scores to rank-based normal scores (van der Waerden scores, qnorm((rank − 0.5)/n)) to limit the influence of extreme values on set means. For each gene set, we compared the mean score of its linked peaks with the mean of all peaks. A peak linked to several genes in the same set counted once. We calculated the null standard error exactly for a set of the same size sampled without replacement from all peaks, and computed one-sided p values from the normal approximation with a peak shuffle calibration check. We kept gene sets with 10–1,000 linked EN genes and treated each collection as a separate multiple-testing family, with Benjamini–Hochberg adjustment within each.

### Cross-atlas coverage at stimulus-dependent elements

An atlas built without a stimulus samples only the resting state, so it misses elements that are closed at rest and open on activity. We compared coverage at three blocks of 8,331 excitatory-neuron peaks each: an inducible set that starts closed and opens on KCl, a control that starts closed and stays closed, and a positive control called in every external atlas drawn. Blocks were drawn over +/- 500bp around the summit in 10bp bins and collapsed to 208 bands of 40. The inducible peaks are the bottom quartile of silenced accessibility with fdr_HumanK6 < 0.05 and logFC_HumanK6 > 0. The control adds |z| < 1, because the FDR tests one tail, and is matched to the inducible set’s resting profile in 20 strata. Columns are our silenced and KCl 6h coverage, Wang et al.’s late second trimester(Wang et al., 2025), and CATlas adult excitatory neurons(Li et al., 2023), normalized by S3norm(Xiang et al., 2020) so they are comparable.

### Sequence-to-activity model fine-tuning

BAMs were pseudo-bulked and split into 36 datasets: 2 assays, 3 conditions, 3 cell types, and 2 pseudotime bins. These were converted to bigWigs using deepTools(Ramírez et al., 2016) bamCoverage --minMappingQuality 30 --normalizeUsing RPGC --ignoreForNormalization chrX chrY chrM --effectiveGenomeSize 2913022398 --exactScaling. Sequences and coverage were stored as chunked HDF5 matrices. We fine-tuned Flashzoi(Hingerl et al., 2025), a Borzoi(Linder et al., 2023) variant, from its replicate-0 weights in borzoi-pytorch 0.4.3 (https://github.com/johahi/borzoi-pytorch). We re-used Borzoi’s training folds, replaced the output head with a randomly initialized 36-channel Conv1D layer, and allowed the trunk’s weights to update. Targets were scaled as in AlphaGenome(Avsec et al., 2026). Tuning used reverse-complement augmentation and 5 bp stochastic shifts. We optimized with AdamW at default betas, minimizing Borzoi’s Poisson-multinomial loss with the positional term weighted 8 rather than 5. Training ran under PyTorch Lightning over 16 H200 GPUs at batch size 8 per device (128 effective). The learning rate was constant at 8 x 10^-4 (16 x 5 x 10^-5), with bf16 mixed precision, gradients clipped at 1.0 and at most 50 epochs. Early stopping used validation PCC with patience 10 and minimum improvement 0.001.

### OSTN enhancer and reporter assay *in silico* validation

We made all 1,536 single-nucleotide substitutions in the 512bp window centered on the 84bp enhancer (Ataman et al.; chr3:191,198,578-191,198,662, window chr3:191,198,364-191,198,876) and scored each as predicted OSTN RNA over its exons, KCl 6h minus silence. Each position’s effect was the absolute mean over its three alternates, divided by that model’s mean effect over the flanking bases, 214bp either side of the enhancer. Stock Flashzoi was scored identically on the 12 plus-strand brain RNA tracks in its training set, which contains no stimulated condition. The 30 bases of the three 10bp MEF2-response elements (MREs) were compared with the 428 flanking bases as per-position means by one-sided Mann-Whitney U test. The 54 enhancer bases outside an MRE are in neither set, and positions within an MRE are not independent, so the test’s p-value is descriptive. MEF2 motifs were called against JASPAR 2026 at p < 1e-4 with memesuite-lite’s FIMO (Schreiber; github.com/jmschrei/memesuite-lite). Reporter measurements(Ataman et al., 2016) are log2 KCl induction over wild type, and constructs were scored on the same quantity. Substitution constructs were predicted as the sum of their per-position effects. Deletions were predicted by replacing the span with a dinucleotide shuffle (median over 10 shuffles, then over six runs). Predictions and measurements were compared within construct category (n = 6 3g mutations, 13 deletions) by two-sided Pearson and Spearman correlation.

### External validation datasets

Each dataset was scored on its cell type’s track as the predicted silence to KCl 6h change. Malik et al. enhancers(Malik et al., 2014) (cultured mouse cortical neurons, H3K27ac, 2h) were lifted from mm9 to mm10 and scored on mouse sequence over 500 bp windows, keeping the 9,639 also mapping to hg38. For Boulting et al.(Boulting et al., 2021) (human iPSC-derived GABAergic neurons, ATAC, 2h) we built 500 bp consensus peaks by iterative overlap(Corces et al., 2018) and called differential accessibility with DESeq2(Love et al., 2014) at FDR 0.1; the rest were constitutive. For Sanchez-Priego et al.(Sanchez-Priego et al., 2022) (human PSC-derived glutamatergic and GABAergic neurons, RNA, 45 min and 4h) we summed predicted RNA coverage over GENCODE v49 protein-coding gene bodies, and compared genes induced at 45 min against those induced only at 4h by our 6h minus 1h predicted response. We computed auROC for the contrasts the studies share.

### Motif set

For all analyses, we used JASPAR 2026 CORE vertebrate non-redundant PWMs(Ovek Baydar et al., 2026) and retained TFs with log2CPM > 1 in human excitatory neurons. For heterodimers, the lowest-expressed monomer must exceed this threshold. To reduce redundancy in plots, we clustered PWMs based on their matching positions (phi) in 5bp bins across 50k ENCODE cCREs. Within each TF family we clustered by complete linkage on 1 - phi and cut at 0.30, giving 335 clusters (Supplementary Table 4). Each cluster is labeled by its highest expressed member. Analyses using de novo motif discovery apply the same convention: each MoDISco pattern is matched to JASPAR by TOMTOM, assigned to the cluster of its best match, and labeled with that cluster’s highest expressed member.

### Necessity, sufficiency, and cooperativity

Perturbations follow BPNet’s in silico ablation and marginalization designs(Avsec et al., 2021). For necessity, each instance in conserved-active peaks was dinucleotide-shuffled in place three times (median effect, sign-reversed) and effects were averaged per peak, then across peaks. For sufficiency, each consensus was inserted into 100 dinucleotide shuffles of one hg38 window. Necessity and sufficiency were compared across 310 clusters by two-sided Spearman correlation. For cooperativity, the FOS consensus (MA0476.2) was inserted at a background’s center. Each partner was inserted at edge-to-edge offsets of -300 to +300 bp in 10 bp steps, negative offsets upstream. We predicted the pair and each motif alone as log2 fold changes against background over the central 64 bins (+/- 1 kb), averaged over 50 dinucleotide-shuffled backgrounds. The interaction is the pair minus both single insertions(Avsec et al., 2021). Where the insertions overlap, the second destroys the first, so those offsets are masked in plots. Partners were ranked at the offset of greatest change from FOS alone.

To compute interaction significance, each pair was scored by the sum of its most synergistic and most antagonistic mean interaction over non-overlapping offsets. The consensus sequence of 150 partner motifs was permuted and scored, and each pair was z-scored using the mean and standard deviation across permutations. The p-value was computed using a two-sided normal tail and Benjamini-Hochberg corrected using the number of unique consensus sequences.

### Real versus synthetic motif spacing

We asked whether motif spacing patterns in real peaks correlate with spacing preferences from the cooperativity analysis. In conserved-active peaks we paired every FOS instance with every partner instance in the same peak and recorded the offset between them. We also built a 200-replicate null, moving every instance of both motifs to a random position inside its own peak. At each offset this gives the fraction of pairs observed there minus the fraction expected. Of the 334 partners with the largest predicted effects, we tested the 300 called in this peak set. Each partner then has two curves: this difference from real spacings, and the predicted effect of adding the partner at those offsets. We measured their Spearman correlation over offsets within 200 bp.

### Predicted divergence and embedding

Each peak with a macaque ortholog (n = 314,544) was replaced by its rheMac10 sequence in the otherwise human window, including unequal-length orthologs; predicted divergence is the human-minus-macaque change in activity response, correlated with measured divergence by two-sided Spearman. For visualization, the model’s 1,920 channels feeding the output layer were averaged over the central 16 bins, subtracted (macaque minus human), standardized, reduced to 50 principal components and embedded with UMAP(McInnes et al., 2018) (30 neighbors, minimum distance 0.3). Peaks were then binned on a 70 x 70 grid, and each cell holding at least 20 peaks was colored by its median measured or predicted divergence. Where peak sets are shown instead (human-up, rhesus-up, conserved-active), one set is highlighted per panel against all other peaks. Set separation was measured in the 50-component space rather than in the map, with each peak carrying at most one set label: for every peak, the fraction of its 25 nearest neighbors sharing its label was divided by that label’s prevalence, against a null of 200 label shuffles (one-sided, P floor 1/201), uncorrected across sets. The same test on the human embedding before subtraction serves as the control.

### Motif contributions

Attributions of the predicted activity response were computed by integrated gradients(Sundararajan et al., 2017) with gradient correction(Majdandzic et al., 2023); motifs were discovered with TF-MoDISco(Shrikumar et al., 2018) as implemented in tfmodisco-lite (github.com/jmschrei/tfmodisco-lite), matched to JASPAR with TOMTOM, and called with Fi-NeMo (github.com/kundajelab/finemo_gpu). Discovery used 50,676 peaks induced in either species: 832 human-up and 1,265 rhesus-up divergent peaks (species contrast FDR < 0.1) and 48,579 non-divergent ones (FDR >= 0.5), so that neither direction of divergence determined the vocabulary. Instances were then called in 352,572 consensus peaks; the other 648 of 353,220 were too close to a contig edge to be attributed. Fi-NeMo was run twice: first using hg38 coordinates and sequence for attributions; then again using macaque chimeras (the rheMac10 ortholog in an otherwise human window, n = 333,521). This gave 1,714,916 hits in 341,965 human sequence peaks and 1,626,446 hits in 323,372 chimeric sequence peaks. A motif’s contribution in a peak is the summed Fi-NeMo weight of its hits there(B. B. Liu et al., 2026). For each motif we regressed contribution on baseline accessibility (access_silence_human), mean activity response (logFC_HumanK6 + logFC_RhesusK6) / 2), and divergence (logFC_SpeciesK6), testing coefficients by two-sided Wald tests with HC3 standard errors and BH correction across motifs; motifs with at least 9,000 hits and divergence adj. p < 0.05 are shown. Divergence deciles carry 95% bootstrap intervals (200 resamples of peaks); the change in presence between rhesus-up and human-up peaks carries a 95% Wald interval on a log2 ratio of proportions.

### Ortholog swap

Each motif instance in human-up, conserved-active, and rhesus-up peaks was replaced separately by its lifted macaque sequence. Swap effects were compared per PWM by one-sided Mann-Whitney U test (lower in human-up than conserved-active peaks; at least five instances in each), BH-corrected across PWMs, and combined within clusters by the Simes method; clusters with adj. p < 0.01 and a mean difference above 0.03 are shown. The same test in rhesus-up peaks controlled for substitution itself. A model-independent column accompanies the panel. A swap changes the PWM match as well as the prediction, so at each instance carrying a single substitution we also took the human minus ortholog log-odds score. Within each peak the two quantities were averaged separately over the same instances; their Spearman correlation is then measured across peaks. The two quantities have opposite sign conventions, so agreement appears as a negative correlation. The column is descriptive and carries no q value.

### Human lineage scoring and hDARE definitions

Accessibility was measured in human and rhesus only, so to ask about human specificity we predicted inducibility in six primate genomes and in the reconstructed human-chimpanzee ancestor, and treated it as a trait on the species tree. Cross-species prediction of a molecular trait follows Kaplow et al.(Kaplow et al., 2023); unlike their phenotype associations and the pairwise comparisons of Wang et al.(Wang et al., 2026), the score here is one lineage’s departure from a fitted expectation. Each genome’s inducibility is the KCl 6h minus silence response over the 512bp centered on its orthologous window. For each peak we hid human’s value and predicted it from the other genomes with Rphylopars(Goolsby et al., 2017). The score is human’s difference from that prediction in standard deviations, by the prediction-interval method of Garland and Ives(Garland & Ives, 2000). That standard deviation combines the prediction’s variance with the hidden genome’s noise, both fitted once on 10,000 random activity-matched peaks. Branch lengths are substitutions per site, so genomes closer to human in sequence carry more weight. Six assemblies share one noise level, since per-genome levels are confounded with branch length; the reconstructed ancestor is fitted separately. Borzoi needs 524kb of input sequence, so predictions used the T2T assemblies of the 12-way primate Cactus alignment(Hebbar et al., 2026) (human on T2T-CHM13) which have longer contigs. Windows that could not reach 524kb were padded, and the padded fraction regressed out. Every experimentally divergent peak present in both human and rhesus and that lifted over to at least two other species in the alignment (chimpanzee, HCA, gorilla, orangutan, rhesus, marmoset) carries a lineage score q-value. Since peaks were already required to have significant measured activity responses in the experiment (fdr < 0.05 and logFC > 1 for activity response in human or rhesus to enter the set, see Peak sets) and the purpose of this analysis was to identify candidate peaks with evidence of human lineage divergence, including peaks that show graded changes along the lineage, we defined a lenient threshold for hDAREs (q < 0.3). The q value was set to 1 if the sign of the human lineage z-score did not match the sign of logFC_SpeciesK6. For human peaks without Crosspeak rhesus orthologs we used the same threshold and required the sign of the human lineage z-score to match logFC_HumanK6. We also allowed for the possibility of human-specific insertions creating new activity-dependent elements not present in the other species but did not detect any. For rhesus peaks without Crosspeak human orthologs, we required the sign of rhesus inducibility predicted by the model to match the sign of logFC_RhesusK6, the model-predicted HCA inducibility to be consistent in sign and greater in magnitude than the 10th percentile of predicted rhesus inducibility among experimentally divergent consensus peaks with a significant rhesus response in the same direction whose sign matched the model, and the summit of the peak after liftover to panTro6 to lie in a non-polymorphic human-specific deletion(Kronenberg et al., 2018; Mclean et al., 2011). hDARE categories. We divided consensus hDAREs by the direction of their measured activity responses. Human-gained (activity-up) hDAREs were induced in human and had a larger response in human than in rhesus: fdr_HumanK6 < 0.05 AND logFC_HumanK6 > 1 AND logFC_SpeciesK6 > 0. Human-lost (activity-up) hDAREs were induced in rhesus and had a larger response in rhesus than in human: fdr_RhesusK6 < 0.05 AND logFC_RhesusK6 > 1 AND logFC_SpeciesK6 < 0. The remaining consensus hDAREs were less accessible at K6 than at S0 in at least one species. Human-gained (activity-down) hDAREs had fdr_HumanK6 < 0.05 AND logFC_HumanK6 < −1 AND logFC_SpeciesK6 < 0, and human-lost (activity-down) hDAREs had fdr_RhesusK6 < 0.05 AND logFC_RhesusK6 < −1 AND logFC_SpeciesK6 > 0. Peaks that met either activity-down definition were instead classified as opposite if accessibility increased in the other species and that increase was significant (FDR < 0.05) or larger in magnitude than the decrease. hDAREs without an ortholog in one species were classified as rhesus-absent (human peaks with no rhesus ortholog) or hDel (rhesus peaks located in human-specific deletions). Unless otherwise stated, "human-gained hDAREs" and "human-lost hDAREs" refer to the activity-up consensus sets.

hDARE numbering. We numbered all 890 hDAREs across categories by decreasing absolute human lineage z-score, so that hDARE_1 has the strongest predicted divergence on the human lineage. Ties were ordered by decreasing |logFC_SpeciesK6|. The 15 hDel hDAREs have no human lineage z-score because the element is deleted in human, and were numbered last (hDARE_876 to hDARE_890) by decreasing |logFC_RhesusK6|.

### Overlap with genomic annotations and previously defined regions of interest

We intersected hDAREs with human accelerated regions merged across several studies (HARs)(Capra et al., 2013; Pollard et al., 2006), Zoonomia-defined human accelerated regions (zooHARs)(Keough et al., 2023), human ancestor quickly evolved regions (HAQERs)(Mangan et al., 2022), unannotated intergenic constrained regions (UNICORNs)(Christmas et al., 2023), human-gained enhancers and promoters (HGE/Ps)(Reilly et al., 2015), indel-sized human-specific deletions in conserved regions (hCONDELs)(Xue et al., 2023), human-specific insertions (hIns)(Kronenberg et al., 2018), and archaic hominin ancestry (admixture and incomplete lineage sorting) deserts (AADs)(N. K. Schaefer et al., 2021). We obtained hg38 coordinates for UNICORNs and HGE/Ps from https://github.com/rimangan/evolutionDeepLearning. For phyloP scores, we used human-masked phyloP scores from ref. (Starr et al., 2025), computed on the 447-way placental mammal alignment(Kuderna et al., 2024; Sullivan et al., 2023). For gnomAD mutational constraint scores, we used gnomAD version 3.1.2(Koenig et al., 2024), and we only included peaks having scores covering at least half of the peak. We used ENCODE cCREs v4(Moore et al., 2026) and recorded overlaps with the peak summit. For panels with the ENCODE registry, the cCRE regulatory class was assigned by ENCODE across all biosamples and for ENCODE brain, it was plotted as the highest-ranked class assigned to the cCRE in any of 258 brain biosamples (PLS > pELS > dELS > CA-TF > CA-H3K4me3 > CA-CTCF > CA only > histone/CTCF only).

Transposable elements. We obtained transposable element (TE) annotations for hg38 from the UCSC RepeatMasker track (rmsk) and recorded whether each 501-bp peak overlapped at least one element of each category by ≥ 1 bp. Categories were based on the RepeatMasker class, family, and name, excluding elements with uncertain classification (marked "?" in RepeatMasker).

Distance to the nearest TSS. We obtained TSSs from the UCSC hg38 knownGene annotation (GENCODE v46; TxDb.Hsapiens.UCSC.hg38.knownGene v3.20.0), using the 5′ end of every annotated transcript. We retained transcripts on standard chromosomes that were assigned to a gene with a symbol (org.Hs.eg.db v3.20.0) and excluded uncharacterized genes with "LOC" symbols, leaving 205,322 transcripts from 28,199 genes. For each peak, we calculated the distance in hg38 from the nearest edge of the 501-bp peak to the closest TSS on either strand, with a distance of 0 for peaks that overlapped a TSS.

### scE2G

We applied the scE2G multiome model (https://github.com/EngreitzLab/scE2G) (Sheth et al., 2026) (multiome_powerlaw_v3, v1.3) with minor modifications. We pooled individuals, batches, and maturation timepoints to create EN pseudobulk samples for S0, K1, K6 from our dataset. Candidate elements were defined by scE2G from the pseudobulk ATAC data with default settings: MACS2 peaks called on the cluster’s fragments, of which the 150,000 strongest were retained, extended to summit ± 250 bp, filtered against the ENCODE blocklist, and merged with 500 bp windows centered on each gene’s TSS. Links were thresholded with scE2G’s defaults (E2G.Score.qnorm ≥ 0.177; target gene ≥ 1 TPM). To account for alternative promoters, we ran scE2G three times for each pseudobulk. Pass 1 used scE2G’s reference TSS. Passes 2 and 3 used each gene’s first and second most accessible alternative TSS cluster. We built TSS clusters by grouping GENCODE v43 basic-transcript TSSs that were at least 500 bp apart. We ranked clusters by fragment counts pooled across conditions within each cell type and required at least 10 fragments. For each element–gene pair, we kept the maximum score across passes. We called a peak linked if it overlapped an element with a thresholded distal link (scE2G element class genic or intergenic) to at least one gene in any TSS pass. A thresholded link from a promoter element can only link to that element’s own gene, so we classified peaks with only such a link and no distal link as promoter-linked. To test concordance with gene expression, we compared EN genes linked at K6 to at least one human-gained hDARE with genes linked to conserved activity-up peaks and to no divergent peak, including both distal and promoter links. At minimum scE2G scores of 1, 1.5, 2 and 2.5 times the default threshold (0.177), we calculated the fraction of genes with a larger K6 response in human than in rhesus (species difference in K6 logFC > 0), for all genes and for genes with a species difference at FDR < 0.2, 0.1 or 0.05. We compared the two groups with two-sided Fisher’s exact tests. Because the 16 comparisons are nested, we adjusted p values by permutation. We shuffled group labels 10,000 times among genes that were compared at the same set of score thresholds, keeping each gene’s labels across thresholds together, and calculated each adjusted p value as the proportion of permutations in which the smallest of the p values was at or below the observed value. The overall p value applies the same procedure to the smallest observed p value. This test treats genes as independent.

### Variant sets

We called variants from the primate alignment built from data in refs (Kronenberg et al., 2018; Mao et al., 2021). We exported the alignment columns covering all peaks with hal2maf (Cactus v2.9.3), with hg38 as the reference, and called single nucleotide variants and indels where alignment columns differed. For human versus rhesus, we used hg38 and rheMac10, filtered for single nucleotide changes, and did not polarize the single nucleotide differences (Extended Data Fig. 11f). We called human–chimpanzee variants from the inferred ancestral genome of the Homo/Pan most recent common ancestor (human–chimpanzee ancestor, HCA) which is publicly available (N. Schaefer, 2025) and included in the alignment mentioned above. We classified these variants and defined common human polymorphisms with PASS sites from gnomAD v4.1 genomes(S. Chen et al., 2024; Keough et al., 2023), following ref. (Starr et al. 2025). Both classifications used the allele frequencies reported for the same eight genetic ancestry groups (African/African American, Admixed American, Ashkenazi Jewish, East Asian, Finnish, non-Finnish European, South Asian and remaining). We used only positions genotyped in at least 15,243 alleles (one tenth of the maximum allele number), at which an allele with a frequency of 0.001 is observed on more than five chromosomes with probability 0.997, and only alleles observed on more than five chromosomes. An allele was taken to segregate in humans if its frequency exceeded 0.001 in at least one group. A human–hca variant was fixed if no allele (HCA or other allele) segregated at its position. Where an allele did segregate but the derived hg38 allele still had a frequency of at least 0.99 in every group, we classified the variant as nearly fixed. The remaining variants were considered polymorphic. Fixed and nearly fixed variants together formed the human-derived variants (Fig. 6). For the set of common human polymorphisms, we included PASS single nucleotide variants in the peaks, at positions meeting the same genotyping and allele-count criteria; we computed the minor allele frequency within each group, so that the threshold does not depend on which allele is the hg38 reference.

### Variant scoring metrics

We scored a sequence change as the log2 fold change between alternate and reference predictions, with a pseudocount of 1, following Borzoi(Linder et al., 2023). Proximal effects on accessibility were taken over the 512 bp (16 bins) centered on the site. Distal effects on expression were taken over the exons of the target gene (Borzoi’s logSED with GENCODE v49 annotations). Unless stated otherwise, a change was scored proximally on the excitatory-neuron ATAC track of the later pseudotime bin. The effect on the activity response (inducibility score) is the KCl 6h effect minus the silence effect.

### Comparison of fixed variants and SM mutations in hDAREs

#### Variant motif scoring

We analyzed hDAREs whose whole-peak predicted human versus HCA inducibility difference (on the hg38-based Cactus alignment(N. Schaefer, 2025)) was positive in the direction of the set. Ten hDAREs (1 human-gained and 9 human-lost) whose HCA sequence could not be scored were excluded from every analysis of Figure 6 and Extended Data Figs. 10 and 11. Hg38 coordinates for hDAREs were lifted to the HCA genome, and the HCA peak sequence replaced the hg38 sequence within the remaining human context window. All single nucleotide variants were scored with the model in both the HCA sequence and hg38 sequence (only shown in Extended Data Fig. 10a) in the pseudotime bin2 tracks for K6 - S0 in alt minus ref sequence, so that variants with a positive inducibility score increase activity inducibility in human and variants with a negative score decrease it. We paired HCA bases with human bases through the Cactus HAL alignment. We excluded positions with no aligned base in the other species (insertions and deletions), and HCA positions that the HAL alignment paired with different human bases. We also scored the effect of each possible variant on the EN expression-filtered set of JASPAR motifs in the sequence using motifbreakR-style relative PWM scores defined as (score − minimum possible score)/(maximum − minimum)(Coetzee et al., 2015), using a PWM pseudocount of 0.05. For each allele, the score was taken at the highest-scoring placement of each motif that overlapped the mutated base, separately for each allele. The motif change was the difference in relative score between alleles, oriented human (or derived) allele minus HCA (or ancestral) allele. Motif results for all variants with a relative match greater than or equal to 0.85 in either the ref or alt sequences were retained.

#### Motif families and activity classes

Motif families. We further filtered the JASPAR set of clustered motifs for this analysis to remove low-information-content motifs (motifs with < 8 bits of total information content, calculated by universalmotif v1.24.2(Tremblay, 2024) that create many false-positive matches. This removed 38 of 1,019 motifs and eliminated 6 of 515 motif clusters. To group motif clusters into broader motif families, we used the TFClass family(Wingender et al., 2018) from JASPAR for each motif cluster with some modifications. JASPAR families do not separate the binding sites of bZIP TFs, because the same factor has matrices of several site types. We therefore grouped bZIP clusters by their PWMs (Rodríguez-Martínez et al., 2017): AP-1 (TRE): TGASTCA; MARE: TGCTGASTCAGCA and half-sites, including the NFE2L2/BACH1–small Maf ARE; CRE: TGACGTCA and TGACG half-sites; CREB/CREM/ATF1, plus the CRE-binding matrices of ATF2/ATF7/ATF3/JUN/FOS; CRE-L: ACGT box, e.g. TGACGTGG; ATF6, XBP1 and the CREB3 family, C/EBP–PAR–ATF4. Two non-bZIP motifs that resemble bZIP sites were assigned by their matrix: BNC2 to AP-1 (TRE), and MAFG::NRF1 to MARE. Outside of bZIP, we combined or separated families that contained known activity-responsive TFs and named them as follows: MADS box: MEF2 and SRF formed one motif family; SAND domain: the two SAND-domain families each formed their own family, SAND (SP140L) and SAND (GMEB2); Nuclear receptors: NR4 (NR4A1–3) formed one family, and all other nuclear receptor families (NR1, NR2, NR3, NR5, NR6) formed a second, Nuclear receptors (non-NR4); bHLH: three families: the Tal-related family, NPAS4, and all other bHLH families (E2A, bHLH-ZIP, PAS domain, Hairy-related, MyoD/ASC-related); Named C2H2 zinc fingers: EGR3, the KLF/SP factors (the remaining members of the Kruppel-related family) and CTCF/CTCFL each formed their own family; Other C2H2 zinc fingers: their TFClass families describe zinc-finger architecture rather than the site bound, so we grouped these clusters by their effect in the motif regression described below, fit with one predictor per motif cluster. The groups were C2H2 ZF, facilitating (4 clusters with a supported positive effect), C2H2 ZF, blocking (21 clusters with a supported negative effect) and C2H2 ZF, other (the remaining 131 clusters). Clusters without a usable JASPAR family took the DNA binding domain (DBD) of their representative TF(Lambert et al., 2018). Activity classes. We assigned each motif family to an activity class: AP-1: AP-1 (TRE) and MARE; CRE: CRE; Other activity: motif families containing MEF2, NPAS4, EGR, NR4A or SRF motifs of expressed TFs; Facilitator and Blocker: remaining families with a supported positive or negative coefficient in the motif family regression (see below); Mixed: families with a supported coefficient whose necessity had the opposite sign and a magnitude of at least 0.01; Other: all remaining families. Necessity per family was the necessity of each motif (above), averaged over the motifs of each cluster, centred on the median over all 476 scored motifs and averaged over the clusters of the family with equal weight per cluster. Motif cluster, family, and activity class assignments for all motifs analyzed are in Supplementary Table 4.

#### Motif family regression

We estimated the effect of single nucleotide variants in each motif family on inducibility scores using the SM mutations of the human-gained and human-lost hDAREs on the HCA and human backgrounds separately (all analyses used the HCA version and the human background was checked for consistency only to define activity classes). Each mutation’s scores and motif changes were expressed as the mutant allele relative to the HCA allele (or the human allele relative to the mutant allele for the human background). For each mutation, each motif family was represented by its largest signed motif delta among that family’s motifs, or 0 if the mutation changed none. We fitted an ordinary least squares regression of each mutation’s predicted inducibility score on the motif changes in all families (the mutation’s largest motif gain and its largest motif loss in each family, 0 if absent) with separate slopes for motif gain and loss. Because all families enter one model, each slope is the change in inducibility score per unit change in that family’s motif match, adjusted for co-occurring changes in other families. Families with fewer than 20 mutations in one direction were fit with a single slope. We used sandwich estimator standard errors with peaks as clusters, because mutations in the same peak share sequence context. We tested coefficients with two-sided Wald z-tests and BH-adjusted the p values across families. Motif families were assigned to activity classes based on a supported effect defined if the family coefficient met all three criteria: adj. p < 0.05 on the HCA background and nominal p < 0.05 on the human background, the same sign on both backgrounds, and |coefficient| ≥ 0.03 on the HCA background.

#### Variant motif analysis

Strong-effect barplot. For the strong effect barplot, a variant was assigned to a motif family (Extended Data Fig. 10) or activity class (Fig. 6) when it changed at least one of that family’s/class’ motifs by |motif change| ≥ 0.1; a variant changing motifs of several families/classes was counted in each. A variant that creates one site of a family/class and destroys a separate site of the same family/class is counted only by the larger change. We defined a strong effect as |inducibility score| above the 90th percentile of |inducibility score| over all SM mutations of human-gained and human-lost hDAREs sets. For each motif family/class and variant set (fixed variants in human-gained hDAREs, fixed variants in human-lost hDAREs, SM mutations), we calculated the fraction of the group’s variants with a strong effect, with exact binomial 95% confidence intervals. Motif changes were counted as stronger when the motif PWM match was higher in human in human-gained hDAREs or in HCA in human-lost hDAREs.

Motif share. For this analysis, we included only hDAREs whose summed variant |inducibility score| exceeded the strong-effect cutoff. To estimate how much of each hDARE’s predicted divergence each motif group accounts for, we treated each peak’s effect as the sum of its fixed-variant inducibility scores. To partition the effects of fixed variants on human-specific divergence while accounting for the fact that variants can affect multiple overlapping motifs, we assigned each variant to the motif family with the largest predicted effect at the site, which was the absolute value of the slope from the motif family regression multiplied by the motif change for that variant. Ties were broken by the larger motif change. Variants with inducibility scores in the direction of the whole peak score were counted as toward divergence and variants with inducibility scores with the opposite sign were kept separate. Within each peak, each motif group’s positive and negative contributions were divided by the peak’s summed |inducibility score|. We reported the mean share for each motif group across peaks with 95% t-based confidence intervals. For each motif activity class, we compared human-gained and human-lost hDAREs by a peak bootstrap, since variants within the same peak share sequence context and are not independent. Peaks were resampled with replacement within each set with 10,000 replicates. For the strong effect barplot, the statistic was the fraction of strong variants among variants changing the group, pooled over each set’s peaks. For the motif share barplot, the statistics were the mean per-peak positive and negative shares.

Top-variant and opposing shares. For each hDARE with at least one scored fixed variant we divided the largest |inducibility score| among its variants by the summed |inducibility score| of all of them (top-variant share), and divided the summed |inducibility score| of the variants whose sign was opposite to that of the largest variant by the same total (opposing share, undefined for peaks with one variant). Peaks were binned by their number of fixed variants (1, 2, 3, 4–5, 6 or more). Because both shares depend on the number of variants, we compared each bin’s median with a null in which the set’s signed scores were shuffled across all its variants 1,000 times, keeping each peak’s number of variants. Two-sided empirical p values were taken as twice the smaller tail, with Benjamini–Hochberg correction across bins, sets and both measures; the single-variant bin was not tested.

Matched control comparison with peak-level bootstrap. To test whether fixed variants (cases) changed particular motifs more often than expected, we compared them with all possible SM mutations in the same hDARE set (controls) without matching or with matching on different features. For each case, all SM mutations at its own position were also removed from the controls. We assigned each variant to one motif group as in the motif share analysis above with the only difference being that changes were required to have an absolute predicted effect above 0.01 to prevent motifs with negligible effects from dominating the “other” category. We used three motif groups: AP-1 and CRE defined as above, and Other for all other motifs. A variant’s route was its dominant change’s class if that change moved predicted inducibility toward the set’s divergence (raised it in human-gained hDAREs, lowered it in human-lost hDAREs). Routes are mutually exclusive, so a substitution that changes overlapping motifs of several groups, such as a CRE overlapping an AP-1 half site, counts once, under the group of its largest predicted effect. The continuous CRE measures below are not exclusive and use no effect threshold. We compared cases with controls at four levels of matching: 1) No matching 2) Exact matching on mutation type. Each variant was assigned a mutation type from the HCA and human alleles, folded onto the pyrimidine strand so that complementary substitutions share one type, giving six substitution classes (C>A, C>G, C>T, T>A, T>C, T>G). C substitutions were further split by whether the C lies in a CpG dinucleotide on the ancestral sequence, giving nine types. This accounts for the mutation spectrum: transitions occur more often than transversions, and CpG transitions roughly an order of magnitude more often. C substitutions at a peak boundary, whose CpG status is unknown, were excluded. 3) To additionally match on predicted effects, within the case’s mutation type, the k = 5 SM mutations with inducibility scores (K6-S0) nearest to the case were selected as its controls. Euclidean distance was used, with each score scaled by its standard deviation across SM mutations. At all levels, each control was weighted by its peak’s share of the cases divided by that peak’s share of the SM mutations, so that the controls had the same peak composition as the cases. Enrichment was expressed as a risk ratio: the proportion of cases changing the group divided by the expected proportion among matched controls. Variants in the same peak share sequence and motif content, so confidence intervals were estimated with a bootstrap that resampled peaks with replacement (10,000 replicates), each resampled peak bringing its cases and their matched controls. Two-sided empirical p values were taken from this bootstrap distribution as twice the smaller proportion of replicates in which the case minus control difference fell on either side of zero, with a floor of 1/10,000. p-values were BH-corrected across the three motif groups within each hDARE set and matching step. We also compared case and matched-control means of each variant’s largest CRE strengthening (largest positive CRE motif delta, 0 if none) and largest CRE weakening, using the same bootstrap.

Mechanism classes. To group hDAREs by evolutionary mechanisms, we classified human-gained and human-lost hDAREs using the inducibility scores of their fixed variants on the HCA background and the motifs those variants change. We defined a variant as having no effect if it fell below 0.5x the strong-effect cutoff. hDAREs with no fixed variants or indels were assigned to Unexplained (no sequence difference). hDAREs with a whole-peak score at or below the no-effect cutoff were considered unresolved. For each remaining hDARE, we compared the sum of its fixed variant inducibility scores with the whole-peak score. Fixed variants were considered to explain the peak when the sum was at least 0.25X the whole-peak score, or fell short of it by no more than the no effect cutoff. hDAREs that did not meet this criterion were assigned, in order, to the categories: “Interacting variants” if they contained two or more fixed variants with |inducibility score| above the no-effect cutoff, “Unresolved(with indels)” if they contained an indel, and otherwise to Unresolved (other). Fixed variants whose inducibility score was above the no-effect cutoff were considered contributing variants. Each contributing variant was assigned a mode from its S0 and K6 scores. Induction gain variants had S0 score ≥ −no-effect cutoff, or K6 score > no-effect cutoff. Baseline loss variants had S0 score < −no-effect cutoff and K6 ≤ no-effect cutoff, so that the increase in inducibility comes from lower accessibility in silence rather than higher accessibility after KCl. We also assigned each variant to the motif it was most likely to affect with the same method as for the motif share analysis. The main variant was labeled by the activity class of that motif family and its direction (gain or loss). hDAREs that passed the variant sum and peak agreement criterion were assigned an architecture from their contributing variants. Main driver hDAREs were those in which the largest contributing variant carried ≥ 75% of the summed inducibility score of all contributing variants. Diffuse hDAREs had no contributing variant. hDAREs with multiple contributing variants included the remaining hDAREs. hDAREs with main driver variants were assigned to a category first by the mode of their main variant and then by its main motif effect. Baseline change, main driver hDAREs were those in which the main variant had baseline loss mode, whatever its motif effect. Main driver, AP-1/CRE hDAREs were those in which there was an induction gain main variant whose main event was a gain or loss of an AP-1 or CRE motif. Main driver, blocker hDAREs were those in which there was an induction gain main variant whose main event was a gain or loss of a blocker motif. Main driver, other activity factor/facilitator hDAREs were all other hDAREs with an induction gain main variant, which affected motifs in the Other (activity), Other (facilitator), Mixed and Other motif activity classes, and main variants that changed no motif.

AP-1 site context. We called AP-1 sites in the HCA sequence of each hDARE as placements of the expressed AP-1 activity class matrices at a relative score of at least 0.85, merging overlapping placements on either strand into one site. For each variant we measured the distance in bp to the nearest base of the nearest site not containing it. To account for how much of each peak is near a site, we expressed this distance as its percentile among all scored positions of the same peak, each likewise excluding its own site, with ties counted half; this percentile is uniform if the variant’s position is random within its peak. We tested each group of variants against 0.5 with a two-sided Wilcoxon signed-rank test and adjusted p values across the groups of each set. Variants in the same peak were treated as independent. In the same peaks we also compared the number of AP-1 sites and their mean relative score between mechanism categories.

### Activity response timing analysis

We asked whether hDAREs reach a larger share of their K6 accessibility response by 1 hour than conserved activity-up peaks with the same 6-hour response. Each hDARE set was analyzed in the species in which it was selected for a K6 response: human-gained hDAREs in human and human-lost hDAREs in rhesus, each compared to conserved activity-up peaks in that species.

Share of the 6-hour response at 1 hour. As a descriptive measure, we divided each peak’s K1 logFC by its K6 logFC to get the share of the 6-hour response reached by 1 hour. We matched each hDARE to the 10 conserved activity-up peaks in the same species with the closest K6 logFC, allowing a conserved peak to be matched to more than one hDARE. We compared the median share of each hDARE set with that of its matched conserved peaks. We estimated 95% confidence intervals from 2,000 bootstrap resamples of hDAREs, each drawn together with its matched peaks.

K1 residuals. To test for differences in timing across the full range of K6 responses, we modeled the expected K1 response in each species with a generalized additive model (GAM; a regression that fits a smooth, nonlinear curve). We fit K1 logFC as a smooth function of K6 logFC on the conserved activity-up peaks only (cubic regression spline, k = 20, restricted maximum likelihood). We then used this curve to predict an expected K1 logFC for every peak from its observed K6 logFC. We defined the K1 residual as observed minus expected K1 logFC, and compared the median residual of each hDARE set with that of conserved activity-up peaks in the same species. We estimated a 95% confidence interval for the difference from 2,000 bootstrap resamples, drawing peaks with replacement independently from each group. We tested the difference with a two-sided Wilcoxon rank-sum test and applied the Benjamini–Hochberg correction across the two comparisons.

### Species comparison of CRE motif effects at conserved sites

We asked whether CRE motif sites shape the early activity response in the same way in human and rhesus EN when the motif site sequence is identical in both species (Extended Data Fig. 11d-e). We started from EN consensus peaks (CrossPeak peaks with orthologs in both species) that met two criteria: accessible (pseudobulk log2CPM > 0.9 in S0 or K6 in either species), and induced at K6 in either species (FDR < 0.05 and logFC > 0 in human or rhesus). We scanned each peak’s human (hg38) and rhesus (rheMac10) sequence on both strands with universalmotif v1.24.2(Tremblay, 2024) scan_sequences() (uniform background, pseudocount = 0.8) with the EN-expressed AP-1 (TRE) and CRE motif classes. We called a site at each match with p < 1e-4. We called a site conserved when every base aligned 1:1 to the same base in the other species, at consecutive positions within that species’ matched peak, in the same alignment used for variant calling. We retained only peaks whose AP-1 and CRE sites were all conserved in both species (13,108 of 51,082 peaks). We classified them as AP-1 only (n = 7,654), CRE only (n = 797), AP-1 + CRE (n = 2,663) or Neither (n = 1,994). We computed K1 residuals as described above, except that the GAM for each species was fit on all 51,082 peaks of this set. In each species, we defined the CRE effect as the median K1 residual of peaks with a conserved CRE site minus the median of peaks without one. We tested two contrasts: AP-1 + CRE vs AP-1 only, and any CRE (CRE only, AP-1 + CRE) vs no CRE (AP-1 only, Neither). Both species’ effects were computed on the same peaks. We defined the species difference in the CRE effect as the human CRE effect minus the rhesus CRE effect. We estimated 95% confidence intervals and two-sided p values from 2,000 paired peak bootstrap resamples. In each resample, we drew peaks with replacement within each group and used the same draws for both species. The within-species CRE effects were tested with two-sided Wilcoxon rank-sum tests, and we applied the Benjamini–Hochberg correction to the species-difference p values for the K1 residual across the two contrasts.

### Luciferase reporter assay

#### Enhancer sequences

For the tested hDAREs, we used 501-bp CrossPeak peak sequences for human and rhesus. For the corresponding HCA sequences, we lifted the summit to the HCA genome and extended symmetrically to obtain a 501-bp window. For the OSTN positive control enhancer sequence, we used the coordinates of the 501-bp peak in our data that overlapped the previously defined 85-bp core region of the enhancer(Ataman et al., 2016). Gibson overhangs were added to all sequences, and fragments were synthesized by Genscript.

#### Cloning

Previously described lentiviral luciferase plasmids(Deng et al., 2024) pLS-mP-Luc (Addgene plasmid #106253; http://n2t.net/addgene:106253; RRID:Addgene_106253) and pLS-CMV-mP-Rluc were gifts from Nadav Ahituv (Addgene plasmid #213507; http://n2t.net/addgene:213507; RRID:Addgene_213507). We modified pLS-mP-Luc to create pLS-mP-Luc2p by using PCR to substitute the destabilized version of firefly luciferase (Luc2p) from pGL4.11 (Promega), which was reported to respond more quickly than standard luciferase for stimulus-dependent reporter assays(Malik et al., 2014). We modified pLS-CMV-mP-Rluc to create pLS-TK-mP-Rluc by substituting the TK promoter from pGL4.74 (Promega), ordered as a subcloned vector from Genscript. The resulting pLS-mP-Luc2p and pLS-TK-mP-Rluc backbone vectors containing the beta lactamase gene were digested with Xba1 according to NEB Restriction Digest Protocol. Reactions were stopped with 10uL 6x Purple Loading dye (NEB B7024S) and run in a 1% agarose gel with 0.5 µg/mL Ethidium Bromide (BioRad #1610433) at 130V for 40 minutes. Digested DNA fragments were extracted using the ZymoClean Gel DNA Recovery kit (Zymo D4001). We cloned the putative enhancers into digested backbones by Gibson Assembly according to the NEBuilder® HiFi DNA Assembly Reaction Protocol (NEB #E2621). The resulting plasmids were transfected into NEB stable competent cells using the 5 Minute Transformation Protocol for NEB® Stable Competent E. coli (NEB C3040H) and cultured overnight on LB agar plates with carbenicillin (Teknova L1010). Single colonies were inoculated in LB Broth with 100 µg/mL Carbenicillin (Teknova C2130) and midiprepped using ZymoPURE™ II Plasmid Midiprep Kit (Zymo D4201). All product sequences were confirmed via ElimBio whole plasmid sequencing.

#### Lentivirus Production

Lentivirus was produced using Lenti-X 293T cells (Takara, 632180). Cells were thawed and plated in a 6cm culture dish in high-glucose DMEM (Thermo Fisher Scientific, 10569044) supplemented with 10% heat-inactivated fetal bovine serum (FBS; VWR, 97068-091) and 1% penicillin-streptomycin. At 70% confluence, cells were passaged into a 15cm dish to expand in maintenance media. Once returned to 70% confluence, cells were seeded into poly-D-lysine-coated 6-well plates and again expanded to 70% confluence. For lentiviral production, the medium was replaced with high-glucose DMEM supplemented with 2% heat-inactivated FBS and 1% penicillin-streptomycin. Transfection complexes with a 10:1 ratio of the firefly luciferase plasmid (containing the insert of interest) to the renilla luciferase internal control plasmid were prepared using EndoFectin and Opti-MEM (Gibco, 31985062) and added dropwise to each well according to the manufacturer’s protocol. Following 8–14 hours of incubation, the medium was replaced with fresh lentiviral production medium supplemented with TiterBoost reagent (1:500 dilution; 4 µL per 2 mL of medium). Viral supernatants were harvested 48 hours after transfection and clarified by centrifugation at 300g for 10 minutes at 4°C. The supernatants were passed through a 0.45 µm PES sterile filter to remove cellular debris. Filtered lentiviral supernatants were aliquoted and stored at −80°C. Lentivirus was produced in two batches. Batch 1 comprised the human, HCA and rhesus sequences of hDARE_77 and the OSTN enhancer; batch 2 comprised the human and single-variant sequences of hDARE_77, the human, HCA, and rhesus and single-variant sequences of hDARE_39. The backbone without an insert was produced in both batches, and each construct was normalized to the backbone from the same batch. Batch 1 was tested in cultures from all six litters and batch 2 in cultures from three of these litters.

#### Mouse primary culture

Procedures involving mice were approved by the Institutional Animal Care and Use Committee at the University of California, San Francisco. Dissected cortices from E16.5 mouse embryos (embryos were pooled within each litter, and litters from six different mothers were considered biological replicates) were transferred by wide tipped pipet into a 50mL centrifuge tube containing Hibernate-E media (Gibco A12476-01) on ice. Cortices were rinsed once with EBSS (Worthington Bio LK003188) by allowing them to settle to the bottom of the tube and pipetting off the liquid. Cortical hemispheres were dissociated with pre-warmed papain solution (Worthington Biochemical Corporation, LK003153) following the manufacturer protocol with the following modifications: tissue was incubated for 16-20 minutes with manual agitation every 4 minutes followed by sequential pipetting through serological, wide bore, and P1000 pipettes. Cells were centrifuged at 300g for 5 minutes. 50 ul PBS was added to the cell pellet, which was then resuspended in 1mL per cortical hemisphere of mouse primary media + CEPT. The cell suspension was filtered with 40 um cell strainer, counted, and plated on Celvis 96 well plates coated for one hour with 0.1% PEI, washed three times with sterile water, coated for one hour with 5 ug/ml mouse laminin (Sigma L2020), then washed with cold PBS immediately before plating. Dissociated mouse primary cells were plated at 150k cells/well in Neurobasal (Gibco 21103-049) media with 1x Glutamax (Thermo 35050061), 1x B27 with vitamin A (Thermo 17504044), and 100ug/mL Primocin (InvivoGen) and plated with CEPT. A 50% media change without CEPT was conducted the day after plating, DIV1. On DIV2, cells were transduced with 20uL of lentiviral supernatant per well, with 6 technical replicate wells per virus for each activity condition. On DIV3, we performed a 50% media change with media containing 5 μM FUDR to eliminate dividing cells. A 50% media change without FUDR was conducted on DIV6. On DIV8, a 50% media change was performed and cultures were silenced with APV (100μM, Tocris 0106), CNQX (10μM, MedChem Express HY-15066) and TTX (HelloBio, 1 μM). At 16-18 hours later, cultures were stimulated with a final concentration of 55 mM pre-warmed potassium chloride (KCl) using KCl depolarization solution (170mM KCl, 10mM HEPES, 1mM MgCl2, 2mM CaCl2 at pH 7.4 and 300 mOsm). After 6 hours of stimulation, plates were washed once with PBS before they were sealed and stored at -80 degrees.

#### Luciferase Assay

The luciferase Assay was performed according to the protocol provided in the Promega E1980 kit. Plates were thawed at room temperature for 5 minutes and rocked for 30 minutes in 22uL per well of the provided passive lysis buffer. Lysates were then transferred to Corning Costar 3912 plates and run in a Promega GloMax Explorer luminometer with the following protocol: Injector 1 (LAR II) 100 ul at 200 ul/sec, wait 2 sec, read for 10 sec, Interval: 0.3 s, Injector 2 (Stop&Glo) 100ul at 200ul/sec, wait 2 sec, read for 10 sec, Interval: 0.3 s.

#### Luciferase statistics

We calculated the log2 ratio of firefly to Renilla luminescence for each well. We fit one linear mixed model to all constructs with lme4 v1.1.37 and lmerTest v3.1.3: log2(firefly/Renilla) ∼ construct * condition + (1|litter:condition) + (1|litter:construct) + (1|litter:construct:condition), where condition is S0 or K6. The random effects account for technical replicate wells from the same litter not being independent. We defined log2 fold induction as the K6 – S0 difference for each construct, and normalized fold induction as the difference in log2 fold induction between a construct and its batch-matched backbone. Points in the figures show normalized fold induction for each litter, calculated from the mean log2 ratio across technical replicate wells. To compare sequences, we tested the difference in log2 fold induction between the human sequence and each other species or variant sequence of the same hDARE from the same batch (human_K6 – human_S0) – (other_K6 – other_S0), using t-tests with Kenward–Roger degrees of freedom. These tests were one-sided because we hypothesized, based on Borzoi-AR predictions, that the human sequence would have higher inducibility than the other sequences. The comparison with the OSTN positive control was two-sided because we had no hypothesis about its direction.

### Statistics

Unless otherwise stated, statistical tests were two-sided, p values are nominal, and multiple testing correction used the Benjamini-Hochberg method. We report corrected values as adjusted p values (adj. p) when correction was across a small set of tests (for figures, all comparisons shown in a panel) and false discovery rate (FDR) when the correction was across all genes, peaks, or gene sets tested within a comparison. Additional summary statistics and full results of statistical tests that are too extensive to be reported in the main text and figure legends can be found in Supplementary Table 7.

## AI Use Declaration

We used Claude Code and Claude Science (Anthropic; models Opus 5, 5.5 and 5.6, and Fable 5.2) to assist with writing code for data analysis; we reviewed, verified, and interpreted all results. We also used Claude (Anthropic) and ChatGPT (OpenAI; models GPT-5, GPT-6, and GPT-Rosalind) to help refine and edit drafts of the manuscript. The authors take full responsibility for the content of this publication.

## Data availability

Human single-nucleus multiome (paired snRNA-seq and snATAC-seq) data generated in this study have been deposited in the NIMH Data Archive (NDA; https://nda.nih.gov) under Collection #5076 (https://nda.nih.gov/edit_collection.html?id=5076). The data used in this paper are at https://10.15154/03gd-bg26. Access to individual-level human data is controlled to protect participant privacy, in accordance with NIH policy and the terms of informed consent. Qualified researchers can request access through the NDA.

